# EGFR-Ets21c signalling safeguards hematopoietic niche homeostasis under physiological and stress conditions

**DOI:** 10.64898/2026.12.23.776321

**Authors:** Mincy Kunjumon, Sharvari Chitale, Rohan Jayant Khadilkar

## Abstract

Stem cell niches sense physiological and environmental cues to govern progenitor maintenance and differentiation. While niche homeostasis is critical for balanced blood cell production, how a hematopoietic niche coordinates its own growth with changing local and systemic signals remains unclear. Here, we identify the stress-inducible ETS-family transcription factor Ets21c, *Drosophila* counterpart of mammalian ETS Related Gene (ERG) as a pivotal regulator coupling hematopoietic niche size with progenitor differentiation in the *Drosophila* hematopoietic organ, larval lymph gland (LG) during both physiological development and infection-induced stress. We demonstrate that the transcriptional repressor Capicua (Cic) constrains *Ets21c* expression in the niche, whereas EGFR signaling—activated by its ligand Spitz—relieves Cic-mediated repression to induce Ets21c in the niche. Ets21c subsequently relies on interconnected Insulin/IGF Signalling (IIS) and Target of Rapamycin (TOR) signaling pathways to drive niche expansion across developmental and infection - induced stress. Furthermore, niche specific Ets21c acts downstream of EGFR signaling and is dependent on TOR signaling to promote lamellocyte differentiation. Together, we define a novel EGFR–Cic–Ets21c– IIS/TOR signaling axis that integrates developmental and stress cues to scale the hematopoietic niche size and tailor the hematopoietic output in the LG.

## Introduction

Definitive hematopoiesis is an intricate and tightly regulated process in which multipotent hematopoietic stem cells (HSCs) residing in the bone marrow give rise to all cells of the hematopoietic lineage in healthy adults. Under physiological conditions, the hematopoietic system is capable of generating a stable output of blood cells. However, in response to external challenges it undergoes extensive remodelling to prioritize the production of certain blood cell types at the expense of others^1,2^. Hematopoietic homeostasis is maintained throughout life by ensuring that a balance is stricken between the self-renewal and differentiation processes; enhanced differentiation or defective self-renewal depletes the HSC pool whereas impaired differentiation and enhanced self-renewal could lead to myeloproliferative disorders or leukemia^3^. Hematopoietic homeostasis is not a static but a dynamic process, the function of the HSCs and their ability to maintain hematopoietic homeostasis is governed by the coordination of cell intrinsic and extrinsic factors^4^. The cell intrinsic factors include transcriptional and epigenetic regulators as well as metabolic pathways, cell-extrinsic cues on the other hand include long range humoral, neural signals, hormones^5^, cytokines^6^, nutrients^7^, or local cues from the bone marrow microenvironment termed as the stem cell niche^3^.The bone marrow niche primes the HSCs towards stressors^4^ and also governs hematopoietic homeostasis. The formulation of the concept of “Niche” first arose from the *Drosophila* testis and ovarian stem cells, giving rise to the possibility that niche could exist in other tissues^2,8^.

Several similarities exist between mammalian and *Drosophila* hematopoiesis. The *Drosophila* hematopoietic system consists of cells that perform diverse functions during innate immunity, tissue maintenance, wound healing and stress responses sharing functional similarities with mammalian myeloid cells^9^. Analogous to vertebrate hematopoiesis, *Drosophila* hematopoiesis occurs in two distinct waves, occurring at different developmental stages and anatomical locations^10^ : The primitive wave occurs in the pro-cephalic mesoderm and gives rise to the circulating hemocytes, the definitive wave on the other hand occurs in the hematopoietic organ derived from the cardiogenic mesoderm, termed as the Lymph Gland (LG)^11,12^. LG is a bilobed organ divided into multiple lobes of which the anterior most lobe is most extensively characterized and is termed as the primary lobe followed by secondary and tertiary lobes^9^. The primary lobe is the most active hematopoietic site and is compartmentalized into three distinct zones: Medullary Zone (MZ) comprising the hematopoietic progenitors, Cortical zone (CZ) comprising the differentiated cells and the Posterior Signalling Center (PSC) which acts as the stem cell niche^12^. Recent advances in single cell transcriptomics analyses have identified and classified the cells in the *Drosophila* LG into following clusters: Prohemocytes, plasmatocytes, Crystal cells, lamellocytes, PSC and newly identified clusters include GST-rich, phagocytic receptor positive (Crq, Eater), lipid metabolism related and starvation-induced gene (Sirup) rich clusters^13^. *Drosophila* LG hematopoiesis gives rise to three differentiated blood cell types, among these the most abundant hemocyte type, the plasmatocytes phagocytose the invading pathogens and apoptotic cells, the crystal cells contribute towards wound healing and activate the melanization response^14–16^. The third blood cell type, rarely found in the wild type larvae known as lamellocytes, are primarily produced in response to wasp infestation stress. All of these heterogeneous cell types along with the genetic and molecular toolkits available to score these cell types together make the *Drosophila* LG an ideal model to track and study the development and differentiation of these hemocytes and understand the interaction with their microenvironment, i.e. the PSC/ niche^14,17^.

The PSC/niche is specified by the homeotic gene *Antennapedia (Antp),* at developmental stages 11-12, the expression of Antp becomes restricted to the T3 segment, and the bunch of cells that simultaneously express Odd-skipped (Odd) and Antp gives rise to niche cells in the LG^15^. The niche expresses the signaling molecule Hedgehog; ablation of PSC or depletion of hedgehog results in the absence of the precursor population or premature progenitor differentiation^15,18^. During development, several signaling pathways regulate niche size and proliferation. Activation of Wingless (Wg)^19^, Interconnected Insulin /IGF Signalling and Target of Rapamycin (IIS/TOR) signaling^20^ positively govern niche size; on the other hand, BMP/Dpp signaling negatively governs niche size^18^. The PSC/ niche also acts as a stress-responsive unit; infection-induced stress triggers niche expansion^21^ and induces a cellular immune response, which in turn modulates the occluding junctions in the hematopoietic niche and hence affects non-cell autonomous progenitor differentiation^22^. The niche also responds to wasp infestation stress by triggering lamellocyte differentiation. This is caused by the increased ROS in the niche, which in turn activates the Toll/NF-**κ**B signaling in the niche^23^. Also, wasp infestation triggers the release of Spitz (EGFR ligand) from the niche, which is responsible for non-cell-autonomous lamellocyte differentiation^19^.

Several molecular regulators govern cell-autonomous niche size and, in turn, affect non-cell-autonomous progenitor differentiation. Depletion of Lar, a Receptor Tyrosine Phosphatase^24^, Bag of marbles, a cytoplasmic protein involved in post-transcriptional regulation of gene expression^25^; and Relish, a transcription factor acting downstream of NF-**κ**B pathway^21^ affects niche size. Modulation of Relish affects niche function and hematopoietic output during developmental and infection-induced stress^21^. These findings raise the question of how developmental and stress-associated signals are coordinated and translate to niche behavior and hematopoietic output. Since transcription factors are mediators that govern gene regulation and determine cell fate decisions, it is important to examine these mediators acting at the interface between developmental and stress signaling mechanisms. Ets21c, a member of the E-twenty-six family of transcription factors, governs processes such as intestinal stem cell proliferation, tumor progression, regeneration, as well as apical cell extrusion in imaginal discs and drives tumor malignancy in cooperation with other transcription factors^26–29^. Ets21c acts as a downstream effector of the c-Jun N-terminal Kinase (JNK) pathway and responds to oxidative stress and bacterial infection-induced stress^26,30^. Its mammalian counterpart, ETS-related gene (ERG) is a poor prognostic marker in Acute Myeloid Leukemia (AML), a hematological disorder, which makes it an interesting candidate to understand mechanisms governing this switch^31,32^. In the intestinal stem cells (ISCs), Ets21c was shown to be transcriptionally regulated by Capicua (Cic) an essential downstream effector of EGFR/Ras signaling^33^. Using the *Drosophila* LG, our study investigates the role of Ets21c in regulating the homeostatic function of the niche under physiological conditions and during emergency hematopoiesis. The involvement of Ets21c in developmental and stress-responsive signaling, together with the association of its mammalian counterpart, ERG, with hematological malignancies, makes it a compelling candidate for investigating how transcriptional regulation coordinates developmental and stress-induced hematopoiesis.

Here, using the *Drosophila* LG as our model, we probe the role of Ets21c specifically in the niche to understand how the niche coordinates its own growth and function with changing demands of blood cell production during development and under stress. We employ whole-animal mutants of Ets21c along with spatial perturbation analysis in the LG and genetic epistasis approaches to understand the role of Ets21c and the molecules that function upstream and downstream of Ets21c in niche maintenance and non-autonomous progenitor differentiation in the LG. In this study, we demonstrate that the transcriptional repressor Capicua (Cic) constrains Ets21c expression and function in the hematopoietic niche, whereas EGFR activation relieves this repression; once activated, Ets21c promotes niche expansion via IIS/TOR signaling pathways. We also show that EGFR acts upstream of Ets21c and governs its function in the niche in a ligand-dependent manner. Collectively, our study shows that Ets21c acts at the crossroads linking physiological and stress-induced hematopoiesis by regulating cellular signaling that governs niche size and, in turn, affects non-cell autonomous progenitor differentiation in the LG.

## Results

### Ets21c is expressed in the *Drosophila* larval lymph gland (LG) and governs blood cell homeostasis

The *Drosophila* hematopoietic organ, the larval Lymph Gland (LG) is formed as a result of the fusion of T1-T3 segments of the embryonic cardiogenic mesoderm and is composed of a heterogeneous group of cells consisting of hematopoietic progenitors coexisting with the stem cell niche cells (PSC) and differentiated blood cells^14,15^. The differentiation program of these cell types is governed by conserved Transcription Factors (TFs) during development^34–39^. Apart from regulating blood cell fate, TFs have also been reported to regulate the specification and functionality of the stem cell niche (PSC) during development^15,18,20,38,40,41^. However, the role of TFs in mediating intrinsic properties of the stem cell niche, such as niche cell proliferation, maintenance, and non-cell-autonomous mechanisms such as progenitor differentiation, is not well explored. Notably, the ways in which these regulatory mechanisms contribute to developmental and stress-induced hematopoiesis require further investigation.

Ets21c (Synonym Ets6), a member of the E-twenty-six family of TFs (Chen et al., 1992) has been implicated in governing intestinal stem cell proliferation^26^, driving tumor progression in cooperation with Activator Protein 1 (AP1)^27^ and sustaining a pro-regenerative program in the imaginal discs^28^. It is established to act as a downstream effector of the c-Jun N-terminal kinase (JNK) pathway in epithelial tumors^27,29^ and intestinal stem cells (ISCs), governing cell proliferation^26^. In addition, Ets21c acts downstream of the Epidermal Growth Factor Receptor (EGFR) signaling to regulate ISC proliferation^33^. Alongside this, apart from the developmental cues, Ets21c is also responsive to diverse stress signals^30,42,43^ and is classified as an oxidative stress-inducible transcription factor ^26^. Additionally, its expression is induced upon LPS treatment in the S2 cells cultured in vitro, indicating Ets21c to be an immune stress-responsive factor^30^. One of its human orthologs, Ets Related Gene (ERG)^44^, is associated with Acute Myeloid Leukemia (AML), and its overexpression results in poor survival outcomes^31,32^. Although the role of Ets21c is well established in maintaining tissue homeostasis, tumor progression, and stress responses, its functional role during physiological and stress-induced hematopoiesis remains unexplored. Together, these findings prompted us to investigate the role of Ets21c in the LG, particularly in the stem cell niche, and delineate its role in governing non-cell autonomous progenitor maintenance, differentiation and hence its overall effect on hematopoietic output during developmental and stress-induced hematopoiesis (Figure 1A).

**Figure 1:**
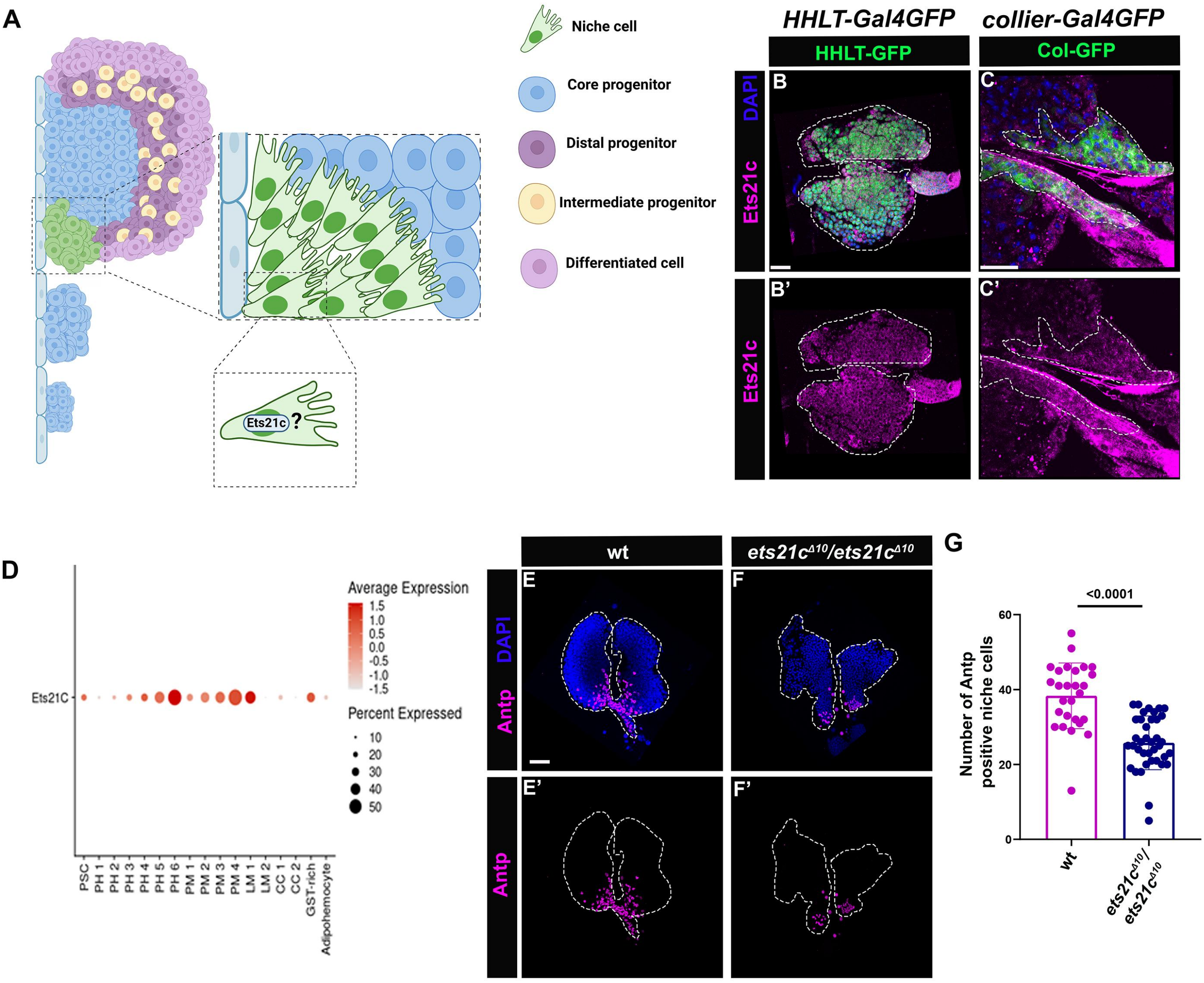
Ets21c is expressed in the *Drosophila* larval lymph gland (LG) and is essential for hematopoietic niche maintenance. Schematic illustration representing the structure of the *Drosophila* LG, where we are investigating the role of Ets21c in the PSC (A). Created in BioRender. Khadilkar, R. (2026) https://BioRender.com/m3y6y3x. Ets21c expression assessed using Ets21c antibody (magenta) in the entire LG, where UAS-GFP (Green) is expressed using *hhlt-Gal4* in the entire primary LG lobe (B-B’) and *collier-Gal4* (Green) in the PSC (C-C’). Plot from scRNA-seq data from the Fly Hemocyte atlas depicting Ets21c expression in various subsets of the LG (D). Niche cells marked with Antennapedia (Antp, Magenta) in the LGs from *ets21c^Δ10^/ets21c^Δ10^* mutant (F-F’) as compared to the wild type control (E-E’), with Antp-positive niche cells quantified (n=27 for wild type, n= 38 for *ets21c^Δ10^/ets21c^Δ10^* mutant) and represented graphically (G). Nuclei are marked with DAPI (Blue). White dotted lines represent the border around the primary LG lobe (B-B’, E-E’ and F-F’’) and the PSC (C-C’). Scale Bar: 20 µm (B-B’, C-C’, E-E’, F-F’). Statistical analysis was performed using Student’s t-test with Welch’s correction. ‘n’ represents each LG lobe. Values are displayed as Mean±SD. p-values indicating statistical significance are mentioned in the respective graphs (G).

To achieve this goal, we undertook an antibody-based staining approach to determine Ets21c expression in the LG. We detected Ets21c expression using immunofluorescence by using an antibody against Ets21c in the background of the whole LG reporter *HHLT*-Gal4 expressing GFP (Figure 1B-B’) and a niche-specific reporter, collier*-Gal4* expressing GFP. (Figure 1C-C’). We observed Ets21c expression across all the cellular subsets of the LG. The single-cell RNA-seq data from the fly hemocyte atlas reflected similar results indicating Ets21c expression profile across all different cellular subsets of the LG (Figure 1D).

Having observed Ets21c expression across all the cellular subsets of the LG, we examined how the hematopoietic parameters are affected due to Ets21c functional impairment at an organismal level. The whole animal Ets21c loss-of-function mutants showed a significant decrease in the number of Antennapedia (Antp)-positive niche cell numbers as compared to the wild type control (Figure 1E-G). Late third instar larval lymph glands from the *ets21c* loss of function mutants have a smaller LG size as compared to their wild type counterparts (Figure S1A-C). Additionally, *ets21c* mutant LGs also show defective blood cell differentiation as plasmatocytes (Figure S1D-F), and crystal cell differentiation (Figure S1G-I) is suppressed along with the complete absence of lamellocyte differentiation in the mutant (Figure S1J-L) as compared to the control quantified and represented graphically. Collectively, these data establish Ets21c to be a critical regulator governing niche numbers, organ size control, and differentiation in the *Drosophila* LG.

### Ets21c governs niche cell numbers and proliferation in a cell-autonomous manner

A smaller PSC size and suppressed blood cell differentiation in *ets21c* mutant led us to interrogate its cell-autonomous role in the hematopoietic niche. To investigate the role of Ets21c in the niche we expressed Ets21c knockdown and overexpression constructs in a targeted manner using a niche-specific Gal4 driver. The specificity of the Ets21c antibody along with the Ets21c knockdown and overexpression constructs were validated respectively by driving the knockdown or overexpression using whole LG-specific, *HHLT-Gal4* (Fig S2A-C’). *antp-Gal4*-mediated niche-specific Ets21c overexpression resulted in a significant increase in niche numbers (Figure 2C-C’, D), on the contrary Ets21c knockdown decreased niche numbers (Figure 2B-B’, D) as compared to the wild type control (Figure 2A-A’, D). In order to corroborate our findings, we used two other niche-specific Gal4 driver lines, *collier-*Gal4 and *ser9.6-*Gal4. *collier-Gal4-*mediated knockdown of Ets21c resulted in decreased niche numbers (Figure S3B-B’, D), while Ets21c overexpression promoted an increase in niche numbers in a cell-autonomous fashion (Figure S3C-C’, E) as compared to the respective wild type controls (Figure S3A-A’, D-E). Similar results were obtained upon *ser9.6-Gal4-*mediated Ets21c knockdown and overexpression (Figure S3F-H’, I). Due to its established role in promoting cell proliferation and driving tumor growth in the intestinal tissue and imaginal discs^26,27^, we hypothesized Ets21c to be governing niche cell proliferation, thereby tightly regulating their numbers in the LG. In order to determine the role of Ets21c in cell-autonomous niche proliferation, we examined the mitotic activity of niche cells upon Ets21c perturbation by assessing Phospho-histone H3 (pH3) mark in niche cells via immunofluorescence. True to our hypothesis, Ets21c knockdown resulted in decreased number of pH3-positive niche cells (Figure 2F-F’, H), while its overexpression increased this number (Figure 2G-G’, H) as compared to wildtype control (Figure 2E-E’, H). To strengthen this observation further, we investigated the effect of Ets21c perturbation on the cell cycle progression in the niche cells by introducing the fly FUCCI reporter construct^45^ in the background of Ets21c-overexpressing niche cells driven by *antp*-Gal4 (Figure S4A). We observed an increase in the proportion of niche cells progressing from the G2-M phase of the cell cycle upon Ets21c overexpression as compared to the control (Figure S4B-D). Together, these results indicate that Ets21c controls niche size by regulating niche cell proliferation.

**Figure 2:**
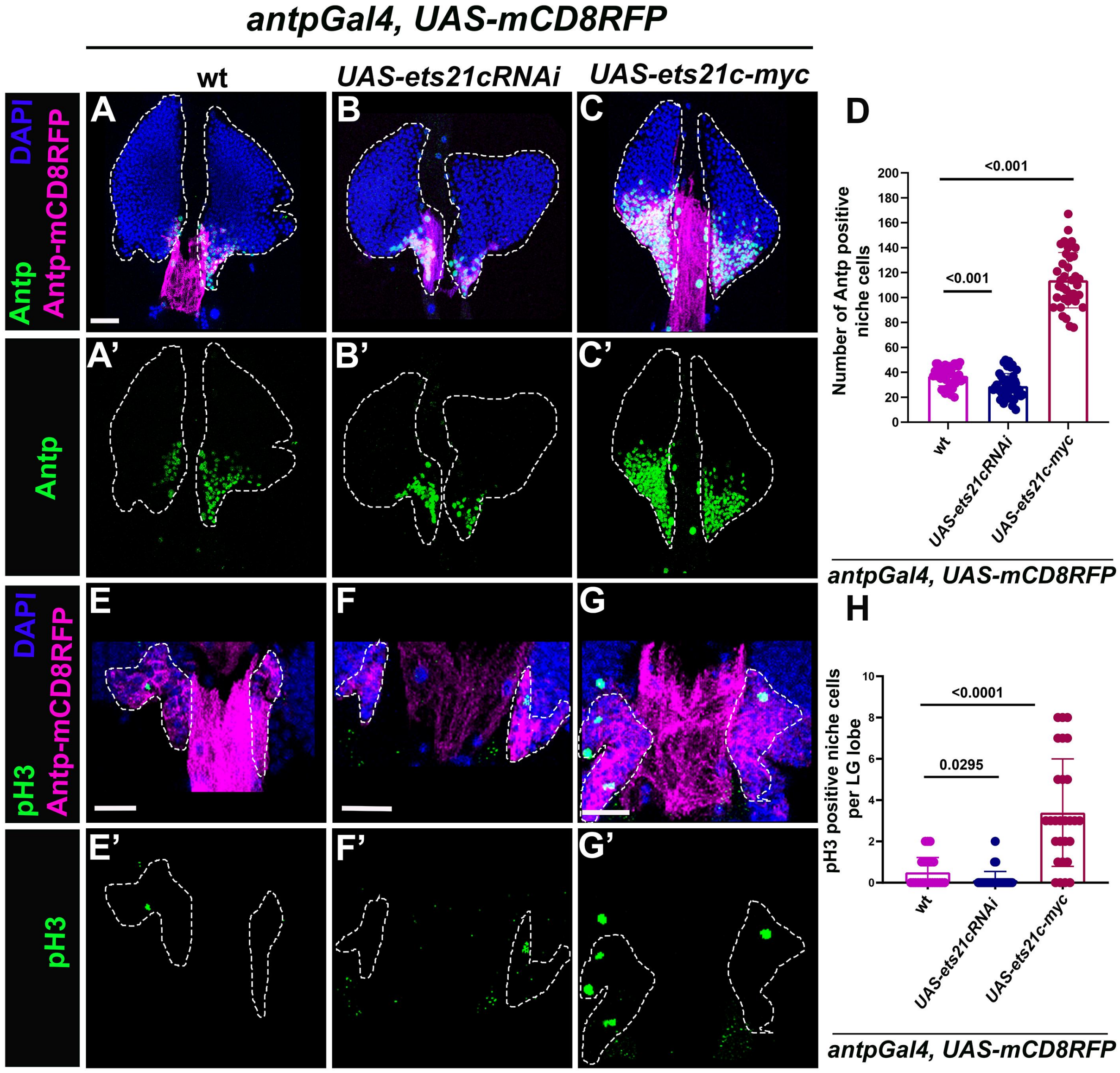
Ets21c governs niche cell maintenance and proliferation in a cell-autonomous manner. Antennapedia-positive niche cells marked by Antp (green) upon *antp-Gal4* mediated Ets21c knockdown (B-B’) or Ets21c overexpression (C-C’) as compared to the wild type control (A-A’), with niche cell numbers quantified and represented graphically (D; n=39 for wild type, n= 45 for Ets21c knockdown, and n=37 for Ets21c overexpression). Mitotically active niche cells marked by pH3 (green) upon *antp-Gal4* mediated niche-specific Ets21c knockdown (F-F’) or Ets21c overexpression (G-G’) as compared to the wild type control (E-E’), with pH3-positive niche cells per LG lobe quantified and represented graphically (H; n=24 for wild type, n=32 for Ets21c knockdown and n= 28 for Ets21c overexpression). Niche-specific perturbation was driven by *antp-Gal4* expressing *UAS-mCD8RFP* (magenta). Nuclei are stained with DAPI (Blue). White dotted lines represent the border around the primary LG lobe (A-A’, B-B’, C-C’) and around the niche (E-E’, F-F’, G-G’). Scale Bar: 20 µm (A-C’, E-G’). Statistical analysis was performed using Student’s t-test with Welch’s correction. ‘n’ represents each LG lobe. Values are displayed as Mean±SD. p-values indicating statistical significance are mentioned in the respective graphs (D, H).

### Niche-specific Ets21c overexpression promotes progenitor differentiation

Previous studies have established the importance of the niche in regulating progenitor differentiation and thereby affecting hematopoietic output^15,17,18,38,40,41^. This prompted us to investigate the effect of Ets21c on non-cell autonomous progenitor differentiation due to its modulation in the niche. Niche-specific Ets21c knockdown resulted in an overall decrease in plasmatocyte differentiation (Figure 3B, D) while crystal cell differentiation remained unaffected (Figure 3F, H) with a complete absence of lamellocyte lineage in these LG (Figure 3J, L). In contrast, niche-specific Ets21c overexpression resulted in a significant increase in plasmatocyte (Figure 3C, D) and crystal cell differentiation (Figure 3G, H). Strikingly, non-cell autonomous lamellocyte differentiation was observed upon Ets21c overexpression in the niche even in the absence of stress (Figure 3K, L) as compared to the wildtype control (Figure 3A, E, I, D, H and L). In accordance with the above results, overexpression of Ets21c using both *collier-Gal4* or *ser9.6-Gal4* resulted in lamellocyte differentiation whereas Ets21c knockdown in the niche did not result in lamellocyte differentiation using *ser9.6-Gal4* whereas knockdown using *collier-Gal4* had a modest 20% LGs positive for lamellocytes as compared to the respective parental wild type controls (Figure S3J-P, M, Q). This is an interesting observation as the niche has previously been shown to play an essential role in lamellocyte differentiation^38^. Upon pathogenic infection, the Reactive Oxygen Species (ROS) in the niche increases tremendously resulting in the secretion of Spitz, the EGFR ligand causing lamellocyte differentiation^19^. Collectively, these results indicate that modulation of Ets21c levels in the niche governs progenitor differentiation in the LG.

**Figure 3:**
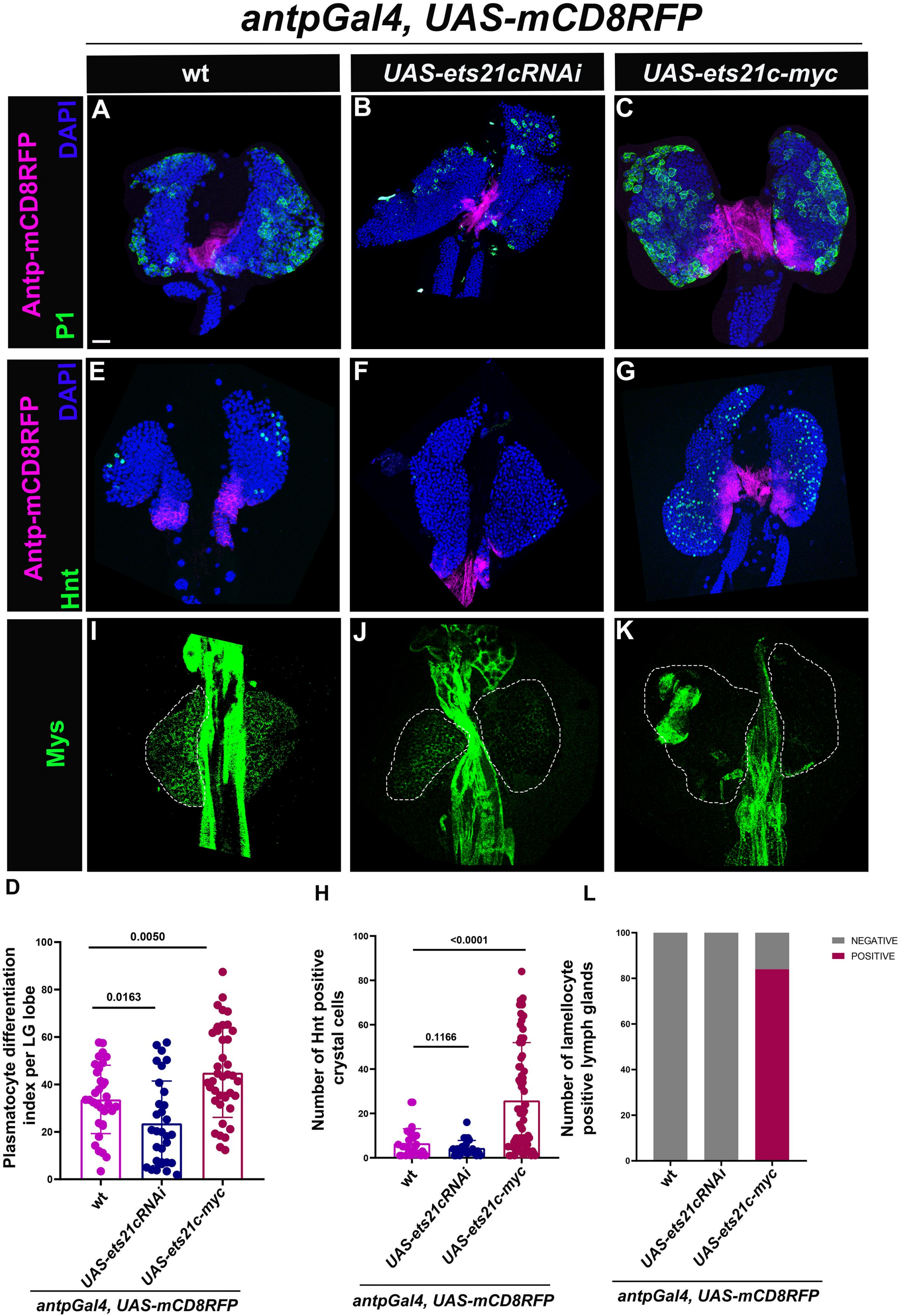
Ets21c overexpression in the niche promotes non-cell autonomous progenitor differentiation. Plasmatocyte differentiation marked by NimRodC1 (P1, green) upon *antp-Gal4-*mediated Ets21c knockdown (B) or Ets21c overexpression (C) compared to wild type (A). Plasmatocyte differentiation index per LG lobe quantified and represented graphically (D, n=33 for wild type, n= 31 for Ets21c knockdown, and n= 40 for Ets21c overexpression).. Crystal cell differentiation marked by Hindsight (Hnt, Green) upon *antp-Gal4-*mediated Ets21c knockdown (F) or overexpression (G) compared to wild type control (E). Number of Hnt-positive crystal cells per LG lobe quantified and represented graphically (H, n=29 for wild type, n=28 for Ets21c knockdown, and n= 74 for Ets21c overexpression). Lamellocyte differentiation marked by Myospheroid (Mys, Green) upon *antp-Gal4-*mediated Ets21c knockdown (J) or Ets21c overexpression (K) as compared to the wild type control (I). Percentage of lamellocyte-positive lymph glands quantified and represented graphically (L, N=15 for wild type, N= 15 for Ets21c knockdown, and N= 15 for Ets21c overexpression). White dotted lines represent the border around the LG primary lobe (I-K). Scale bar: 20 µm (A-C, E-G, I-K). Nuclei are labeled with DAPI (Blue). *UAS-mCD8RFP* (magenta) is expressed by *antp-Gal4* and marks the niche/PSC. Statistical analysis was performed using Student’s t-test with Welch’s correction. ‘n’ represents each LG lobe and ‘N’ represents one LG. Values are displayed as Mean±SD. p-values indicating statistical significance have been mentioned in the respective graphs (D, H).

### Ets21c regulates niche size via IIS/mTOR signaling

Since *ets21c* whole animal mutant as well as niche-specific perturbation of Ets21c both displayed altered niche size, we set out to investigate the mechanism by which Ets21c regulates niche size. The Interconnected Insulin/IGF signaling (IIS) and Target of Rapamycin (TOR) signaling pathways have been reported previously to regulate cell-autonomous niche size and progenitor differentiation^20,24,46^. Genetic perturbation of IIS/TOR pathway components such as InR (Insulin Receptor) knockdown or overexpression of TSC1 (Tuberous Sclerosis 1) or Phosphatase and tensin homolog (PTEN) results in decreased niche size. While constitutive activation of a downstream component Phosphoinositide 3-Kinase (PI3K) results in an increased niche numbers^20^. Interestingly, previous reports from other *Drosophila* organs suggests a probable link between Ets21c and IIS. In the adult *Drosophila* intestine, targeted Dam ID revealed Ets21c occupancy at the InR promoter^26^. Additionally, InR transcript levels were found to increase following knockdown of Capicua (Cic), a transcriptional repressor of Ets21c in the ISCs^33^. Together, these findings prompted us to explore the possibility of Ets21c coordinating with the IIS/TOR signaling to mediate cell-autonomous niche size control. Hence, we set out to examine the activity of IIS in the niche upon Ets21c perturbation.

In order to assess this, we introduced the PI3K reporter, tGPH^47^, in the Ets21c perturbation background. tGPH translocates from the cytoplasm to the membrane upon activation of Insulin signalling, thereby serving as a readout of PI3K activity. A membranous-to-cytoplasmic ratio of tGPH expression was measured in the control and Ets21c perturbation background to score for IIS activity. Niche-specific Ets21c knockdown resulted in a significant decrease in the membrane to cytoplasmic tGPH ratio (Figure 4B-B’, D), indicating low insulin signaling; on the other hand, Ets21c overexpression resulted in an increase in membrane to cytoplasmic ratio, reflecting increased insulin signaling (Figure 4C-C’, E) as compared to the respective wild type control (Figure 4A-A’, D-E). To validate our observations with the reporter, we stained the LGs with pAKT, a downstream target of Insulin signaling; true to the reporter assay, pAKT expression was found to be higher upon Ets21c overexpression (Figure S5A-B’, C). Since TOR signaling was also shown to regulate niche numbers and works with IIS, we assessed the status of TOR signaling upon Ets21c perturbation by staining the LGs with p4EBP, a downstream target of TOR. Niche-specific Ets21c knockdown resulted in decreased p4EBP expression (Figure 4G-G’, I) in the niche, while its overexpression resulted in increased p4EBP levels (Figure 4H-H’, I) as compared to the wildtype (Figure 4F-F’, I). Collectively, these results indicate that Ets21c expression positively correlates with the activation of IIS/TOR signaling. In order to investigate whether Ets21c is dependent on the IIS and TOR signaling pathways and to ascertain if Ets21c acts upstream or downstream to regulate niche size, we perturbed the IIS and TOR signaling pathways components in the Ets21c overexpression background, by knocking down InR and Raptor, respectively. We observed that inactivating IIS/TOR signaling alone in the niche resulted in a decrease in niche numbers when compared to the Ets21c overexpression alone, strikingly depleting InR and Raptor in the Ets21c overexpression genetic background resulted in decreased niche numbers as compared to the niche-specific Ets21c overexpression alone (Figure 4J-O’, P). We also probed for the expression of pAKT and p4EBP in the niche upon InR knockdown, Ets21c overexpression and IIS perturbation by InR knockdown in the Ets21c overexpression background. We observed an increase in pAKT upon Ets21c overexpression in the niche (S5E-E’, G), while InR knockdown resulted in decreased pAKT expression (S5D-D’, G). However, InR Knockdown in the Ets21c overexpression background showed no significant change in the pAKT expression as compared to Ets21c overexpression alone (S5F-F’, G). We speculate this could be due to the target used here for scoring, the pAkt antibody which detects pAKT Ser 473, a common target for IIS and TOR activation^48,49^. It is likely that more direct genetic reporters like tGPH could have abrogated reporter activity in InR knockdown genetic background which needs to be assessed. In order to probe if the linked TOR pathway is active or not in above conditions, we assayed for TOR target, p4EBP expression upon InR knockdown, Ets21c overexpression and upon InR knockdown in the Ets21c overexpression background. We observed a decrease in p4EBP expression upon InR knockdown in the Ets21c overexpression background (S5 J-J’, K) as compared to the parental controls, InR knockdown (S5H-H’, K) and Ets21c overexpression (S5 I-I’, K) respectively. Since, TOR signaling was also shown to affect niche proliferation, we assayed for a TOR target, p4EBP expression in TOR pathway perturbation conditions where we performed niche-specific Raptor knockdown in Ets21c overexpression background and found that p4EBP levels are significantly lower as compared to Ets21c overexpression alone and comparable to Raptor depletion in the niche (Figure S5L-N’, O). We were further interested in understanding whether Ets21c-mediated non-cell autonomous lamellocyte differentiation occurred via IIS/TOR signaling in the niche. To assess this, we inactivated Insulin signaling by depleting InR or TOR signaling by depleting Raptor in the Ets21c overexpression background. We found that non-cell-autonomous lamellocyte differentiation was independent of insulin signaling in the niche but partially dependent on TOR signaling (Figure S6A-F, G). Collectively, these results indicate that Ets21c is dependent on the IIS and TOR signaling pathway for niche size control, while it is partially dependent on TOR signaling for non-cell-autonomous lamellocyte differentiation.

**Figure 4:**
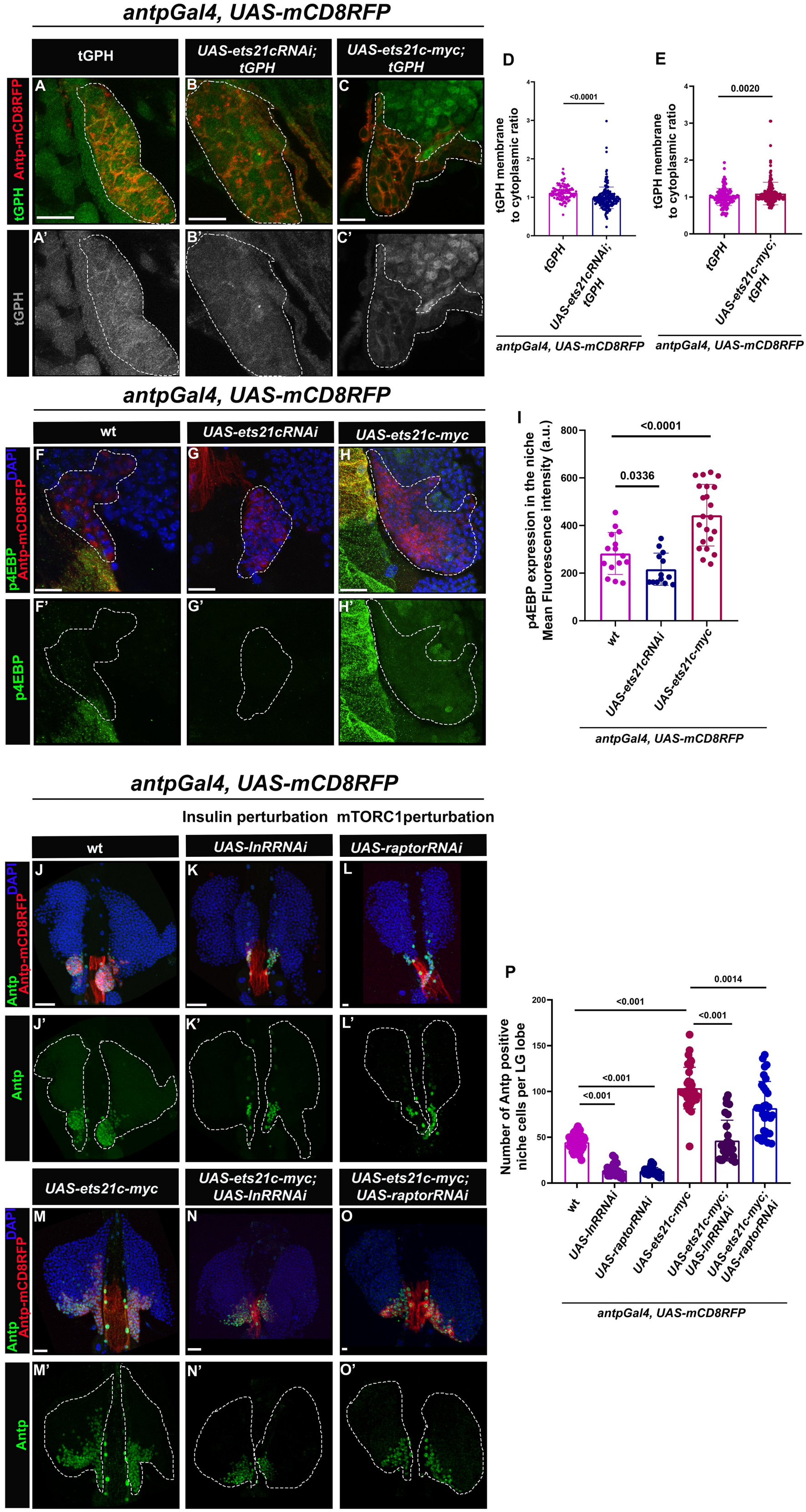
Ets21c regulates niche maintenance via IIS/mTOR signaling pathway. PI3K activity reporter tGPH (Green; Grayscale) in the niche (Red) upon *antp-Gal4* mediated Ets21c knockdown (B-B’) or Ets21c overexpression (C-C’) as compared to the wild type control (A-A’) with the tGPH membrane/cytoplasmic ratio quantified and represented graphically (D, n= 127 cells for wild type and n=192 cells for Ets21c overexpression) and (E, n=110 cells for wild type and n= 220 for Ets21c knockdown). mTORC1 activity marked by p4EBP (Green) in the niche (Red) upon *antp-Gal4-*mediated Ets21c knockdown (G-G’) or overexpression (H-H’) as compared to the wild type (F-F’), with p4EBP expression in the niche quantified and represented graphically (I, n= 15 for wild type, n=13 for Ets21c knockdown and n= 22 for Ets21c overexpression). Antennapedia positive niche cells marked by Antp (green) upon *antp-Gal4* mediated Insulin Receptor (InR) knockdown (K-K’), Raptor knockdown (L-L’), Ets21c overexpression (M-M’) or InR knockdown in the Ets21c overexpression genetic background (N-N’), Raptor knockdown in the Ets21c overexpression genetic background (O-O’) as compared to wildtype control (J-J’) with PSC cell numbers quantified and represented graphically (P, n= 31 for wild type, n= 33 for InR knockdown, n= 32 for Raptor knockdown, n= 35 for Ets21c overexpression, n= 29 for InR knockdown in the Ets21c overexpression background and n= 31 for Raptor knockdown in the Ets21c overexpression background). Nuclei are stained with DAPI (Blue). *UAS-mCD8RFP* (Red) is expressed by *antp-Gal4* and marks the niche. White dotted lines represent the border around the niche (A-C’, F-H’) and around the primary LG lobe (J’-L’, M’-O’). Scale Bar: 10µm (A-C’, O-O’), 20µm (F-H’, L-L’, M-M’, N-N’), 40µm (J-J’, K-K’). Statistical analysis was performed using Student’s t-test with Welch’s correction. ‘n’ represents a LG lobe (I, P), and ‘n’ represents the number of cells (D, E). Values are displayed as Mean±SD. p-values indicating statistical significance have been mentioned in the respective graphs (D, E, I and P).

### Capicua, acts as a transcriptional repressor of Ets21c and negatively regulates niche size

Our results so far indicated that Ets21c exerts niche size control via IIS/TOR signaling. Further, we sought to identify the upstream regulators of Ets21c that are important for niche size control and differentiation. Capicua (Cic), a transcriptional repressor of Ets21c, has been previously reported to regulate Ets21c function in the ISCs^26,33^. We therefore wanted to assess if Cic regulates Ets21c function in the hematopoietic niche and, in turn, regulates LG homeostasis (Figure 5A). Cic knockdown in the niche resulted in a significant increase in Ets21c expression in the niche (Figure 5B-C’, D). Niche-specific Cic knockdown resulted in a significant increase in niche numbers, while overexpression led to a decline in niche numbers as compared to the wild type (Figure 5E-G’, H). We then wanted to probe if Cic regulates mitotic activity in the niche cells. In line with the PSC size data, Cic overexpression in the niche resulted in a suppression of mitotic activity, whereas Cic depletion led to an increase in niche-specific mitotic activity as compared to the control (Figure 4I-K’, L). These results collectively show that Cic knockdown in the niche phenocopies the Ets21c overexpression phenotype and that Cic negatively regulates Ets21c. Cic and Ets21c are important regulators of niche size. We next sought to investigate whether Cic acts as the upstream regulator of Ets21c. To investigate this, we looked at Ets21c expression in the PSC following a double knockdown of Ets21c and Cic when compared to Cic knockdown alone. There was a significant decrease in the Ets21c levels in the double knockdown as compared to Cic knockdown alone. Ets21c levels in the double knockdown were higher as compared to the Ets21c knockdown parental control, indicating that Cic indeed acts upstream and negatively regulates Ets21c expression in the hematopoietic niche (Figure 4M-O’, P). Using this genetic epistasis experiment, we assessed if Cic also governs Ets21c function in the PSC size control. In comparison to the Cic knockdown, depleting Ets21c in the Cic knockdown background did not result in a significant change in the Antennapedia-positive niche cell numbers. We speculated that this could be due to other molecules acting downstream of Cic which could be regulating niche numbers; however, as compared to the Ets21c knockdown parental control, there were higher niche cell numbers in the double knockdown genetic background (Figure 4Q-S’, T).

**Figure 5:**
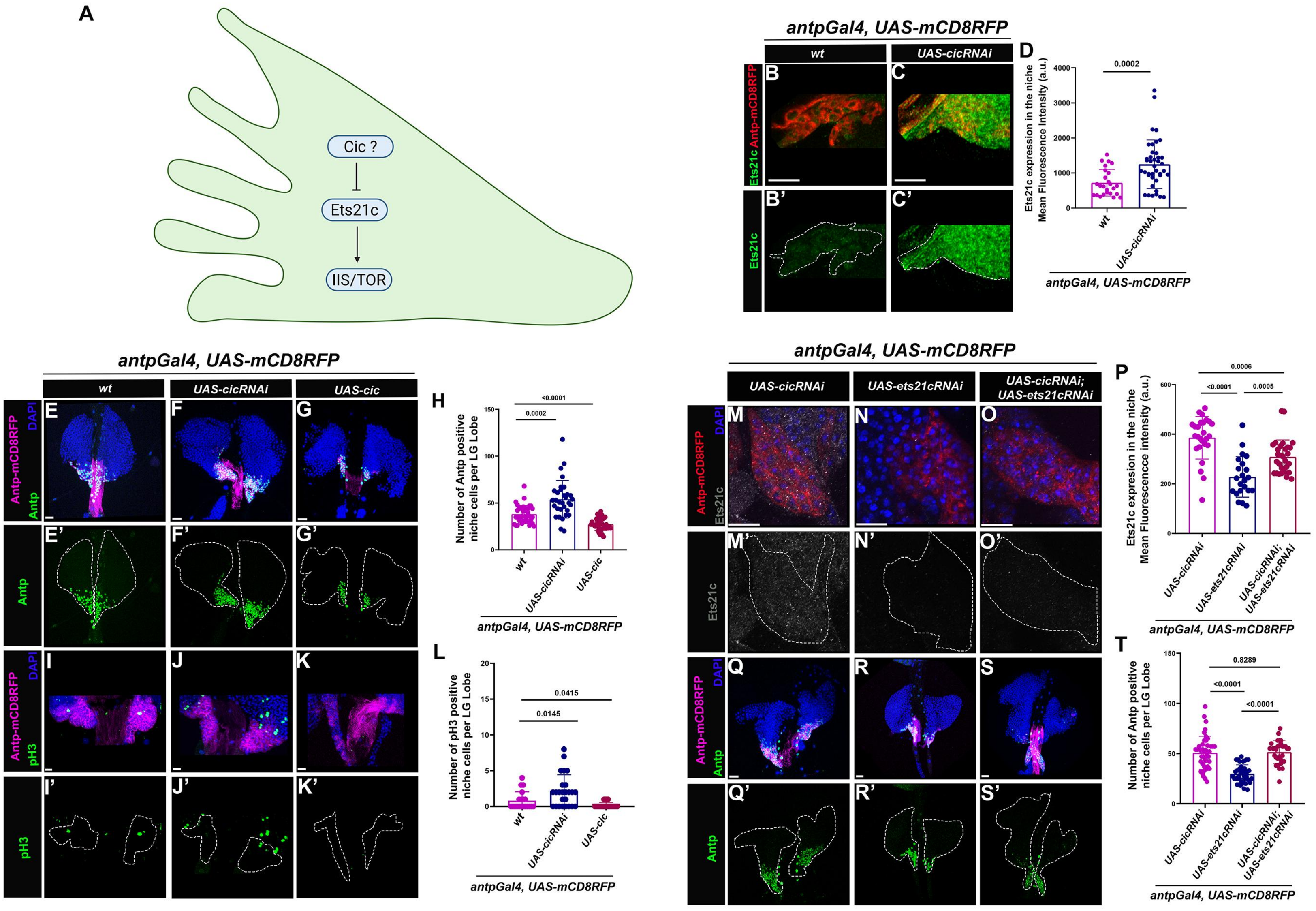
Capicua acts as a transcriptional repressor of Ets21c and negatively regulates niche cell numbers. Schematic depicting whether Capicua acts as an upstream regulator of Ets21c in the niche (A). Created in BioRender. Khadilkar, R. (2026) https://BioRender.com/0fol5xx. Ets21c expression (Green) upon *antp-Gal4*-mediated Cic knockdown (C-C’) compared to the wild type (B-B’). Mean Fluorescence intensity of Ets21c expression in the niche quantified and represented graphically (D, n= 25 for wild type, n= 40 for Cic knockdown). Antennapedia-positive niche cells marked by Antp (green) upon *antp-Gal4*-mediated Cic knockdown (F-F’), Cic overexpression (G-G’) compared to wild type (E-E’). Niche cell numbers quantified and represented graphically (H, n=31 for wild type, n=32 for Cic knockdown, n=35 for Cic overexpression). Mitotically active niche cells marked by pH3 (Green) upon *antp-Gal4*-mediated Cic knockdown (J-J’) and Cic overexpression (K-K’) compared to wild type control (I-I’); the number of pH3-positive niche cells are quantified and represented graphically (L, n= 20 for wild type, n=25 for Cic knockdown, n=28 for Cic overexpression). Ets21c expression (Grayscale) upon *antp-Gal4-*mediated Cic knockdown (M-M’), Ets21c knockdown (N-N’), and Ets21c knockdown in the Cic depletion genetic background (O-O’), with the mean fluorescence intensity of Ets21c expression quantified and represented graphically (P, n= 22 for Cic knockdown, n= 24 for Ets21c knockdown, and n=30 for Ets21c knockdown in the Cic depletion background). Antennapedia-positive niche cells marked by Antp (green) upon *antp-Gal4-*mediated Cic knockdown (Q-Q’), Ets21c knockdown (R-R’), or upon Ets21c knockdown in the Cic depletion genetic background (S-S’), with niche cell numbers quantified and represented graphically (T, n= 42 for Cic knockdown, n=40 for Ets21c knockdown, and n= 31 for Ets21c knockdown in the Cic depletion background). Nuclei are stained with DAPI (Blue). *UAS-mCD8RFP* (Red or Magenta) is expressed by *antp-Gal4* and marks the niche. White dotted lines represent the border around niche (B’-C’, I’-K’, M’-O’) and the primary LG lobe (E’-G’, Q’-S’). Scale bar: 20µm (B-C’, E-G’, Q-S’), 10 µm (I-K’, M-O’). Statistical analysis was performed using Student’s t-test with Welch’s correction. ‘n’ represents one LG lobe. Values are displayed as Mean±SD. p-values indicating statistical significance have been mentioned in the respective graphs (D, H, L, P and T).

We were also intrigued to determine whether Cic regulates the non-cell-autonomous lamellocyte differentiation mediated by Ets21c. To, examine this, we tested if Cic perturbation affects lamellocyte differentiation. Cic knockdown in the niche induced lamellocyte differentiation in all the LGs assessed, while lamellocyte differentiation remained absent in the niche-specific Cic overexpression or Ets21c knockdown genetic background. (Figure S7A-C, D). We now wanted to investigate whether the lamellocyte induction in the Cic-knockdown background was Ets21c-dependent. While Ets21c knockdown showed absence of lamellocyte differentiation, we wanted to understand whether depleting Ets21c in the Cic knockdown background would suppress lamellocyte differentiation. Depleting Ets21c in the Cic knockdown background resulted in the complete absence of lamellocytes Indicating a critical role of Ets21c in regulating lamellocyte differentiation (Figure S7E-G, H).

Since Ets21c perturbation in the niche impinges on IIS/TOR signaling, we wanted to determine whether IIS and TOR activity in the niche are altered upon Cic perturbation. Cic knockdown was previously reported to result in increased transcripts of InR^33^. However, whether Cic restricts IIS and TOR activity in the niche and whether its depletion in the niche results in changes in IIS/TOR activity has not been explored. Our data show that niche-specific Cic knockdown significantly increased both pAKT and p4EBP levels in the niche. (Figure S8A-E’, C and F). In order to delineate if this activation was Ets21c-dependent, we depleted Ets21c in the Cic knockdown background. This resulted in a significant decrease in pAKT and p4EBP levels compared with Cic knockdown alone. (Figure S8G-M’, J and N). These results collectively show that Cic acts as an upstream transcriptional repressor of Ets21c and regulates niche size and lamellocyte differentiation. Cic is dependent on Ets21c for niche size control, which is mediated through the activation of the IIS and TOR signaling pathways.

### EGFR acts upstream and regulates Ets21c function in the hematopoietic niche

Our observations so far indicate that Ets21c regulates niche size via IIS/TOR signaling and Cic is an upstream regulator of Ets21c, acting as a repressor. Now, in order to dissect this entire signaling cascade functional in the niche and to understand factors regulating its size during development, we sought out to investigate molecules that lie upstream of Capicua. Previous studies have shown EGFR/Ras signaling to act upstream of Cic and regulate its function^33,50–52^ . Specifically, activation of Receptor Tyrosine Kinase (RTK) signaling results in the phosphorylation of a downstream target ERK^33,53–55^, upon phosphorylation, ERK is known to shuttle into the nucleus and phosphorylate Cic, an inhibitory phosphorylation which results in its translocation from the nucleus to the cytoplasm^33^. We hence set out to determine which RTK acts upstream in this cascade (Figure 6A). With this in mind, we started by probing the role of Pvr (PDF-VEGF receptor) in the niche. Since Pvf1, its ligand was reported to be a target of Ets21c, we speculated that there could be feedback through which Pvr/Ras signaling could in turn regulate Ets21c in the niche and govern niche size^26^. To examine this possibility, we expressed a constitutively active form of Pvr in the niche, however, Pvr activation did not result in niche expansion (Figure 6B-C, D). If Pvr was indeed upstream of Cic-Ets21c, its activation would have resulted in an increased niche number. Based on an earlier study EGFR was reported to regulate Cic function in the intestinal stem cells^33^. Hence, we sought to assess if perturbating EGFR affects niche size and whether EGFR acts as the upstream regulator. Although EGFR activation and the role of its ligand Spitz have been linked with lamellocyte differentiation in the LG in an earlier study^19^, its role in regulating niche cell numbers has been poorly explored. Niche-specific EGFR knockdown resulted in decreased niche numbers, while its constitutive activation resulted in increased niche numbers as compared to wild type control (Figure 6E-G’, H). To ascertain that EGFR is indeed acting upstream, we evaluated whether EGFR activation regulates Ets21c expression. We observed that constitutive activation of EGFR in the niche resulted in increased Ets21c levels (Figure 6I-J’, K). We then probed for downstream IIS/TOR signaling targets upon EGFR activation in the niche (Figure S9A). We observed increased expression of pAKT and p4EBP upon EGFR activation in the niche (Figure S9B-F’, D and G). Collectively, these experiments show that EGFR regulates niche homeostasis via Ets21c converging on IIS and TOR signaling pathways. Further, genetic epistasis experiments were performed where we depleted Ets21c in the niche in the genetic background of constitutively active EGFR and observed a rescue of the PSC size expansion phenotype (Figure 6L-N’, O). Since the role of EGFR and its ligand Spitz has very well been characterized in the context of lamellocyte differentiation in the LG^19^ we wanted to understand if EGFR activation in the niche resulting in lamellocyte differentiation was Ets21c dependent. To examine this, we depleted Ets21c in the EGFR activation background in the niche, this severely affected lamellocyte differentiation. Around 58% of the LGs did not show any induction of lamellocyte differentiation (Figure S9H-K). These results indicate that EGFR mediated regulation of Ets21c in the niche plays a critical role in mediating lamellocyte differentiation.

**Figure 6:**
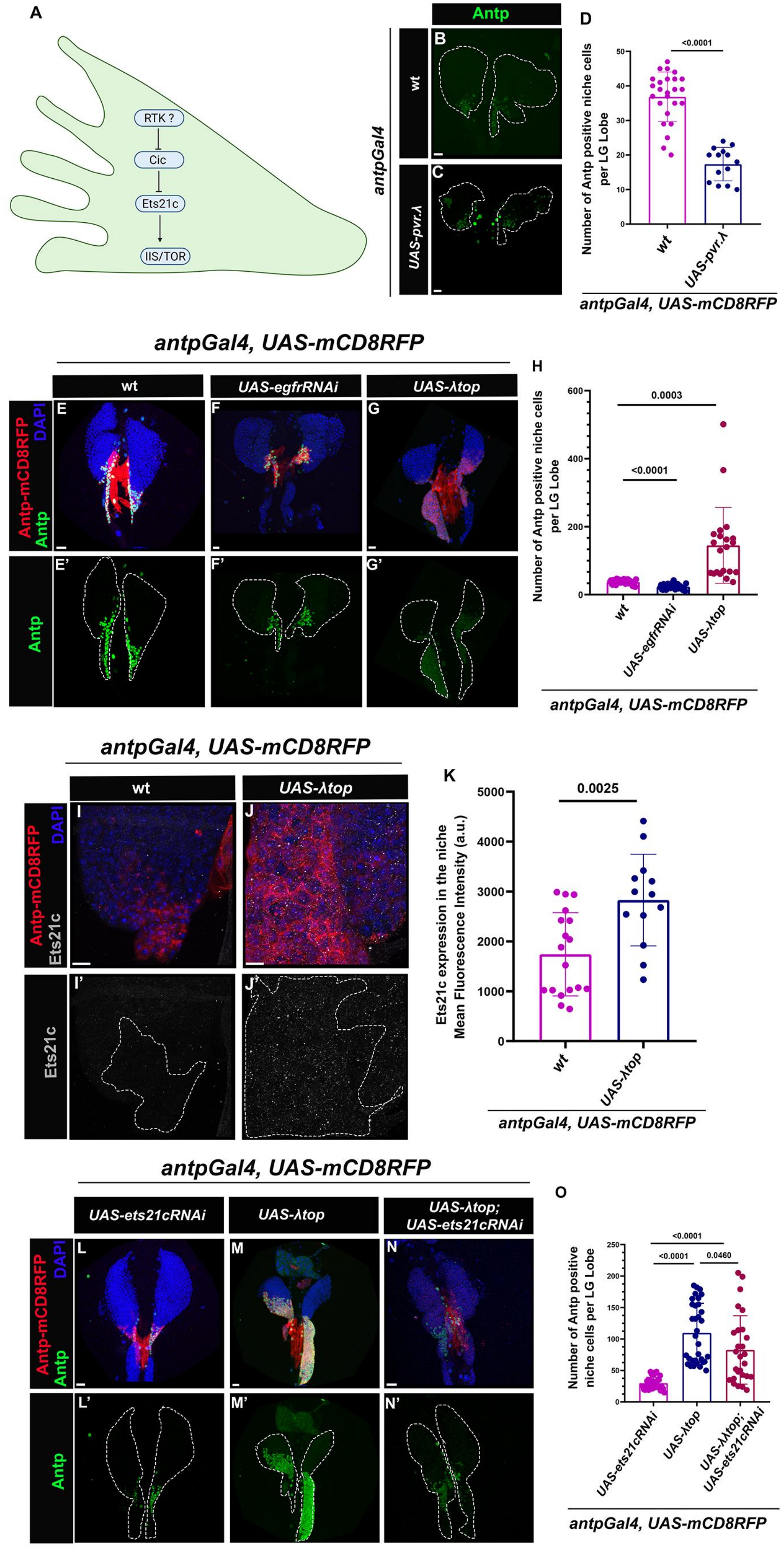
EGFR acts upstream and regulates Ets21c function in the niche. Schematic posing a question of whether an RTK lies upstream of Cic-Ets21c-IIS/TOR signaling in the niche (A). Created in BioRender. Khadilkar, R. (2026) https://BioRender.com/tslal1v. Antennapedia-positive niche cells (green) upon *antp-Gal4-*mediated expression of a constitutively active version of Pvr (C) compared to wild type control (B), with niche cell numbers quantified and represented graphically (D; n=25 for wild type, n=14 for Pvr activation). Antennapedia-positive niche cells (Green) upon *antp-Gal4*-mediated EGFR knockdown (F-F’) or EGFR constitutive activation by λtop (G-G’) as compared to the wild type control (E-E’), with niche cell numbers quantified and represented graphically (H; n= 33 for wild type, n=34 for EGFR knockdown, and n=21 for EGFR activation). Ets21c expression (Grayscale) upon *antp-Gal4*-mediated EGFR constitutive activation (J-J’) compared to the wild type control (I-I’). Mean fluorescence intensity of Ets21c expression in the niche quantified and represented graphically (K; n= 18 for wild type, n=13 for EGFR activation). Antennapedia-positive niche cells upon *antp-Gal4*-mediated Ets21c knockdown (L-L’), EGFR constitutive activation (M-M’), or upon Ets21c knockdown in the EGFR activation genetic background (N-N’). Antennapedia-positive niche cells per LG lobe quantified and represented graphically (O; n= 37 for Ets21c knockdown, n= 33 for EGFR activation, and n = 27 for Ets21c knockdown in the EGFR activation background). Nuclei are stained with DAPI (Blue). *UAS-mCD8RFP* (Red) is expressed by *antp-Gal4* and marks the niche/PSC. White dotted lines mark the boundary around the LG (B-C, E’-G’, L’-N’) and the PSC/Niche (I’-J’). Scale bar: 20 µm (B-C, E-E’, G-G’, L-N’); 10µm (F-F’, I-J’). Statistical analysis was performed using Student’s t-test with Welch’s correction. ‘n’ represents a LG lobe. Values are displayed as Mean±SD. p-values indicating statistical significance have been mentioned in the respective graphs (D, H, K and O).

### Ets21c overexpression in the PSC results in increased Spitz abundance in the niche and rewires the actin cytoskeleton of the niche cells

Since our results indicated that Ets21c regulates the niche size and its perturbation in the niche non-autonomously controls differentiation, we wanted to investigate if Ets21c regulates the ability of the niche cells to communicate with the progenitors. PSC not only helps in progenitor maintenance but also primes them towards differentiation. Previous studies reported that niche cells extend numerous thin, actin rich cytoneme like structures into the neighboring medullary zone, and these act as a conduit between the niche and the neighboring progenitors^15,21,41,56^. To examine the communication between niche and progenitors, we introduced Green fluorescent protein-Moesin Actin-binding Domain (GMA)^57^, a reporter that allows us to visualize F-actin-rich cytoneme like structures in the Ets21c overexpression background in the niche, and observed that the actin filopodial length and number were significantly reduced as compared to the control (Figure 7B-C’, D-E). The compromised filopodial extensions indicate poor communication with the progenitors and could result in aberrant progenitor differentiation. Now, having demonstrated that EGFR acts upstream and regulates Ets21c function in the niche, we wanted to assess the expression of Spitz, the EGFR ligand in the hematopoietic niche, upon Ets21c overexpression (Figure 7A). We found increased Spitz abundance in the niche upon Ets21c overexpression in the niche as compared to the wild type (Figure 7F-G’, H). Taken together, these findings indicate that Ets21c rewires niche cell architecture, and its overexpression results in increased Spitz abundance in the niche.

**Figure 7:**
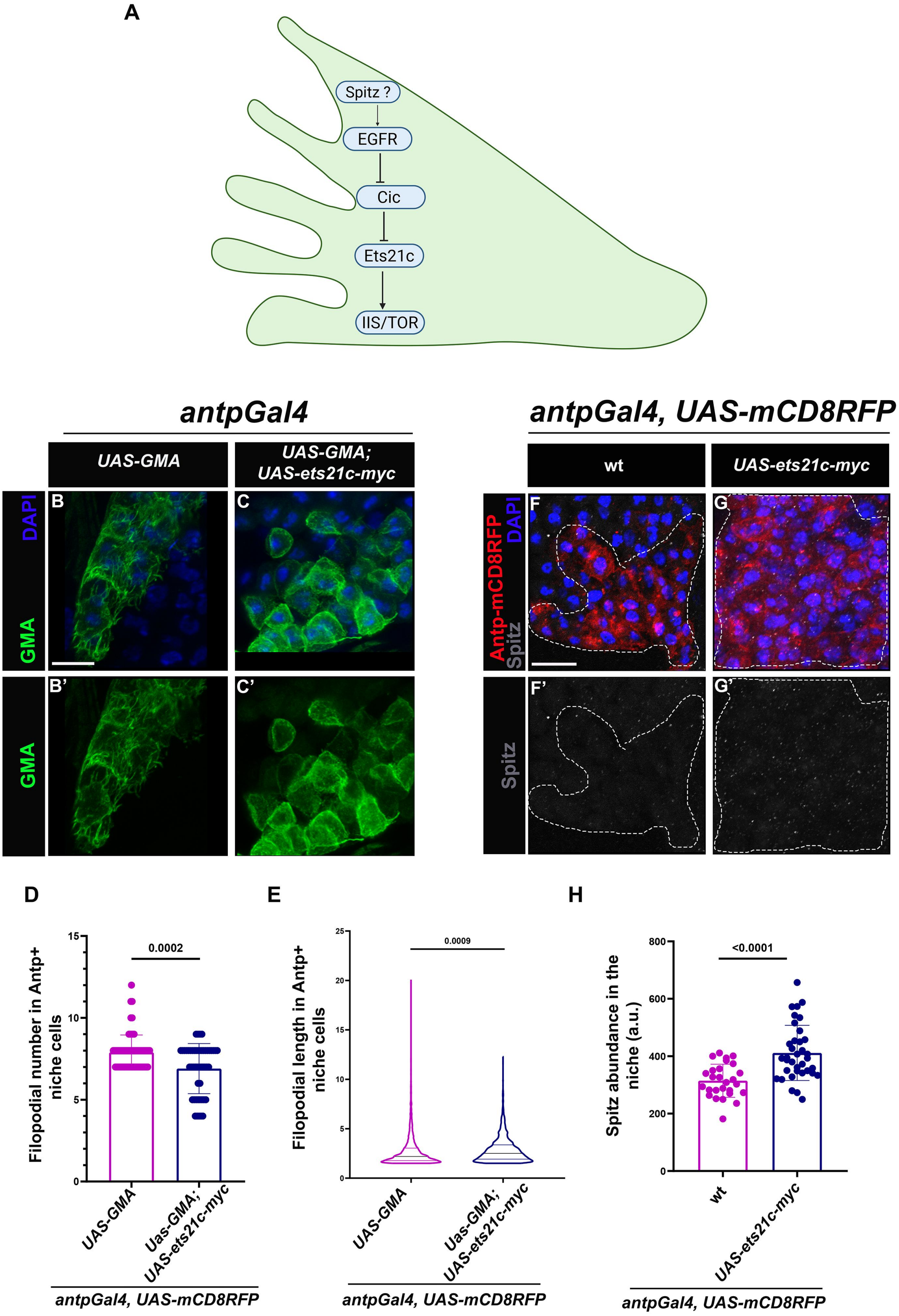
Niche-specific Ets21c overexpression results in cytoskeletal defects in the niche cells and an overall increased Spitz abundance in the niche. Schematic illustration on probing the role of the EGFR ligand, Spitz in the niche. Created in BioRender. Khadilkar, R. (2026) https://BioRender.com/h9ygp1f. Green Fluorescence Protein-Moesin Actin-binding domain reporter GMA (Green) in the niche upon *antp-Gal4* mediated Ets21c overexpression (C-C’) compared to the wild type (B-B’). Filopodial number in Antp-positive niche cells quantified and represented graphically (D; n= 65 cells for wildtype, n=50 cells for Ets21c overexpression) and filopodial length in Antp-positive cells quantified and represented graphically (E; n=3555 cells for wildtype and n= 2020 cells overexpressing Ets21c). Spitz (Grayscale) expression in the niche upon *antp-Gal4* mediated Ets21c overexpression (G-G’) as compared to wild type (F-F’). Spitz abundance in the niche quantified and represented graphically (H; n=27 for wildtype, n=36 for Ets21c overexpression). Nuclei are stained with DAPI (Blue). White dotted lines mark the boundary around the PSC (F-G’). *UAS-mCD8RFP* (Red) is expressed by *antp-Gal4* and marks the niche. Scale Bar: 10µm (B-C’, F-G’). Statistical analysis was performed using Student’s t-test with Welch’s correction. ‘n’ represents the number of cells in B-C’ and LG lobe in F-G’. Values are displayed as Mean±SD. p-values indicating statistical significance have been mentioned in the respective graphs (D, E and H).

### EGFR governs niche size control in a ligand-dependent manner

Since Ets21c overexpression in the niche led to increased abundance of Spitz in the niche, we wanted to address whether EGFR-mediated signaling in the niche is Spitz-dependent or not. We perturbed Spitz expression in the niche and observed that Spitz knockdown resulted in a significant decrease in the niche cells, while expressing a secreted form of Spitz in the niche resulted in increased niche size (Figure 8B-D’, E). Since Spitz regulates the PSC size in an autonomous manner, we wanted to investigate if Ets21c is dependent on Spitz for niche expansion. Niche-specific Spitz knockdown in the Ets21c overexpression genetic background resulted in a modest decrease in the niche numbers when compared to Ets21c overexpression alone, indicating that the niche expansion phenotype is indeed Spitz-dependent (Figure 8F-H’, I).

**Figure 8:**
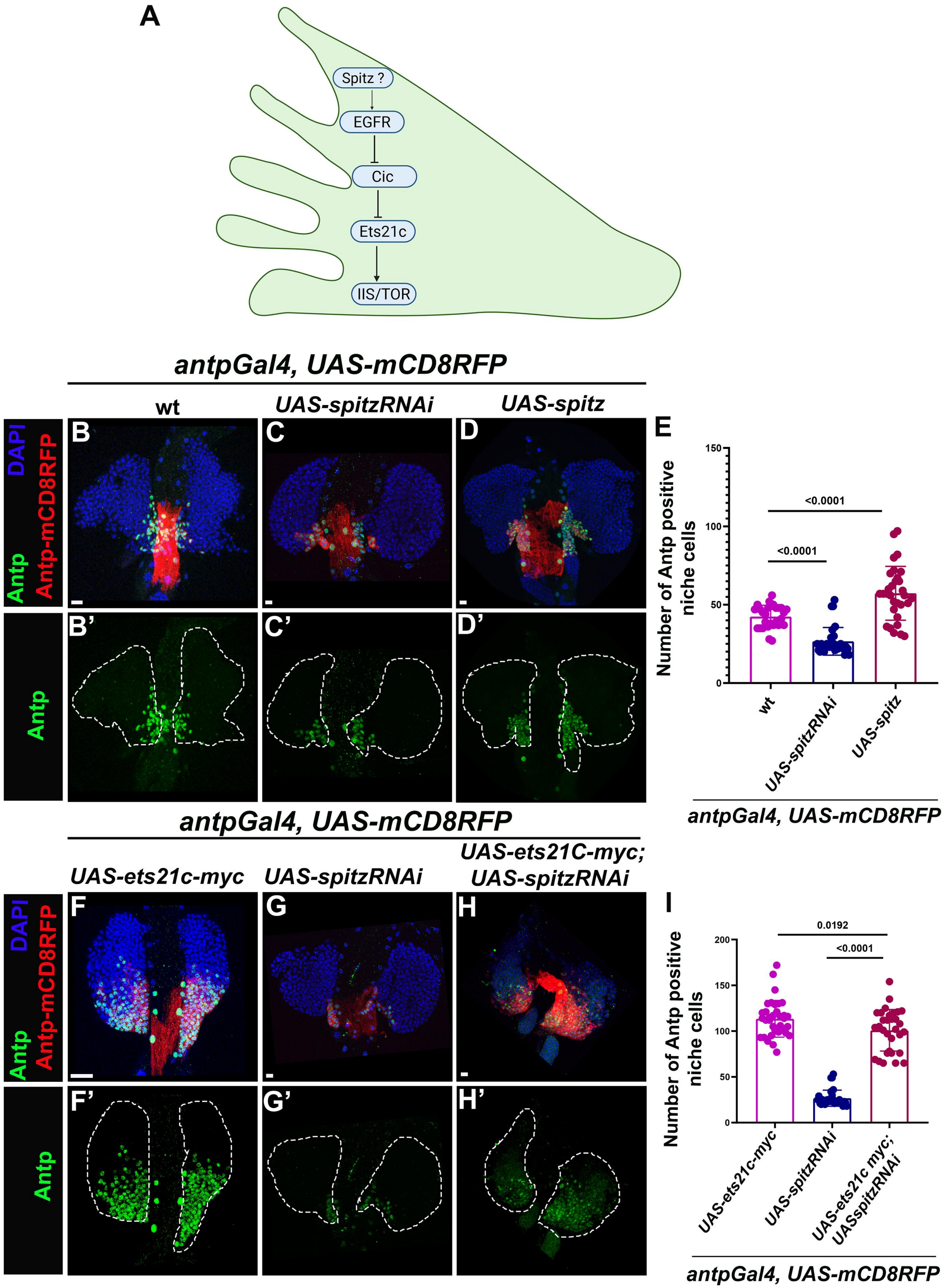
Spitz mediated EGFR signaling regulates niche cell numbers. Schematic posing a question whether the role of Ets21c in the niche size control is regulated by the EGFR ligand, Spitz (A). Created in BioRender. Khadilkar, R. (2026) https://BioRender.com/h9ygp1f. Antennapedia positive niche cells (green) upon *antp-Gal4* mediated Spitz knockdown (C-C’) or Spitz overexpression (D-D’) compared to the wild type control (B-B’). Antennapedia positive niche cells quantified and represented graphically (E; n=28 for wildtype, n=31 for Spitz knockdown and n=31 for Spitz overexpression). Antennapedia positive niche cells (green) upon *antp-Gal4* mediated Ets21c overexpression (F-F’), Spitz knockdown (G-G’) or upon Spitz knockdown in the Ets21c overexpression genetic background (H-H’). Antennapedia positive niche cells quantified and represented graphically (I; n=35 for Ets21c overexpression, n=31 for Spitz knockdown and n= 32 for Spitz knockdown in the Ets21c overexpression genetic background). Nuclei are stained with DAPI (Blue). *UAS-mCD8RFP* (Red) is expressed by *antp-Gal4* and marks the niche. White dotted lines indicate boundaries around the LG (B’-D’, F’-H’). Scale bar: 20µm (B-B’, F-F’) 10µm (C-C’, D-D’, G-G’, H-H’). Statistical analysis was performed using Student’s t-test with Welch’s correction. ‘n’ represents one LG lobe. Values are displayed as Mean±SD. p-values indicating statistical significance have been mentioned in the respective graphs (E, I).

### Ets21c is essential for infection-induced niche expansion

Ets21c has been reported as a stress-inducible transcription factor and is responsive to oxidative stress^26^. Upon oxidative stress, Ets21c triggers proliferation of intestinal stem cells (ISCs) and causes apoptosis of the differentiated cells^26^. Ets21c is an early stress response gene with its expression found to be induced following Lipopolysaccharide (LPS) treatment in S2 cells cultured in vitro^30^ . Although Ets21c is known as an infection-induced transcription factor, its role in regulating hematopoietic niche homeostasis during physiological or stress conditions remains poorly explored. Infection induced stress has been shown to trigger an increase in niche numbers in the LG^21^. Our results so far suggest an important role for Ets21c in regulating niche size; hence, we sought to investigate its role in the LG niche under emergency or stress conditions. We then set out to understand how infection affects Ets21c expression and, in turn, niche numbers in the LG, and whether the EGFR-Cic-Ets21c-IIS-TOR axis was functional under stress (Figure 9A). Infection-induced stress resulted in increased levels of Ets21c in the niche as compared to the sucrose control (Figure 9B-C’, D). Additionally, we assayed readouts such as pERK and downstream targets of IIS/TOR signaling in the niche post-infection. We observed increased expression of pERK and p4EBP in the niche upon infection, while pAKT levels decreased significantly (Figure S10A-H’, C, F and I). In line with previous literature, we also found an increase in niche numbers after *P. rettgeri* infection-induced stress (Figure 9E-F’, I and J). In order to assess whether Ets21c is essential for responding to the infection-induced stress by causing niche size expansion, the larvae bearing niche-specific Ets21c knockdown were subjected to infection stress, and it was observed that there was a significant decrease in the niche numbers compared to their respective sucrose control (Figure 9G-H’, K and L). To dissect the contributions of other components of this signaling cascade under stress conditions, we sought to determine whether perturbing EGFR, Cic, IIS, or TOR signaling components affects niche cell numbers during infection-induced stress. There was no significant difference in the niche numbers upon infection as compared to the sucrose control upon niche-specific EGFR knockdown (Figure S11A-B’, C and D), InR knockdown (IIS) (Figure S11I-J’, K and L), or Raptor knockdown (TOR) (Figure S11M-N’, O and P), which indicates that niche expansion does not occur under stress conditions when components like EGFR, InR, or Raptor are depleted from the niche. However, niche-specific Cic overexpression resulted in a significant decrease in niche numbers post-infection as compared to niche-specific Cic overexpression sucrose controls. (Figure S11E-F’, G and H). Collectively, these results indicate that Ets21c induction in the niche is important during infection-induced stress. EGFR and TOR signaling pathways were found to be activated in the hematopoietic niche upon infection-induced stress. Perturbing EGFR, Cic, Ets21c, InR, or Raptor was found to impair the hematopoietic niche’s ability to respond to infection-induced stress by failing to trigger niche expansion.

**Figure 9:**
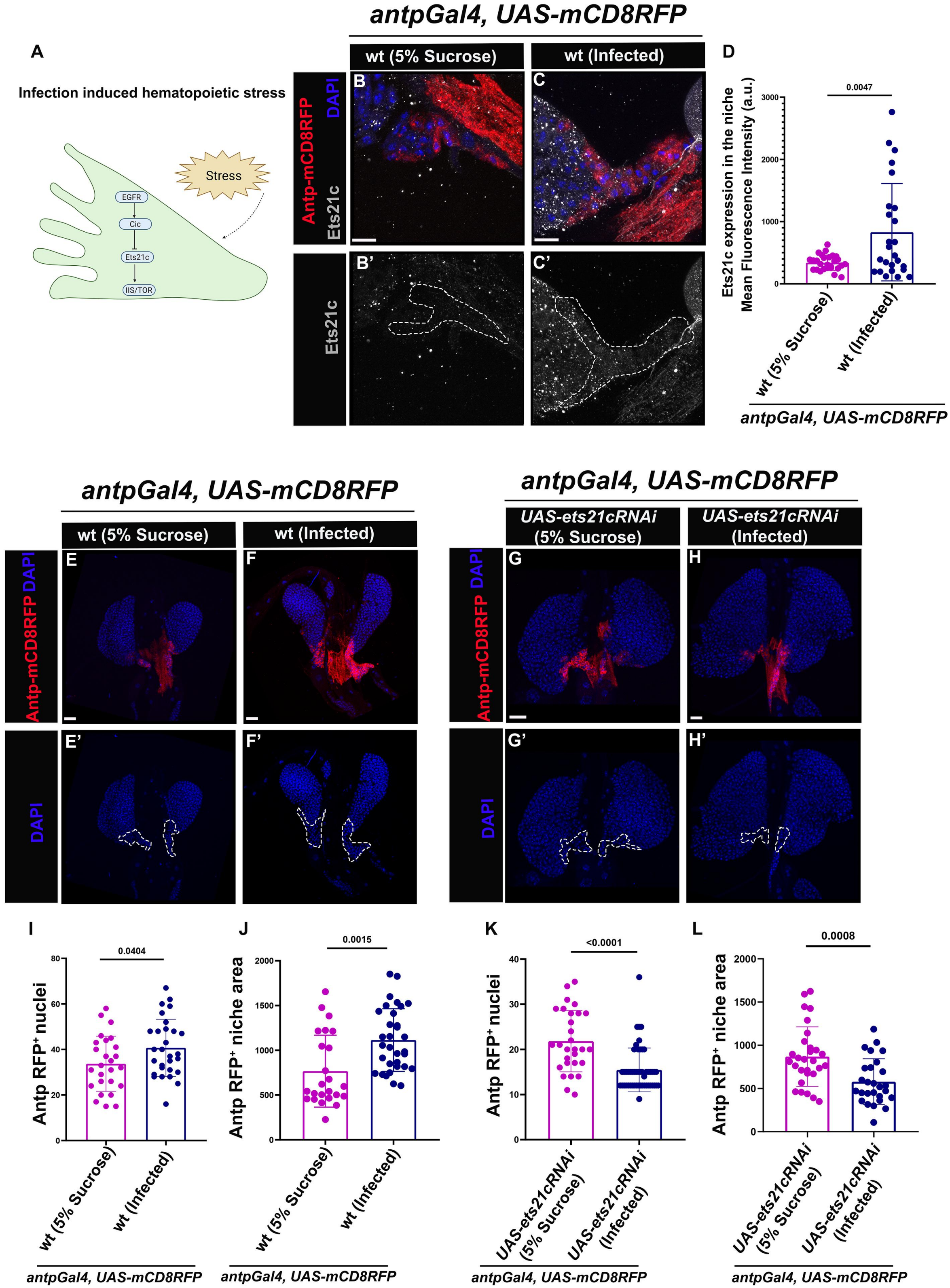
Ets21c is essential for infection induced niche expansion in the LG. Schematic depicting how niche responds to an infection induced stress and testing whether the EGFR-Cic-Ets21c-IIS/TOR axis acts during infection Created in BioRender. Khadilkar, R. (2026) https://BioRender.com/iys608k (A). Ets21c expression (Grayscale) upon *P.rettgeri* infection (C-C’) compared to sucrose control (B-B’). Ets21c levels in the niche quantified as Mean Fluorescence intensity in and represented graphically (D, n=27 for Sucrose control and n=25 for the infected group). Antennapedia positive niche cells marked by Antp-mRFP (Red) upon *P.rettgeri* infection (F-F’) as compared to sucrose control (E-E’) with the quantification of Antp-mRFP positive cells (I; n=26 for sucrose control and n=29 for the infected group) and Antp-mRFP positive niche area (J; n=30 for sucrose control, n=25 for the infected group) represented graphically. Antennapedia positive niche cells marked by Antp-mRFP (Red) upon *P.rettgeri* infection in the larvae with *antp-Gal4* mediated Ets21c knockdown (H-H’) as compared to its respective sucrose control (G-G’) with the quantification of Antp-mRFP positive nuclei (K; n= 29 for sucrose control and n=27 for the infected group) and Antp-mRFP positive niche area (L; n=29 for sucrose control and n= 50 for the infected group) represented graphically. Nuclei are stained with DAPI (Blue). *UAS-mCD8RFP* (Red) is expressed by *antp-Gal4* and marks the niche. White dotted lines indicate boundaries around the niche (B-C’, E’-F’, G’-H’). Scale bar: 10µm (B-C’, E-F’, G-H’). Statistical analysis was performed using Student’s t-test with Welch’s correction. ‘n’ represents one LG lobe. Values are displayed as Mean±SD. p-values indicating statistical significance have been mentioned in the respective graphs (D, I, J, K and L).

### Ectopic ERG expression promotes niche expansion and non-cell autonomous lamellocyte differentiation

Given the requirement of Ets21c in regulating niche expansion during developmental and infection induced stress, we wanted to move a step ahead and investigate whether its mammalian counterpart, Ets Related Gene (ERG) has a conserved role and if it could functionally influence niche behavior. The ETS family transcription factors are characterized by the presence of the two domains: the ETS domain, which binds DNA in a specific manner and the Pointed (PNT) domain, which acts as docking site for Mitogen Activated Protein Kinase (MAPK)^31,44,58,59^. ERG displays an identity of 86% with the ETS domain and 26% with the PNT domain of Ets21c^31^. ERG, is reported to be upregulated during AML and is classified as a poor prognostic marker^32^. Its role is well established during definitive hematopoiesis and is essential for HSC renewal and function^60,61^. ERG is also shown to be essential for survival of leukemic cells and decreased ERG expression is associated with apoptosis of HSPCs^62^. This prompted us to investigate its role in niche size control. Niche-specific ectopic ERG expression resulted in a significant increase in niche numbers as compared to the wild type control (Figure S12A-B’, C). Similar to the Ets21c overexpression phenotype, lamellocyte differentiation was also observed upon ERG overexpression in the niche, with around 64% of the LGs showing lamellocyte differentiation as compared to the control (Figure S12D-E, F). Collectively, these data indicate that ectopic ERG expression phenocopies Ets21c overexpression in the hematopoietic niche.

Overall, our study demonstrates how Ets21c regulates hematopoiesis by acting as a mediator standing at the interface of developmental and infection-induced stress signaling. Our results show that Ets21c is a critical regulator of niche size in the LG and controls IIS/TOR signals for this function. Spitz-EGFR-Capicua act upstream of Ets21c in regulating this phenotype. This study also establishes Ets21c as an essential factor for mediating niche expansion during emergency hematopoiesis. Expression of Ets21c is shown to be elevated upon activation of the EGFR pathway in the niche, with Cic acting as the transcriptional repressor, which constrains Ets21c expression during development in the hematopoietic niche. Ets21c overexpression in the niche results in hyperactivation of IIS and TOR signaling and also results in increased Spitz levels. EGFR, Cic, and components of the IIS /TOR pathways function with Ets21c and appear important for niche expansion under infection stress, as their absence dampens this response. Ets21c promotes non-cell autonomous lamellocyte differentiation in the LG. Overall, Ets21c is a stress-inducible transcription factor that not only regulates blood cell homeostasis in the LG by controlling niche size during development but also during infection-induced stress (Figure 10). This study provides insights into how certain molecules can act as rheostats between physiology and stress, thereby regulating homeostasis, and how their functions could be confined to specific cell populations within an organ. This opens avenues for further investigation into pathological hematopoiesis during infection or disease scenarios.

**Figure 10:**
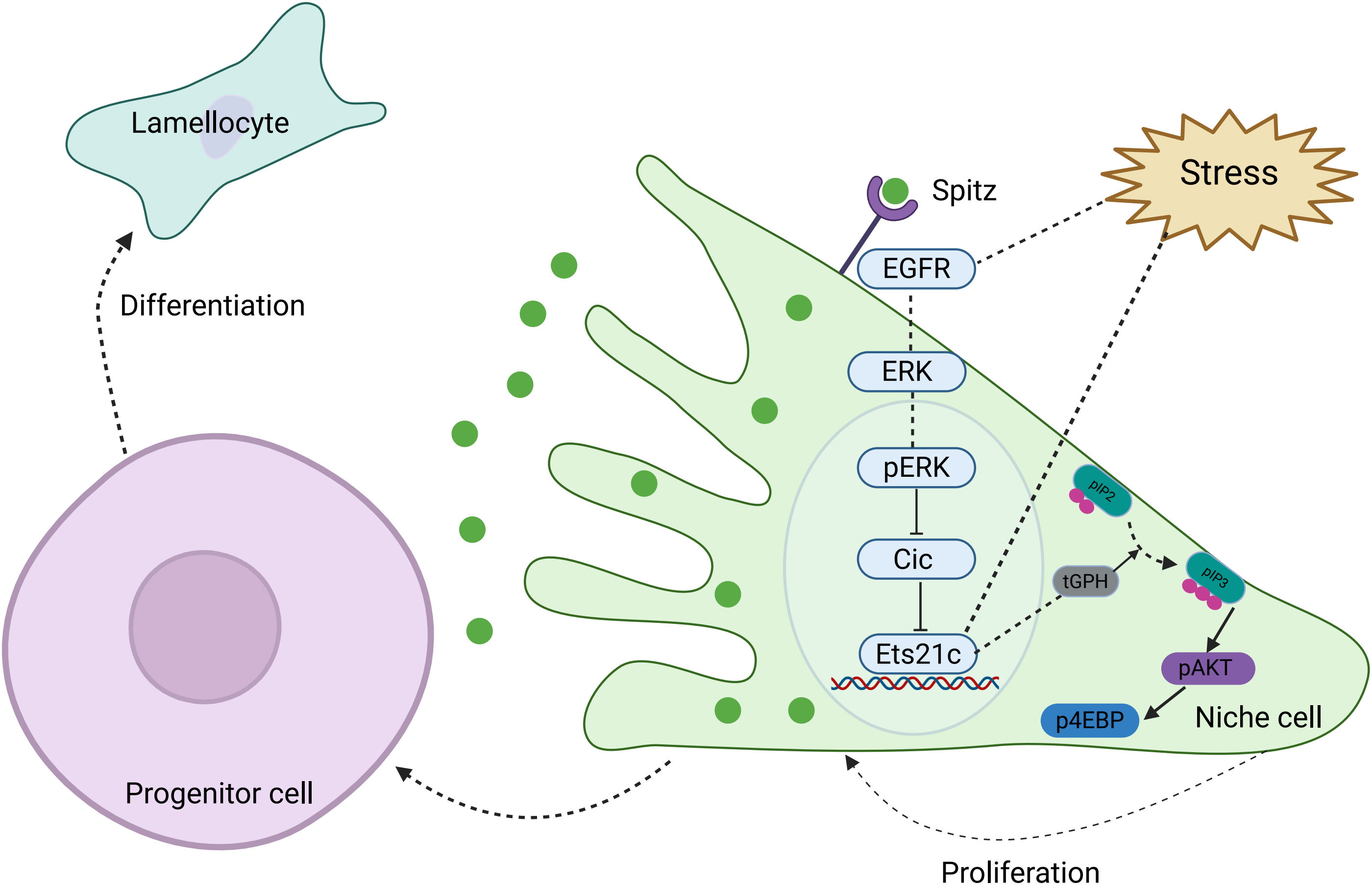
Ets21c regulates hematopoietic niche maintenance during developmental and stress-induced hematopoiesis. A mechanistic model depicting the role of Ets21c in the hematopoietic niche during developmental and under stress induced hematopoiesis. Perturbation of Ets21c expression within the hematopoietic niche during physiological conditions could affect niche maintenance and non-cell autonomous progenitor maintenance. Ets21c expression in the niche is kept under check by Cic, a transcriptional repressor of Ets21c and in turn by EGFR signaling. Under infection stress induced hematopoiesis, Ets21c expression is induced and is essential to respond to the infection-induced stress by triggering PSC/ niche cell expansion. The model highlights the role of Ets21c during developmental and infection stress induced hematopoiesis. Created in BioRender. Khadilkar, R. (2026) https://BioRender.com/imguyk5.

## Discussion

In this study, we demonstrate that Ets21c, a member of the E-twenty-six family of transcription factors, is an integral player in regulating blood cell homeostasis. Our findings support a model in which Ets21c promotes cell-autonomous proliferation of niche cells and non-cell-autonomous progenitor differentiation. We further show that depletion of Ets21c results in decreased expression of Interconnected Insulin/IGF and Target of Rapamycin (IIS/TOR) signaling targets in the niche. Consistent with this, we found that Ets21c is dependent on IIS/TOR signaling to promote cell-autonomous proliferation of niche cells, as inhibition of these pathways suppresses niche expansion upon Ets21c overexpression.

The role of Interconnected Insulin/IGF (IIS) and Target of Rapamycin (TOR) signaling pathways in regulating hematopoietic niche homeostasis in the *Drosophila* LG has been well established during development^20^, our results align well with this data where we observe a decrease in niche numbers upon abrogation of IIS/TOR signaling in the niche in Ets21c overexpression background. However, the upstream transcriptional regulators that govern these pathways during development in LG niche have not been well characterized. Here, we show that Ets21c acts upstream of these pathways and regulates niche homeostasis. Previous studies have demonstrated that depletion of Cic, a transcriptional repressor of Ets21c, is accompanied by increased InR mRNA expression^33^. Targeted Dam ID data also show Ets21c occupancy at the InR promoter in the *Drosophila* intestinal stem cells (ISCs)^26^. We therefore hypothesized that Ets21c could be acting as a mediator regulating Insulin and TOR signaling upon Cic depletion in the niche. Our data indicate that Insulin and TOR are indeed activated upon Cic depletion specifically in the niche. Furthermore, our genetic epistasis experiments, where we perturb Insulin and TOR signaling in an Ets21c overexpression background, show a rescue of the niche expansion phenotype, indicating that Ets21c acts upstream of Insulin and TOR signaling. However, the exact targets of Insulin and TOR signaling in regulating niche size remain to be characterized.

In order to investigate the upstream regulators of Cic-Ets21c-Insulin-TOR axis in the niche, we performed genetic perturbation experiments in the niche. Cic was reported to be phosphorylated by pERK; once phosphorylated, Cic is translocated from the nucleus to the cytoplasm and degraded. Cic was reported to act downstream of EGFR signaling and act as a transcriptional repressor of Ets21c in the intestinal stem Cells (ISCs)^33^. Now, the role of EGFR signaling has been established in regulating lamellocyte differentiation in the LG, with its ligand Spitz shown to be released from the hematopoietic niche during wasp infestation-mediated stress^19^. However, the role of EGFR signaling in governing niche size remains unexplored. This study establishes, for the first time, that local activation of EGFR signaling in the niche results in cell-autonomous niche expansion and downstream activation of IIS/TOR targets. We also find that niche expansion is driven by the EGFR ligand Spitz. Depleting Spitz in the niche results in decreased niche size, and overexpression of a secreted form of Spitz locally in the hematopoietic niche results in niche expansion. The EGFR/Ras signaling was earlier reported to control intestinal stem cell proliferation via Cic regulated genes^33^. Our results demonstrate that the EGFR-Capicua axis signals to Ets21c and is conserved in the hematopoietic niche in the LG. In the niche, our data clearly indicate that EGFR-Cic regulates Ets21c, which controls the Insulin and TOR pathways to maintain niche homeostasis during developmental hematopoiesis.

Apart from the cell-autonomous role of Ets21c in the PSC, a striking phenotype is that *ets21c* whole-animal mutants exhibit compromised blood cell differentiation and a smaller niche size. Since this is a whole animal mutant phenotype, multiple signalling pathways could be affected resulting in compromised differentiation which needs to be explored further. Niche-specific depletion of Ets21c also led to a defect in differentiation, whereas surplus Ets21c in the niche appears to promote differentiation broadly, as all three lineages are promoted along with the niche expansion phenotype. Considering that Ets21c is a stress-inducible transcription factor and that its genetic interacting partners as per STRING database (https://string-db.org) such as Capicua (Cic), Kayak(Kay), Matrix Metalloprotease1(Mmp1), Insulin-like peptide8 (Ilp8) are associated with pathways such as EGFR, JNK and IIS that are closely linked to lamellocyte differentiation, we assessed some of these pathways and investigated their role in regulating lamellocyte differentiation. Our genetic epistasis experiments in the niche clearly indicate an essential role for EGFR and TOR mediated non-cell-autonomous lamellocyte differentiation. Since the stem cell microenvironment, or niche, also sends signals to progenitors to maintain them and potentiate differentiation, multiple signaling molecules may act together to trigger an overall increase in progenitor differentiation in niche-specific Ets21c overexpression scenario, mimicking an emergency-induced hematopoietic remodeling response. The RUNX family transcription factor, Lozenge, and Notch signaling are reported to play an essential role in crystal cell specification and differentiation^35,63,64^, while JAK/STAT pathway is predominantly reported for its roles in promoting plasmatocyte differentiation^65^. However, there could be other signaling molecules secreted from the niche regulating other pathways governing plasmatocyte and crystal cell differentiation in the Ets21c overexpression background which needs further investigation. Apart from the niche-specific role, the role of Ets21c specifically within each progenitor population, and the mechanisms by which it regulates progenitor differentiation, also needs further exploration.

Bacterial infection induced stress has previously been reported to break down the permeability barrier formed by occluding junctions at the stem cell niche, thereby resulting in aberrant blood cell differentiation in the LG^22^. The stem cell niche also responds to infection stress by undergoing expansion^21^. Ets21c has been reported to be an early response gene induced upon LPS treatment in the S2 cells of *Drosophila* cultured in vitro^30^. Hence, we sought to dissect the role of Ets21c in the stem cell niche during infection-induced stress and to assess whether the same signaling axis, consisting of Ets21c, that functions during development is operational under these conditions.

Our study shows that infection-induced stress results in expansion of the niche size and an increase in Ets21c expression. This study for the first time shows that Ets21c is essential for promoting niche expansion during infection-induced stress in the *Drosophila* LG. We also find that infection stress causes differential downstream activation of the Insulin and TOR pathways, with lower pAkt levels in the niche upon infection and an upregulation of TOR target, p4EBP post-infection. We assayed for pAkt as a readout of IIS signalling however it is quite likely that other targets of IIS signalling could be differentially regulated upon infection which can be studied further. Infection-induced stress also results in an increased expression of pERK, a downstream target of EGFR signaling. This observation is interesting as it indicates that EGFR is one of the key upstream regulators of this signalling cascade that tunes niche size during development and emergency hematopoiesis. Collectively, we show that EGFR, Cic, Ets21c, and TOR signaling are essential to induce niche expansion under infection-induced stress. We observed that, despite decreased pAKT expression in the niche upon infection, inactivating IIS by depleting InR did not significantly alter niche size upon infection. We speculate that TOR signaling may sustain niche maintenance despite reduced IIS activity in this background during infection induced stress. During infection-induced stress, Ets21c might be activating a transcriptional program that enhances a TOR-mediated response and suppresses IIS; this differential regulation warrants further exploration.

ERG has been reported to play an essential role in the function of adult HSCs and their renewal^60^. ERG is required during definitive hematopoiesis and for maintenance of peripheral platelet numbers^61^. It is also shown to act as an upstream regulator of GATA2 and RUNX1 and is essential for HSC maintenance^66^. Reduced ERG dosage is associated with increased HSPC apoptosis and is important for the survival of leukemic cells^62^. In this study, we show for the first time that ectopic activation of ERG, in the *Drosophila* hematopoietic niche, triggered cell-autonomous niche expansion phenocopying the effects of its *Drosophila* counterpart. This observation raises the possibility that Ets21c and ERG may share conserved functions in regulating hematopoietic niche behavior. However, an interesting direction would be to investigate whether the EGFR-Cic-IIS-TOR regulatory axis identified in this study is also conserved in mammalian bone marrow niche cells and whether it is responsive to external stressors such as infection. It also opens up possible avenues for interrogation in understanding the mechanisms by which the niche could potentially be remodeled in conditions like leukemia. Collectively, our results demonstrate that the EGFR-Cic-Ets21c-IIS and TOR signaling pathways regulate niche homeostasis during developmental and infection stress-induced hematopoiesis. We also show that Ets21c function in the niche regulates non-cell autonomous lamellocyte differentiation via the EGFR and TOR signaling pathways.

## Materials and methods

All the materials and methods have been described in the Supplementary information.

## Author contributions

Conceptualization: R.J.K.; Data curation: R.J.K., M.K.; Formal analysis: M.K., S.C.; Funding acquisition: R.J.K.; Investigation: M.K., S.C.; Methodology: M.K., S.C.; Project administration: R.J.K.; Resources: R.J.K.; Supervision: R.J.K.; Validation: M.K.; Visualization: R.J.K.; Writing – original draft: M.K., R.J.K.; Writing – review & editing: M.K., R.J.K.

## Supporting information

Supplementary Information (SI) with SI figures

## Acknowledgements

We would like to thank the Digital Imaging Facility (DIF) and the Common Instrument Facility (CIF) at ACTREC for all the support. We are grateful to the Bloomington Drosophila Stock Centre, Developmental Studies Hybridoma Bank and the fly community for all the fly stocks and antibodies. We would also like to especially thank Dr. Mirka Uhlirova, Dr. Bruce Edgar, Dr. Lolitika Mandal, Dr. Pradip Sinha, Dr. Mohit Prasad, Dr. Manish Jaiswal, Dr. Gaurav Das and Dr. Maithreyi Narasimha for sharing various fly lines and reagents. We are grateful to all the members of the stem cell and Tissue homeostasis Lab especially Maitreyee Vartak, Sakshi Priya, Namrata and Dr. Mirka Uhlirova for all the inputs and discussions.

## Data Availability Statement

All the necessary data can be found within the article and its supplementary information.

## AI declaration statement

AI tools specifically Gemini and Grammarly were used for refining the grammar in the manuscript.

## References

(1) Swann, J. W.; Olson, O. C.; Passegué, E. Made to Order: Emergency Myelopoiesis and Demand-Adapted Innate Immune Cell Production. Nat. Rev. Immunol. 2024, 24 (8), 596–613. 10.1038/s41577-024-00998-7

(2) Orkin, S. H.; Zon, L. I. Hematopoiesis: An Evolving Paradigm for Stem Cell Biology. Cell 2008, 132 (4), 631–644. 10.1016/j.cell.2008.01.025

(3) Pinho, S.; Frenette, P. S. Haematopoietic Stem Cell Activity and Interactions with the Niche. Nat. Rev. Mol. Cell Biol. 2019, 20 (5), 303–320. 10.1038/s41580-019-0103-9

(4) Carpenter, R. S.; Maryanovich, M. Systemic and Local Regulation of Hematopoietic Homeostasis in Health and Disease. *Nat*. Cardiovasc. Res. 2024, 3 (6), 651–665. 10.1038/s44161-024-00482-4

(5) Heo, H.-R.; Chen, L.; An, B.; Kim, K.-S.; Ji, J.; Hong, S.-H. Hormonal Regulation of Hematopoietic Stem Cells and Their Niche: A Focus on Estrogen. Int. J. Stem Cells 2015, 8 (1), 18–23. 10.15283/ijsc.2015.8.1.18

(6) Baldridge, M. T.; King, K. Y.; Goodell, M. A. Inflammatory Signals Regulate Hematopoietic Stem Cells. Trends Immunol. 2011, 32 (2), 57–65. 10.1016/j.it.2010.12.003

(7) Oburoglu, L.; Tardito, S.; Fritz, V.; de Barros, S. C.; Merida, P.; Craveiro, M.; Mamede, J.; Cretenet, G.; Mongellaz, C.; An, X.; Klysz, D.; Touhami, J.; Boyer-Clavel, M.; Battini, J.-L.; Dardalhon, V.; Zimmermann, V. S.; Mohandas, N.; Gottlieb, E.; Sitbon, M.; Kinet, S.; Taylor, N. Glucose and Glutamine Metabolism Regulate Human Hematopoietic Stem Cell Lineage Specification. Cell Stem Cell 2014, 15 (2), 169–184. 10.1016/j.stem.2014.06.002

(8) Decotto, E.; Spradling, A. C. The Drosophila Ovarian and Testis Stem Cell Niches: Similar Somatic Stem Cells and Signals. Dev. Cell 2005, 9 (4), 501–510. 10.1016/j.devcel.2005.08.012

(9) Banerjee, U.; Girard, J. R.; Goins, L. M.; Spratford, C. M. *Drosophila* as a Genetic Model for Hematopoiesis. Genetics 2019, 211 (2), 367–417. 10.1534/genetics.118.300223

(10) Crozatier, M.; Meister, M. Drosophila Haematopoiesis. Cell. Microbiol. 2007, 9 (5), 1117–1126. 10.1111/j.1462-5822.2007.00930.x

(11) Tepass, U.; Fessler, L. I.; Aziz, A.; Hartenstein, V. Embryonic Origin of Hemocytes and Their Relationship to Cell Death in *Drosophila*. Development 1994, 120 (7), 1829–1837. 10.1242/dev.120.7.1829

(12) Jung, S.-H.; Evans, C. J.; Uemura, C.; Banerjee, U. The *Drosophila* Lymph Gland as a Developmental Model of Hematopoiesis. Development 2005, 132 (11), 2521–2533. 10.1242/dev.01837

(13) Cho, B.; Yoon, S.-H.; Lee, D.; Koranteng, F.; Tattikota, S. G.; Cha, N.; Shin, M.; Do, H.; Hu, Y.; Oh, S. Y.; Lee, D.; Vipin Menon, A.; Moon, S. J.; Perrimon, N.; Nam, J.-W.; Shim, J. Single-Cell Transcriptome Maps of Myeloid Blood Cell Lineages in Drosophila. Nat. Commun. 2020, 11 (1), 4483. 10.1038/s41467-020-18135-y

(14) Jung, S.-H.; Evans, C. J.; Uemura, C.; Banerjee, U. The *Drosophila* Lymph Gland as a Developmental Model of Hematopoiesis. Development 2005, 132 (11), 2521–2533. 10.1242/dev.01837

(15) Mandal, L.; Martinez-Agosto, J. A.; Evans, C. J.; Hartenstein, V.; Banerjee, U. A Hedgehog- and Antennapedia-Dependent Niche Maintains Drosophila Haematopoietic Precursors. Nature 2007, 446 (7133), 320–324. 10.1038/nature05585

(16) Lemaitre, B.; Hoffmann, J. The Host Defense of *Drosophila Melanogaster*. Annu. Rev. Immunol. 2007, 25 (1), 697–743. 10.1146/annurev.immunol.25.022106.141615

(17) Krzemien, J.; Oyallon, J.; Crozatier, M.; Vincent, A. Hematopoietic Progenitors and Hemocyte Lineages in the Drosophila Lymph Gland. Dev. Biol. 2010, 346 (2), 310–319. 10.1016/j.ydbio.2010.08.003

(18) Pennetier, D.; Oyallon, J.; Morin-Poulard, I.; Dejean, S.; Vincent, A.; Crozatier, M. Size Control of the *Drosophila* Hematopoietic Niche by Bone Morphogenetic Protein Signaling Reveals Parallels with Mammals. Proc. Natl. Acad. Sci. 2012, 109 (9), 3389–3394. 10.1073/pnas.1109407109

(19) Sinenko, S. A.; Shim, J.; Banerjee, U. Oxidative Stress in the Haematopoietic Niche Regulates the Cellular Immune Response in Drosophila. EMBO Rep. 2012, 13 (1), 83–89. 10.1038/embor.2011.223

(20) Benmimoun, B.; Polesello, C.; Waltzer, L.; Haenlin, M. Dual Role for Insulin/TOR Signaling in the Control of Hematopoietic Progenitor Maintenance in *Drosophila*. Development 2012, 139 (10), 1713–1717. 10.1242/dev.080259

(21) Ramesh, P.; Dey, N. S.; Kanwal, A.; Mandal, S.; Mandal, L. Relish Plays a Dynamic Role in the Niche to Modulate Drosophila Blood Progenitor Homeostasis in Development and Infection. eLife 2021, 10, e67158. 10.7554/eLife.67158

(22) Khadilkar, R. J.; Vogl, W.; Goodwin, K.; Tanentzapf, G. Modulation of Occluding Junctions Alters the Hematopoietic Niche to Trigger Immune Activation. eLife 2017, 6, e28081. 10.7554/eLife.28081

(23) Louradour, I.; Sharma, A.; Morin-Poulard, I.; Letourneau, M.; Vincent, A.; Crozatier, M.; Vanzo, N. Reactive Oxygen Species-Dependent Toll/NF-κB Activation in the Drosophila Hematopoietic Niche Confers Resistance to Wasp Parasitism. eLife 2017, 6, e25496. 10.7554/eLife.25496

(24) Kaur, H.; Sharma, S. K.; Mandal, S.; Mandal, L. Lar Maintains the Homeostasis of the Hematopoietic Organ in *Drosophila* by Regulating Insulin Signaling in the Niche. Development 2019, 146 (24), dev178202. 10.1242/dev.178202

(25) Tokusumi, T.; Tokusumi, Y.; Hopkins, D. W.; Schulz, R. A. Bag of Marbles Controls the Size and Organization of the *Drosophila* Hematopoietic Niche through Interactions with the Insulin-like Growth Factor Pathway and Retinoblastoma-Family Protein. Development 2015, dev.121798. 10.1242/dev.121798

(26) Mundorf, J.; Donohoe, C. D.; McClure, C. D.; Southall, T. D.; Uhlirova, M. Ets21c Governs Tissue Renewal, Stress Tolerance, and Aging in the Drosophila Intestine. Cell Rep. 2019, 27 (10), 3019–3033.e5. 10.1016/j.celrep.2019.05.025

(27) Toggweiler, J.; Willecke, M.; Basler, K. The Transcription Factor Ets21C Drives Tumor Growth by Cooperating with AP-1. Sci. Rep. 2016, 6 (1), 34725. 10.1038/srep34725

(28) Worley, M. I.; Everetts, N. J.; Yasutomi, R.; Chang, R. J.; Saretha, S.; Yosef, N.; Hariharan, I. K. Ets21C Sustains a Pro-Regenerative Transcriptional Program in Blastema Cells of Drosophila Imaginal Discs. Curr. Biol. 2022, 32 (15), 3350–3364.e6. 10.1016/j.cub.2022.06.040

(29) Külshammer, E.; Mundorf, J.; Kilinc, M.; Frommolt, P.; Wagle, P.; Uhlirova, M. Interplay among Transcription Factors Ets21c, Fos and Ftz-F1 Drives JNK-Mediated Tumor Malignancy. *Dis. Model. Mech.* 2015, dmm.020719. 10.1242/dmm.020719

(30) Boutros, M.; Agaisse, H.; Perrimon, N. Sequential Activation of Signaling Pathways during Innate Immune Responses in Drosophila. Dev. Cell 2002, 3 (5), 711–722. 10.1016/S1534-5807(02)00325-8

(31) Hsu, T.; Schulz, R. A. Sequence and Functional Properties of Ets Genes in the Model Organism Drosophila. Oncogene 2000, 19 (55), 6409–6416. 10.1038/sj.onc.1204033

(32) Hasan, S. K.; Patkar, N. V.; Rajamanickam, D.; Gokarn, A.; Lucena-Araujo, A. R.; Tembhare, P.; Bagal, B.; Kadam Amare, P.; Jain, H.; Gujral, S.; Sengar, M.; Subramanian, P. G.; Khattry, N. Over Expression of Brain and Acute Leukemia, Cytoplasmic and ETS-related Gene Is Associated with Poor Outcome in Acute Myeloid Leukemia. Hematol. Oncol. 2020, 38 (5), 808–816. 10.1002/hon.2800

(33) Jin, Y.; Ha, N.; Forés, M.; Xiang, J.; Gläßer, C.; Maldera, J.; Jiménez, G.; Edgar, B. A. EGFR/Ras Signaling Controls Drosophila Intestinal Stem Cell Proliferation via Capicua-Regulated Genes. PLOS Genet. 2015, 11 (12), e1005634. 10.1371/journal.pgen.1005634

(34) Rehorn, K.-P.; Thelen, H.; Michelson, A. M.; Reuter, R. A Molecular Aspect of Hematopoiesis and Endoderm Development Common to Vertebrates and *Drosophila*. Development 1996, 122 (12), 4023–4031. 10.1242/dev.122.12.4023

(35) Lebestky, T.; Chang, T.; Hartenstein, V.; Banerjee, U. Specification of *Drosophila* Hematopoietic Lineage by Conserved Transcription Factors. Science 2000, 288 (5463), 146–149. 10.1126/science.288.5463.146

(36) Waltzer, L.; Gobert, V.; Osman, D.; Haenlin, M. Transcription Factor Interplay during Drosophila Haematopoiesis. Int. J. Dev. Biol. 2010, 54 (6–7), 1107–1115. 10.1387/ijdb.093054lw

(37) Ferjoux, G.; Augé, B.; Boyer, K.; Haenlin, M.; Waltzer, L. A GATA/RUNX Cis-Regulatory Module Couples Drosophila Blood Cell Commitment and Differentiation into Crystal Cells. Dev. Biol. 2007, 305 (2), 726–734. 10.1016/j.ydbio.2007.03.010

(38) Crozatier, M.; Ubeda, J.-M.; Vincent, A.; Meister, M. Cellular Immune Response to Parasitization in Drosophila Requires the EBF Orthologue Collier. PLoS Biol. 2004, 2 (8), e196. 10.1371/journal.pbio.0020196

(39) Benmimoun, B.; Polesello, C.; Haenlin, M.; Waltzer, L. The EBF Transcription Factor Collier Directly Promotes *Drosophila* Blood Cell Progenitor Maintenance Independently of the Niche. Proc. Natl. Acad. Sci. 2015, 112 (29), 9052–9057. 10.1073/pnas.1423967112

(40) Tokusumi, Y.; Tokusumi, T.; Stoller-Conrad, J.; Schulz, R. A. Serpent, Suppressor of Hairless and U-Shaped Are Crucial Regulators of *Hedgehog* Niche Expression and Prohemocyte Maintenance during *Drosophila* Larval Hematopoiesis. Development 2010, 137 (21), 3561–3568. 10.1242/dev.053728

(41) Tokusumi, Y.; Tokusumi, T.; Shoue, D. A.; Schulz, R. A. Gene Regulatory Networks Controlling Hematopoietic Progenitor Niche Cell Production and Differentiation in the Drosophila Lymph Gland. PLoS ONE 2012, 7 (7), e41604. 10.1371/journal.pone.0041604

(42) Blanco, E.; Ruiz-Romero, M.; Beltran, S.; Bosch, M.; Punset, A.; Serras, F.; Corominas, M. Gene Expression Following Induction of Regeneration in Drosophila Wing Imaginal Discs. Expression Profile of Regenerating Wing Discs. BMC Dev. Biol. 2010, 10 (1), 94. 10.1186/1471-213X-10-94

(43) Broderick, N. A.; Buchon, N.; Lemaitre, B. Microbiota-Induced Changes in Drosophila Melanogaster Host Gene Expression and Gut Morphology. mBio 2014, 5 (3), e01117–14. 10.1128/mBio.01117-14

(44) Chen, T.; Bunting, M.; Karim, F. D.; Thummel, C. S. Isolation and Characterization of Five Drosophila Genes That Encode an Ets-Related DNA Binding Domain. Dev. Biol. 1992, 151 (1), 176–191. 10.1016/0012-1606(92)90225-6

(45) Zielke, N.; Korzelius, J.; van Straaten, M.; Bender, K.; Schuhknecht, G. F. P.; Dutta, D.; Xiang, J.; Edgar, B. A. Fly-FUCCI: A Versatile Tool for Studying Cell Proliferation in Complex Tissues. Cell Rep. 2014, 7 (2), 588–598. 10.1016/j.celrep.2014.03.020

(46) Kharrat, B.; Gábor, E.; Virág, N.; Sinka, R.; Jankovics, F.; Kristó, I.; Vilmos, P.; Csordás, G.; Honti, V. Dual Role for Headcase in Hemocyte Progenitor Fate Determination in Drosophila Melanogaster. PLOS Genet. 2024, 20 (10), e1011448. 10.1371/journal.pgen.1011448

(47) Britton, J. S.; Lockwood, W. K.; Li, L.; Cohen, S. M.; Edgar, B. A. Drosophila’s Insulin/PI3-Kinase Pathway Coordinates Cellular Metabolism with Nutritional Conditions. Dev. Cell 2002, 2 (2), 239–249. 10.1016/S1534-5807(02)00117-X

(48) Sarbassov, D. D.; Guertin, D. A.; Ali, S. M.; Sabatini, D. M. Phosphorylation and Regulation of Akt/PKB by the Rictor-mTOR Complex. Science 2005, 307 (5712), 1098–1101. 10.1126/science.1106148

(49) Dos D. Sarbassov; Ali, S. M.; Kim, D.-H.; Guertin, D. A.; Latek, R. R.; Erdjument-Bromage, H.; Tempst, P.; Sabatini, D. M. Rictor, a Novel Binding Partner of mTOR, Defines a Rapamycin-Insensitive and Raptor-Independent Pathway That Regulates the Cytoskeleton. Curr. Biol. 2004, 14 (14), 1296–1302. 10.1016/j.cub.2004.06.054

(50) Roch, F.; Jiménez, G.; Casanova, J. EGFR Signalling Inhibits Capicua-Dependent Repression during Specification of *Drosophila* Wing Veins. Development 2002, 129 (4), 993–1002. 10.1242/dev.129.4.993

(51) Tseng, A.-S. K.; Tapon, N.; Kanda, H.; Cigizoglu, S.; Edelmann, L.; Pellock, B.; White, K.; Hariharan, I. K. Capicua Regulates Cell Proliferation Downstream of the Receptor Tyrosine Kinase/Ras Signaling Pathway. Curr. Biol. 2007, 17 (8), 728–733. 10.1016/j.cub.2007.03.023

(52) Astigarraga, S.; Grossman, R.; Díaz-Delfín, J.; Caelles, C.; Paroush, Z.; Jiménez, G. A MAPK Docking Site Is Critical for Downregulation of Capicua by Torso and EGFR RTK Signaling. EMBO J. 2007, 26 (3), 668–677. 10.1038/sj.emboj.7601532

(53) Learte, A. R.; Forero, M. G.; Hidalgo, A. Gliatrophic and Gliatropic Roles of PVF/PVR Signaling during Axon Guidance. Glia 2008, 56 (2), 164–176. 10.1002/glia.20601

(54) Jiang, H.; Edgar, B. A. EGFR Signaling Regulates the Proliferation of *Drosophila* Adult Midgut Progenitors. Development 2009, 136 (3), 483–493. 10.1242/dev.026955

(55) Biteau, B.; Jasper, H. EGF Signaling Regulates the Proliferation of Intestinal Stem Cells in *Drosophila*. Development 2011, 138 (6), 1045–1055. 10.1242/dev.056671

(56) Fuwa, T. J.; Kinoshita, T.; Nishida, H.; Nishihara, S. Reduction of T Antigen Causes Loss of Hematopoietic Progenitors in Drosophila through the Inhibition of Filopodial Extensions from the Hematopoietic Niche. Dev. Biol. 2015, 401 (2), 206–219. 10.1016/j.ydbio.2015.03.003

(57) Kiehart, D. P.; Galbraith, C. G.; Edwards, K. A.; Rickoll, W. L.; Montague, R. A. Multiple Forces Contribute to Cell Sheet Morphogenesis for Dorsal Closure in *Drosophila*. J. Cell Biol. 2000, 149 (2), 471–490. 10.1083/jcb.149.2.471

(58) Qiao, F.; Harada, B.; Song, H.; Whitelegge, J.; Courey, A. J.; Bowie, J. U. Mae Inhibits Pointed-P2 Transcriptional Activity by Blocking Its MAPK Docking Site. EMBO J. 2006, 25 (1), 70–79. 10.1038/sj.emboj.7600924

(59) Lau, D. K. W.; Okon, M.; McIntosh, L. P. The PNT Domain from *Drosophila* pointed-P2 Contains a Dynamic N-terminal Helix Preceded by a Disordered Phosphoacceptor Sequence. Protein Sci. 2012, 21 (11), 1716–1725. 10.1002/pro.2151

(60) Ng, A. P.; Loughran, S. J.; Metcalf, D.; Hyland, C. D.; De Graaf, C. A.; Hu, Y.; Smyth, G. K.; Hilton, D. J.; Kile, B. T.; Alexander, W. S. Erg Is Required for Self-Renewal of Hematopoietic Stem Cells during Stress Hematopoiesis in Mice. Blood 2011, 118 (9), 2454–2461. 10.1182/blood-2011-03-344739

(61) Loughran, S. J.; Kruse, E. A.; Hacking, D. F.; De Graaf, C. A.; Hyland, C. D.; Willson, T. A.; Henley, K. J.; Ellis, S.; Voss, A. K.; Metcalf, D.; Hilton, D. J.; Alexander, W. S.; Kile, B. T. The Transcription Factor Erg Is Essential for Definitive Hematopoiesis and the Function of Adult Hematopoietic Stem Cells. Nat. Immunol. 2008, 9 (7), 810–819. 10.1038/ni.1617

(62) Xie, Y.; Koch, M. L.; Zhang, X.; Hamblen, M. J.; Godinho, F. J.; Fujiwara, Y.; Xie, H.; Klusmann, J.-H.; Orkin, S. H.; Li, Z. Reduced *Erg* Dosage Impairs Survival of Hematopoietic Stem and Progenitor Cells. Stem Cells 2017, 35 (7), 1773–1785. 10.1002/stem.2627

(63) Lebestky, T.; Jung, S.-H.; Banerjee, U. A Serrate-Expressing Signaling Center Controls *Drosophila* Hematopoiesis. Genes Dev. 2003, 17 (3), 348–353. 10.1101/gad.1052803

(64) Terriente-Felix, A.; Li, J.; Collins, S.; Mulligan, A.; Reekie, I.; Bernard, F.; Krejci, A.; Bray, S. Notch Cooperates with Lozenge/Runx to Lock Haemocytes into a Differentiation Programme. Development 2013, 140 (4), 926–937. 10.1242/dev.086785

(65) Minakhina, S.; Tan, W.; Steward, R. JAK/STAT and the GATA Factor Pannier Control Hemocyte Maturation and Differentiation in Drosophila. Dev. Biol. 2011, 352 (2), 308–316. 10.1016/j.ydbio.2011.01.035

(66) Taoudi, S.; Bee, T.; Hilton, A.; Knezevic, K.; Scott, J.; Willson, T. A.; Collin, C.; Thomas, T.; Voss, A. K.; Kile, B. T.; Alexander, W. S.; Pimanda, J. E.; Hilton, D. J. ERG Dependence Distinguishes Developmental Control of Hematopoietic Stem Cell Maintenance from Hematopoietic Specification. Genes Dev. 2011, 25 (3), 251–262. 10.1101/gad.2009211

