## Supplementary Information (SI) with SI figures for "EGFR-Ets21c signalling safeguards hematopoietic niche homeostasis under physiological and stress conditions"

#### Materials and Methods:

##### *Drosophila* husbandry and strains:

All the fly stocks and crosses used in this study were maintained at 25℃ and grown in standard cornmeal medium with 12:12 hours light/dark cycles unless otherwise indicated. Tissue specific Gal4 promoter lines were used to drive the expression of UAS responder genes. The respective Gal4 parents used for conducting experiments were crossed with *Canton S* (CS) as the wild type control. The following Gal4 driver lines were used in this study: *HHLT-Gal4GFP* on Chr.II, *collier-Gal4* driving *UAS-mCD8GFP* on Chr.II *(*gift from Dr. Lucas Waltzer, Toulouse,France)*; dome-Gal4GFP* on X*, hmlΔGal4GFP* on Chr.II (gift from Dr.Lucas Waltzer, Université Clermont Auvergne, France) *antp-Gal4, UAS-mCD8RFP/MKRS* on Chr.III, *antp-Gal4/TM3Ser* on Chr.III ( Gift from Dr. Lolitika Mondal, IISER Mohali, India),*Ser9.6-Gal4* driving UAS-GFP on Chr.II (Gift from Dr.Utpal Banerjee, UCLA). The following UAS lines were used in this study: *UAS-ets21cmyc/CyO* on Chr.II, *UAS-ets21cRNAi/CyO* on Chr.II (gifted by Dr. Mirka Uhlirova, CECAD, Germany Mundorf et al.,2019),*UAS-InRRNAi* (RRID:BDSC_31037),*UAS-raptorRNAi* on Chr.III (RRID:BDSC_34814), *UAS-cic-RNAi* on Chr.III, *UAS-cic-HA* on Chr.III, *UAS-λtop on X, UAS-EGFR RNAi* on Chr.II (Gift from Dr.Bruce Edgar, Huntsman Cancer Institute, University of Utah), *UAS-pvrλ* on Chr.III (RRID:BDSC_58428), *UAS-GMA* on Chr. III (RRID:BDSC_31776), *UAS-spitz RNAi* (RRID:BDSC_34645), *UAS-spitz* (RRID:BDSC_58436), *UAS- Fuuci* on Chr.III (RRID:BDSC_55122 ), *UAS-ERG* on Chr.III (Gift from Dr. Pradip Sinha, IIT Kanpur)*, tGPH* Reporter (RRID:BDSC_8164) along with $ets21c^{\Delta 10}/ets21c^{\Delta 10}$ mutant (gifted by Dr.Mirka Uhlirova, CECAD, Germany; Mundorf et al., 2019).

##### Genetic crosses and genotype description table:

| GENOTYPE | DESCRIPTION |
| --- | --- |
| wt | Wild type (Canton S was used as the wildtype) |
| $ets21c^{\Delta 10}/ets21c^{\Delta 10}$ | *ets21c* loss of function mutant |
| *antpGal4RFP x wt* | *antpGal4* driven RFP expression in the PSC/niche in the wild-type background. |
| *antpGal4RFP x UAS-ets21cRNAi* | Ets21c knockdown in the PSC/niche driven by *antp-Gal4* and labelled with RFP. |
| *antpGal4RFP x UAS-ets21c-myc* | Ets21c overexpression in the PSC/Niche |

| | |
|---|---|
| | driven by *antpGal4* and labelled with RFP |
| *antpGal4RFP x* tGPH | *tGPH* reporter expression in the *antp-Gal4, UAS-mCD8RFP* wild type genetic background |
| *antpGal4RFP x* UAS-ets21cRNAi; tGPH | *tGPH* reporter expression in the *antp-Gal4* mediated Ets21c knockdown genetic background |
| *antpGal4RFP x* UAS-ets21c-myc; tGPH | *tGPH* reporter expression in the *antp-Gal4* mediated Ets21c overexpression genetic background |
| *antpGal4RFP x UAS-InRRNAi* | InR knockdown in the niche driven by *antpGal4* and labelled with RFP. |
| *antpGal4RFP x UAS-RaptorRNAi* | Raptor knockdown in the PSC/niche driven by *antpGal4* and labelled with RFP. |
| *antpGal4RFP x UAS-ets21c-myc; UAS-InRRNAi* | Niche -specific InR depletion in Ets21c overexpression genetic background driven by *antp-Gal4* and labelled by RFP |
| *antpGal4RFP x UAS-ets21c-myc; UAS-RaptorRNAi* | Niche -specific Raptor depletion in Ets21c overexpression genetic background driven by *antp-Gal4* and labelled by RFP |
| *antpGal4RFP x UAS-cicRNAi* | Cic knockdown in the PSC/Niche driven by *antpGal4* and labelled with RFP |
| *antpGal4RFP x UAS-cic* | Cic overexpression in the PSC/Niche driven by *antpGal4* and labelled with RFP |
| *antpGal4RFP x UAS-cicRNAi; UAS-ets21cRNAi* | Niche -specific Ets21c depletion in Cic knockdown genetic background driven by *antp-Gal4* and labelled by RFP |
| *antpGal4RFP x UAS-pvrλ* | Expression of constitutively active form of Pvr in the PSC/Niche driven by *antpGal4* and labelled with RFP |
| *antpGal4RFP x UAS-λtop* | Expression of constitutively active form of EGFR in the PSC/niche driven by *antpGal4* and labelled with RFP |

| | |
|---|---|
| *antpGal4RFP x UAS-egfrRNAi* | EGFR depletion in the PSC/Niche driven by *antpGal4* and labelled with RFP |
| *antpGal4RFP x UAS-λtop; UASets21c-RNAi* | Niche -specific Ets21c depletion in EGFR overexpression genetic background driven by *antp-Gal4* and labelled by RFP |
| *antpGal4RFP x UAS-GMA* | GMA reporter expressed in the PSC/Niche driven by *antpGal4* in the wild type genetic background |
| *antpGal4RFP x UAS-ets21c-myc; UAS-GMA* | GMA reporter expressed in the PSC/Niche driven by *antpGal4* in the genetic background of Ets21c overexpression |
| *antpGal4RFP x UAS-spitzRNAi* | Spitz knockdown in the niche driven by *antpGal4* and labelled with RFP |
| *antpGal4RFP x UAS-spitz* | Spitz overexpression in the niche driven by *antpGal4* and labelled with RFP |
| *antpGal4RFP x UAS-ets21c-myc, UAS-spitz RNAi* | Niche-specific Spitz knockdown in Ets21c overexpression genetic background driven by *antp-Gal4* and labelled with RFP |
| *HHLT-Gal4GFP x wt* | *HHLTGal4* driven GFP expression in the whole LG in the wildtype background |
| *HHLT-Gal4GFP x UAS-ets21cRNAi* | Ets21c knockdown in the whole LG driven by *HHLTGal4* and labelled with GFP |
| *HHLT-Gal4GFP x UAS-ets21c-myc* | Ets21c overexpression in the whole LG driven by *HHLTGal4* and labelled with GFP |
| *collier-Gal4GFP x wt* | *Collier-Gal4* driven GFP expression in the PSC/Niche in the wild type background |
| *collier-Gal4GFP x UAS-ets21cRNAi* | *Collier-Gal4* driven Ets21c knockdown in the niche labelled with GFP |
| *collier-Gal4GFP x UAS-ets21cmyc* | *Collier-Gal4* driven Ets21c overexpression in the niche labelled with GFP |
| *ser9.6-Gal4GFPx wt* | *Serrate9.6-Gal4* driven GFP expression in the niche in the wildtype background |
| *ser9.6-Gal4GFP x UAS-ets21cRNAi* | *Serrate9.6-Gal4* driven Ets21c knockdown in the niche labelled with GFP |

| | |
|---|---|
| *ser9.6-Gal4GFPx UAS-ets21c-myc* | *Serrate9.6-Gal4* driven Ets21c expression in the niche labelled with GFP |
| *antp-Gal4 x UAS-FUCCI* | FUCCI construct driven by *antpGal4* in the niche to analyse various stages of cell cycle |
| *antp-Gal4 x UAS-FUCCI; UAS-ets21c-myc* | FUCCI construct driven by *antpGal4* in the niche to analyse various stages of cell cycle in the Ets21c overexpression background |
| *collier-Gal4GFP x UAS-ERG* | *CollierGal4* driven ERG expression in the niche labelled with GFP |

#### Antibodies:

Antibodies used were mouse-raised anti-Antp (1:25, 8C11- DSHB; RRID: AB_528083), mouse-raised anti-P1 (1:100, kind gift from Dr. Istvan Ando), mouse-raised anti-Hindsight (1:25, 1G9 – DSHB; RRID: AB_528278), mouse-raised anti-Myospheroid (1:25, 6G11- DSHB; RRID: AB_528310), rabbit-raised anti H3P (1:200, Cat. No.: 06-570, EMD Millipore Corp.), mouse-raised anti-Spitz (1:25, anti-spitz, DSHB, RRID: AB_528474), rabbit-raised anti-pAkt (1:100, 4060-S Cell Signalling Technologies, RRID: AB_2315049), rabbit-raised anti-p4EBP (1:100, 236B4 Cell Signalling Technologies, RRID: AB_560835), rabbit-raised anti-pERK (1:100,4370-S Cell Signalling Technologies, RRID: AB_2315112), rabbit-raised anti-Ets21c Antibody (1:100, CSB-PA326915XA01DLU, Custom made from Cusabio, USA) for immunofluorescence based assays. Normal Goat Serum (HIMEDIA, RM10701) was used as the blocking agent for immunofluorescence experiments. The secondary antibodies used were: Alexa-Fluor 568 and 488 conjugated secondary antibodies – Goat-raised anti-mouse 568 (1:400, Invitrogen, RRID: AB_144696), Goat-raised anti-mouse 488 (1:400, Invitrogen, RRID: AB_2534069), Goat-raised anti-rabbit 488 (1:400, Invitrogen, RRID: AB_10563566) and Goat raised anti-Rabbit 633 (1:400, Invitrogen, RRID: AB_2535731)**.**

#### Infection assay:

*P. rettgeri* (Gift from Dr. Imroze Khan, Ashoka University) was grown at 37℃ in 100 ml Luria broth (HIMEDIA) overnight to reach an optical density of $OD_{600}$ = 0.95 (measured at 600 nm using Shimadzu UV-2600i). About 26 ml of the culture was then centrifuged at 5000 rpm for 5 minutes at 4℃, the supernatant was removed and the pellet was dissolved in 1 ml of 5% sucrose solution to adjust the optical density $OD_{600}$ = 25. The experimental second instar larvae were starved for 2 hours. A filter paper disc (Whatmann -10) was cut out in the measurements of the vial containing solidified cornmeal media onto which around 80 µL of the culture dissolved in 5% sucrose or 5% sucrose alone (vehicle control) was added. The starved larvae were transferred onto the filter discs in the vials for infection and the controls were transferred to filter discs with 5% sucrose solution alone (Protocol adapted and is a modified version of Prakash et al., 2024[1]). The infection was carried out for 16 hours after which the LGs from these larvae were dissected and immunofluorescence was carried out for further assessments.

#### Lymph Gland dissection, immunohistochemistry and mounting:

Larval lymph glands were isolated from wandering third instar larvae. The lymph glands were dissected in 1x PBS (Phosphate-Buffered Saline), after which the tissues were fixed in 4% Paraformaldehyde for 20 minutes this was followed by 3 washes of 5 minutes each with 0.3% PBST (1x PBS + 0.3% Triton X-100). Blocking was carried out using 20X NGS (Normal Goat Serum) for 20 minutes and the tissues were subjected to appropriate primary antibody staining with specific dilutions overnight at 4℃. After the overnight primary antibody staining the tissues were washed gently with 0.3% PBST thrice for 5 minutes each, blocked for 20 minutes with 20x NGS and incubated with the appropriate Alexa-Fluor conjugated secondary antibodies for 2 hours at room temperature, this is followed by three washes with 0.3% PBST for 5 minutes each and the samples were further mounted using Vectashield Antifade mounting medium containing DAPI (Vector Laboratories, RRID: AB_2336790).

#### Image Acquisition and Analysis of various LG parameters:

All the images were acquired using Zeiss LSM 780, Zeiss LSM 980, Nikon AX or Leica SP8 and quantified using Image J. The acquired images were used for quantitation - for hematopoietic parameters and for analysis of other parameters like mean fluorescence intensity etc. The raw images were processed further and converted into .tiff file format (in RGB mode). These were further processed to keep either single or merge channels as per the requirement using ImageJ. Adobe photoshop (Creative cloud version) was used to assemble the images and generate figure panels on photoshop canvas (RGB mode). The final figure panels were saved in photoshop in .tiff format with a resolution of 600 dpi and LZW compression.

#### PSC and pH3 Cell counting:

The Antp positive niche cells per LG lobe were counted using the ‘Multi-point’ tool on ImageJ; this was further quantified and represented graphically. pH3 positive niche cells within the niche labeled with RFP were counted exclusively by using the ‘Multi-point’ tool to quantify the number of pH3 positive niche cells per LG lobe.

#### LG differentiation analysis:

The plasmatocyte (P1) differentiation index was calculated by dividing the P1 positive percentile area with total LG area quantified using ImageJ and then plotted graphically. Crystal cell number was calculated by counting the number of Hindsight (Hnt) positive crystal cells per LG lobe. The crystal cell differentiation index per LG lobe was calculated by counting the number of Hnt positive crystal cells and dividing it by the total number of DAPI positive cells per LG lobe. Percentage of lamellocyte positive LGs were assessed by dividing the number of LGs positive for Mys staining showing presence of lamellocytes and dividing it by the total number of lymph glands assessed per genotype.

#### Primary LG lobe area measurements:

Whole mount LG samples were imaged using 10x objective on Zeiss LSM 780. The area of the primary lobe was selected using the free hand selection tool on Image J and the area measurements were quantified.

#### PSC/Niche area and Antp positive nuclei quantification:

The Antp-mRFP positive area was selected and measured using the free hand selection tool on Image J and this area was then measured and divided by the total LG area to assess the Antp RFP positive niche area. Antp-RFP positive nuclei were assessed by counting the RFP positive cells stained with DAPI.

#### Quantification of Intensity analysis:

Mean Fluorescence Intensity of pAKT, p4EBP, pERK, Ets21c and Spitz were quantified within the PSC by using the oval selection tool, a circle of fixed area, was used to measure 5 ROIs of equal measurement within the niche and the mean intensities were quantified within these ROIs for the control and test samples in this order. An average of the mean intensities from the 5 ROIs were further calculated and the values were plotted for the control and test samples respectively.

#### Quantification of membrane to cytoplasmic intensity ratio of tGPH:

The line function tool in Image J was used to measure the membranous and cytoplasmic intensity of tGPH by drawing a line on the membrane and within the cytoplasm exclusively of the Antp positive cells to quantitate the mean intensities of membranous and cytoplasmic tGPH, these were then measured respectively and the ratio of the membranous to cytoplasmic mean intensities were further plotted graphically.

#### Quantification of Filopodial length and number:

The filopodial number was assessed specifically for Antp positive cells by counting them using the Multi point tool on Image J. The filopodial length was assessed only in the Antp positive cells by selecting an ROI with RFP positive cells. After all the stacks were merged to Z project, the threshold in the GMA channel was adjusted to optimum, the skeleton plugin from Image J was used to skeletonize this, it was followed for both the test and the control samples. The data analysed was saved and plotted graphically.

**Quantification of Cell cycle parameters using FUCCI:**

Percentage of FUCCI labelled Antp positive niche cells per LG lobe in each phase of the cell cycle was quantified by counting the G1(Green), S(Red), G2-M (Yellow) positive cells per LG lobe and dividing it by the total number of cells per Lobe to calculate the percentage of cells in the G1, S and G2-M phases respectively.

**Statistical Analysis:**

For all the immunofluorescence experiments, to assess hematopoietic parameters at least 10 LGs were analysed per genotype (N=10) with each data point representing one primary LG lobe (n=20). For all the immunofluorescence experiments to assess hematopoietic parameters and signalling targets (pAKT, p4EBP, pERK and Spitz) atleast 10 LGs were analysed per genotype (N=10) with each data point representing one niche (n=20). For tGPH analysis each cell represents one data point and atleast 100 (n>100) cells were considered for analysis in the control and test genotypes. For filopodial length and number quantifications more than 50 PSC/Niche cells were considered for control and test genotype (n>50). All statistical analysis was performed using GraphPad Prism 8.0.1 Software (RRID: SCR_0027 98). For all the experiments conducted the statistical significance was estimated using two-tailed unpaired Student’s t-test with Welch's correction. p-values for the respective experiments are indicated in the graphs. Data are represented as ±SD. No statistical parameters were used to predetermine the sample size, and the experiments were not randomized.

### Supplementary Figure legends:

#### Figure S1: Ets21c loss of function mutants display LG defects

Whole-mount larval LG from $ets21c^{\Delta 10}/ets21c^{\Delta 10}$ mutant (B) as compared to the wild type control (A) with the LG size in $\mu m^2$ quantified for the primary lobe (n=32 for wild type and n=30 for $ets21c^{\Delta 10}/ets21c^{\Delta 10}$) and represented graphically (C). Plasmatocyte differentiation marked by NimRodC1 (P1, magenta) in the $ets21c^{\Delta 10}/ets21c^{\Delta 10}$mutant (E) as compared to the wild type control (D) with plasmatocyte differentiation index per LG lobe quantified and represented graphically (F; n= 22 for wildtype, n= 21 for $ets21c^{\Delta 10}/ets21c^{\Delta 10}$ mutant). Crystal cell differentiation marked by Hindsight (Hnt, magenta) in the $ets21c^{\Delta 10}/ets21c^{\Delta 10}$ mutant (H) as compared to wild type control (G) with crystal cell differentiation index per LG lobe quantified and represented graphically (I; n=28 for wildtype and n=15 for $ets21c^{\Delta 10}/ets21c^{\Delta 10}$). Lamellocyte differentiation marked by Myospheroid (Mys, magenta) in $ets21c^{\Delta 10}/ets21c^{\Delta 10}$ mutant (K) as compared to wildtype control (J) with Percentage of lamellocyte-positive lymph glands quantified and represented graphically (L; N =15 for wildtype and N= 15 for $ets21c^{\Delta 10}/ets21c^{\Delta 10}$ mutant ). Nuclei are labelled with DAPI (Blue). White dotted lines mark the border of the primary LG lobe (J-K). Scale Bar: 40µm (A-B), 20µm (D-E, G-H, J-K). Statistical analysis was performed using Student’s t-test with Welch’s correction. ’n’ represents each LG lobe and ‘N’ represents one LG. Values are displayed as Mean±SD. p-values indicating statistical significance have been mentioned in the respective graphs (C, F, I).

#### Figure S2: Validation of Ets21c knockdown and overexpression constructs using Ets21c-specific antibody

Ets21c expression detected by an Ets21c-specific antibody (magenta) in the whole LG. Ets21c expression (magenta) upon *hhlt*-Gal4 mediated Ets21c knockdown (B-B’) or overexpression (C-C’) as compared to the wild type control (A-A’). Nuclei are labelled with DAPI (Blue). *UAS-GFP* is driven by h*hlt-gal4* in the whole LG. Scale bar: 20µm (A-C’).

#### Figure S3: Ets21c regulates niche cell maintenance and non-cell autonomous lamellocyte differentiation

Niche cells marked by Antp (magenta) upon *collier-Gal4 driven* Ets21c knockdown (B-B’) or Ets21c overexpression (C-C’) as compared to the wild type control (A-A’) with niche cell numbers quantified and represented graphically (D; n= 27 for wildtype and n= 42 for Ets21c knockdown), (E; n=22 for wildtype and n= 32 for Ets21c overexpression). Niche cells marked by Antp (magenta) upon *ser9.6-Gal4* driven Ets21c knockdown (G-G’) or overexpression (H-H’) compared to the wild type control (F-F’) with the niche cell numbers quantified (n=33 for wildtype, n=83 for Ets21c knockdown and n= 69 for Ets21c overexpression) and represented graphically (I). Lamellocyte differentiation marked by Myospheroid (Mys, magenta) upon *collier-Gal4* mediated Ets21c knockdown (K) or overexpression (L) as compared to the wild type control (J) with percentage of lamellocyte-positive LGs quantified (N=15 for wildtype, N= 15 for Ets21c knockdown and N= 15 for Ets21c overexpression) and represented graphically (M). LGs labelled with Mys (magenta) to assess lamellocyte differentiation upon *ser9.6-Gal4* mediated Ets21c knockdown (O) or overexpression (P) as compared to the wild type control (N) with percentage of lamellocyte-positive LGs quantified (N=15 for wildtype, N= 15 for Ets21c knockdown and N= 15 for Ets21c overexpression) and represented graphically (Q). Nuclei are labelled with DAPI (Blue). *UAS-mCD8GFP* (green) driven by *collier-Gal4* (A-C) in the niche. *UAS-GFP* (green) driven by *ser9.6-Gal4* in the niche (F-H). White dotted lines mark the border of the primary LG lobe (A’-C’, F’-H’, J-L, N-P). Scale Bar: 20µm (A-C’, F-H’, J-L, P). Statistical analysis was performed using Student’s t-test with Welch’s correction. ’n’ represents one LG lobe and ‘N’ represents one LG. Values are displayed as Mean±SD. p-values indicating statistical significance have been mentioned in the respective graphs (D, E, I)

**Figure S4: Ets21c accelerates cell cycle by promoting cell cycle progression into S and G2-M phases of cell cycle**

Schematic illustration representing Cell cycle phases along with the information about the Fly-FUCCI construct (A). Created in BioRender. Khadilkar, R. (2026) https://BioRender.com/3w7d9q6. Fly-FUCCI construct is driven in the niche by *antp-Gal4* to evaluate cell cycle stages in the niche. Cells in the G1 phase (Green), S phase (Red), G2-M (Yellow) upon *antp-Gal4*-mediated Ets21c overexpression (C-C’) as compared to the wild type control (B-B’). Percentage of FUCCI labelled niche cells per LG lobe are quantified (n= 26 for wildtype and n= 26 for Ets21c overexpression) and represented graphically (D). Nuclei are labelled with DAPI (Blue). Scale Bar: 10µm (B-C’). Statistical analysis was performed using Student’s t-test with Welch’s correction. ’n’ represents one LG lobe. Values are displayed as Mean±SD. p-values indicating statistical significance have been mentioned in the respective graph (D)

**Figure S5: Ets21c is dependent on IIS/mTOR signalling for niche maintenance**

LGs stained with pAKT antibody (green) upon *antp-Gal4, UAS-mCD8RFP* mediated Ets21c overexpression (B-B’) as compared to the wild type control (A-A’) with mean fluorescence intensity of pAKT expression in the niche quantified (n=21 for wildtype and n=15 for Ets21c overexpression) and represented graphically (C). pAKT expression (Grayscale) upon *antp-Gal4, UAS-mCD8RFP* mediated InR knockdown (D-D’), Ets21c overexpression (E-E’) or upon InR knockdown in the Ets21c overexpression genetic background (F-F’) with the mean fluorescence intensity for pAKT quantified (n=21 for InR knockdown, n= 26 for Ets21c overexpression, n= 25 for InR knockdown in the Ets21c overexpression genetic background) in the niche and represented graphically (G). LGs stained with p4EBP (green) upon *antp-Gal4, UAS-mCD8RFP* mediated InR knockdown

(H-H’), Ets21c overexpression (I-I’) or upon Ets21c overexpression in the InR knockdown background (J-J’) with mean fluorescence intensity of p4EBP quantified (n= 20 for InR knockdown, n=30 for Ets21c overexpression and n=20 for InR knockdown in the Ets21c overexpression genetic background) in the niche and represented graphically (K). p4EBP expression (green) upon *antp-Gal4, UAS-mCD8RFP* mediated Raptor knockdown (L-L’), Ets21c overexpression (M-M’) or upon Raptor knockdown in the Ets21c overexpression genetic background (N-N’) with the p4EBP mean fluorescence intensity quantified (n= 21 for wildtype, n= 24 for overexpression and n=20 for Raptor knockdown in the Ets21c overexpression genetic background) and represented graphically (O). Nuclei are labelled with DAPI (Blue). *UAS-mCD8RFP* (red) is driven by *antp-Gal4* in the niche. White dotted lines mark the border around PSC/niche (A’-B’, D’-F’, H’-J’, L’-N’). Scale Bar: 20µm (A-B’), 10µm (D-F’, H-J’, L-N’). Statistical analysis was performed using Student’s t-test with Welch’s correction. ’n’ represents one LG lobe. Values are displayed as Mean±SD. p-values indicating statistical significance have been mentioned in the respective graphs (C, G, K, O)

**Figure S6: Niche-specific mTOR signaling regulates non-cell autonomous lamellocyte differentiation in the LG.**

Lamellocyte differentiation marked by Myospheroid (Mys, green) upon *antp-Gal4* mediated InR knockdown (B), Raptor Knockdown (C), Ets21c overexpression (D) or upon InR knockdown in the Ets21c overexpression genetic background (E), Raptor knockdown in the Ets21c overexpression genetic background (F) as compared to the wild type control (A) with percentage of lamellocyte-positive LGs quantified (N=15 for wildtype, N=15 for InR knockdown, N= 15 for Raptor Knockdown, N=15 for Ets21c overexpression, N=15 for InR knockdown in the Ets21c overexpression background and N=15 for Raptor knockdown in Ets21c overexpression genetic background) and represented graphically (G). White dotted lines mark the border around the primary lobe (A-F). Scale Bar: 20µm (A, D-E), 10µm (B-C, F).’N’ represents one LG.

**Figure S7: Lamellocyte differentiation induced upon niche-specific Ets21c overexpression is regulated by Capicua**

Lamellocyte differentiation marked by Myospheroid (Mys, green) upon *antp-Gal4* mediated Cic knockdown (B), Cic overexpression (C) as compared to the wild type control (A) with the percentage of lamellocyte positive LGs quantified (N=15 for wildtype, N=15 for Cic knockdown and N=15 for Cic overexpression) and represented graphically (D). Lamellocyte differentiation marked by Mys antibody (green) upon Cic knockdown (E), Ets21c knockdown (F) or upon Ets21c knockdown in the Cic knockdown genetic background (G) with the percentage lamellocyte-positive LGs quantified (N=15 for Cic knockdown, N=15 for Ets21c knockdown, N= 15 for Ets21c knockdown in the Cic knockdown background) and represented graphically (H). White dotted lines represent the border around the primary lobe (A-C, E-G). Scale Bar: 20µm (A-B, E-G),10µm (C).’N’ represents one LG.

**Figure S8: Cic knockdown in the niche results in increased expression of IIS/mTOR targets**

pAKT expression (green) in the niche in order to assess activation of Insulin signaling in the niche driven by *antp-Gal4, UAS-mCD8RFP* upon Cic knockdown (B-B’) as compared to the wild type control (A-A’) with the mean fluorescence intensity of pAKT in the niche quantified (n= 37 for wildtype and n= 43 for Cic knockdown) and represented graphically (C). p4EBP expression (green) marks mTORC1 activation upon Cic knockdown (E-E’) as compared to the wild type control (D-D’) with the mean fluorescence intensity quantified (n=11 for wildtype and n=21 for Cic knockdown) and represented graphically (F). LGs stained with pAKT (Grayscale) in the niche driven by *antp-Gal4, UAS-mCD8RFP* upon Cic knockdown (G-G’), Ets21c knockdown (H-H’) or upon Ets21c knockdown in the Cic knockdown genetic background (I-I’) with the mean fluorescence intensity of pAKT expression in the niche quantified (n=20 for wildtype, n=19 for Cic knockdown and n=17 for Ets21c knockdown in the Cic knockdown genetic background) and represented graphically (J). p4EBP expression (Grayscale) in the niche driven by *antp-Gal4, UAS-mCD8RFP* upon Cic knockdown (K-K’), Ets21c knockdown (L-L’) and Ets21c knockdown in the Cic knockdown genetic background (M-M’) with mean fluorescence intensity quantified (n=28 for wildtype, n=15 for Ets21c knockdown and n=16 for Ets21c knockdown in the Cic knockdown genetic background) and represented graphically (N). Nuclei are labelled with DAPI (Blue). *UAS-mCD8RFP* (red) is driven by *antp-Gal4* in the niche. White dotted lines mark the border around the niche (A’-B’, D’-E’, G’-I’, K’-M’). Scale Bar: 20µm (A-B’), 10µm (D-E’, G-I’, K-M’). Statistical analysis was performed using Student’s t-test with Welch’s correction. ’n’ represents one LG lobe. Values are displayed as Mean±SD. p-values indicating statistical significance have been mentioned in the respective graphs (C, F, J, N)

**Figure S9: EGFR activation in the niche results in the downstream activation of IIS/mTOR targets**

Schematic illustration posing a question to delineate whether EGFR acting upstream could activate downstream targets of IIS/TOR signaling pathway (A) Created in BioRender. Khadilkar, R. (2026) https://BioRender.com/ivicsc. pAKT expression in the niche (Grayscale) to detect activation of insulin signaling in the niche driven by *antp-Gal4, UAS-mCD8RFP* upon EGFR activation by expression of λtop (C-C’) as compared to the wild type control (B-B’) with the mean fluorescence intensity of pAKT expression in the niche quantified (n=20 for wildtype and n=22 for EGFR activation) and represented graphically (D). p4EBP expression in the niche (Grayscale) marks mTORC1 activation upon EGFR activation (F-F’) compared to the wild type control (E-E’) with p4EBP expression quantified (n= 20 for wildtype and n=24 for EGFR activation) and represented graphically (G). Lamellocyte differentiation marked by Myospheroid (Mys, green) upon *antp-Gal4*-mediated Ets21c knockdown (H), EGFR activation (I), Ets21c knockdown in the EGFR activation genetic background (J) with the percentage of lamellocyte-positive LGs quantified (N=15 for Ets21c knockdown, N=15 for EGFR activation and N=15 for Ets21c knockdown in EGFR activation genetic background) and represented graphically (K). Nuclei are labelled with DAPI (Blue). *UAS-mCD8RFP* (red) is driven by *antp-Gal4* in the niche. White dotted lines mark the border around the niche (B’-C’, E’-F’) and primary LG lobe (H-J). Scale Bar: 20µm (H), 10µm (B-C’, E-F’ ,I-J). Statistical analysis was performed using Student’s t-test with Welch’s correction. ’n’ represents one LG lobe and ‘N’ represents one LG. Values are displayed as Mean±SD. p-values indicating statistical significance have been mentioned in the respective graph (D,G).

**Figure S10: Bacterial infection induces increased expression of pERK and p4EBP in the niche**

pERK expression in the niche (Grayscale) in larvae with the niche labelled with *antp-Gal4, UAS-mCD8RFP* upon *P.rettgeri* infection (B-B’) as compared to the respective sucrose control (A-A’) with the mean fluorescence intensity of pERK expression in the niche quantified (n= 20 for sucrose control and n= 28 for *P.rettgeri* infected group) and represented graphically (C). pAKT expression in the niche (Grayscale) in larvae with the niche labelled with *antp-Gal4, UAS-mCD8RFP* upon *P.rettgeri* infection (E-E’) as compared to the respective sucrose control (D-D’) with the mean fluorescence intensity of pAKT expression in the niche quantified (n= 18 for sucrose control and n=22 *P.rettgeri* infected group) and represented graphically (F). p4EBP expression in the niche (Grayscale) in larvae with the niche labelled with *antp-Gal4, UAS-mCD8RFP* upon *P. rettgeri* infection (H-H’) as compared to the respective sucrose control (G-G’) with the mean fluorescence intensity of p4EBP expression in the niche quantified (n=20 for sucrose control and n=22 for *P.rettgeri* infected group) and represented graphically (I). Nuclei are labelled with DAPI (Blue). *UAS-mCD8RFP* (red) is driven by *antp-Gal4* in the niche. White dotted lines mark the border around the niche (A’-B’, D’-E’, G’-H’). Scale Bar: 10µm (A-B’, D-E’, G-H’). Statistical analysis was performed using Student’s t-test with Welch’s correction. ’n’ represents one LG lobe. Values are displayed as Mean±SD. p-values indicating statistical significance have been mentioned in the respective graphs (C, F, I)

**Figure S11: Infection induced niche expansion is dependent on EGFR-Cic-Ets21c-IIS/mTOR axis**

*P.rettgeri* infection of larvae with *antp-Gal4, UAS-mCD8RFP* driven EGFR knockdown (B-B’) as compared to the respective sucrose control (A-A’) with Antp-RFP positive nuclei quantified (C; n=30 for Sucrose control and n=39 for *P.rettgeri* infected group) and Antp-

RFP positive niche area quantified (D; n=33 for Sucrose control and n=34 for *P.rettgeri* infected group) and represented graphically. *P.rettgeri* infection of larvae with *antp-Gal4, UAS-mCD8RFP* driven Cic overexpression (F-F’) as compared to the respective sucrose control (E-E’) with Antp-RFP positive nuclei quantified (G; n=29 for sucrose control and n=47 for *P.rettgeri* infected group) and Antp-RFP positive niche area quantified (H; n=30 for sucrose control and n=39 for *P.rettgeri* infected group) and represented graphically. *P.rettgeri* infection of larvae with *antp-Gal4, UAS-mCD8RFP* driven InR knockdown (J-J’) as compared to the respective sucrose control (I-I’) with Antp-RFP positive nuclei quantified (K; n=31 for sucrose control and n=43 for *P. rettgeri* infected group)and Antp-RFP positive niche area quantified (L; n=37 for sucrose control and n=32 *P. rettgeri* infected group)and represented graphically. *P.rettgeri* infection of larvae with *antp-Gal4, UAS-mCD8RFP* mediated Raptor knockdown (N-N’) as compared to the respective sucrose control (M-M’) with Antp-RFP positive nuclei (O; n=28 for sucrose control and n=36 for *P. rettgeri* infected group)and Antp-RFP positive niche area (P; n=30 for sucrose control and n=34 for *P. rettgeri* infected group) and represented graphically. Nuclei are labelled with DAPI (Blue). *UAS-mCD8RFP* (red) is driven by *antp-Gal4* in the niche. White dotted lines mark the border around the niche (A’-B’, E’-F’, I’-J’, M’-N’). Scale Bar: 10µm (A-B’, E-F’, I-J’, M-N’). Statistical analysis was performed using Student’s t-test with Welch’s correction. ’n’ represents one LG lobe. Values are displayed as Mean±SD. p-values indicating statistical significance have been mentioned in the respective graphs (C, D, G, H, K, L, O, P)

**Figure S12: Expression of ERG, mammalian counterpart of Ets21c phenocopies its function in the hematopoietic niche**

Niche cells marked by Antp (magenta) upon *collier-Gal4, UASmCD8GFP* mediated ERG overexpression (B-B’) as compared to the wild type control (A-A’) with the number of niche cells quantified (n=35 for wildtype and n=50 for ERG overexpression) and represented graphically (C). Lamellocyte differentiation marked by Myospheroid (Mys, magenta) to assess lamellocyte differentiation upon ERG overexpression (E) as compared to the wild type control (D) with the percentage of lamellocyte positive LGs quantified (N=15 for wildtype and N=15 for ERG overexpression) and represented graphically (F). Nuclei are marked with DAPI (Blue). *UAS-mCD8GFP* (green) is driven by *collier-Gal4* in the niche. White dotted lines mark the border around the primary LG lobe (A’-B’, D-E), white arrows pointing towards Mys positive lamellocytes (E). Scale Bar: 20µm (A-B’, D-E). Statistical analysis was performed using Student’s t-test with Welch’s correction.’n’ represents one LG lobe and ‘N’ represents one LG. Values are displayed as Mean±SD. p-values indicating statistical significance have been mentioned in the respective graphs (C, F).

**Supplemental references:**


(1) Prakash, A.; Fenner, F.; Shit, B.; Salminen, T. S.; Monteith, K. M.; Khan, I.; Vale, P. F. IMD-Mediated Innate Immune Priming Increases Drosophila Survival and Reduces Pathogen Transmission. *PLoS Pathog* **2024**, *20* (6), e1012308. https://doi.org/10.1371/journal.ppat.1012308

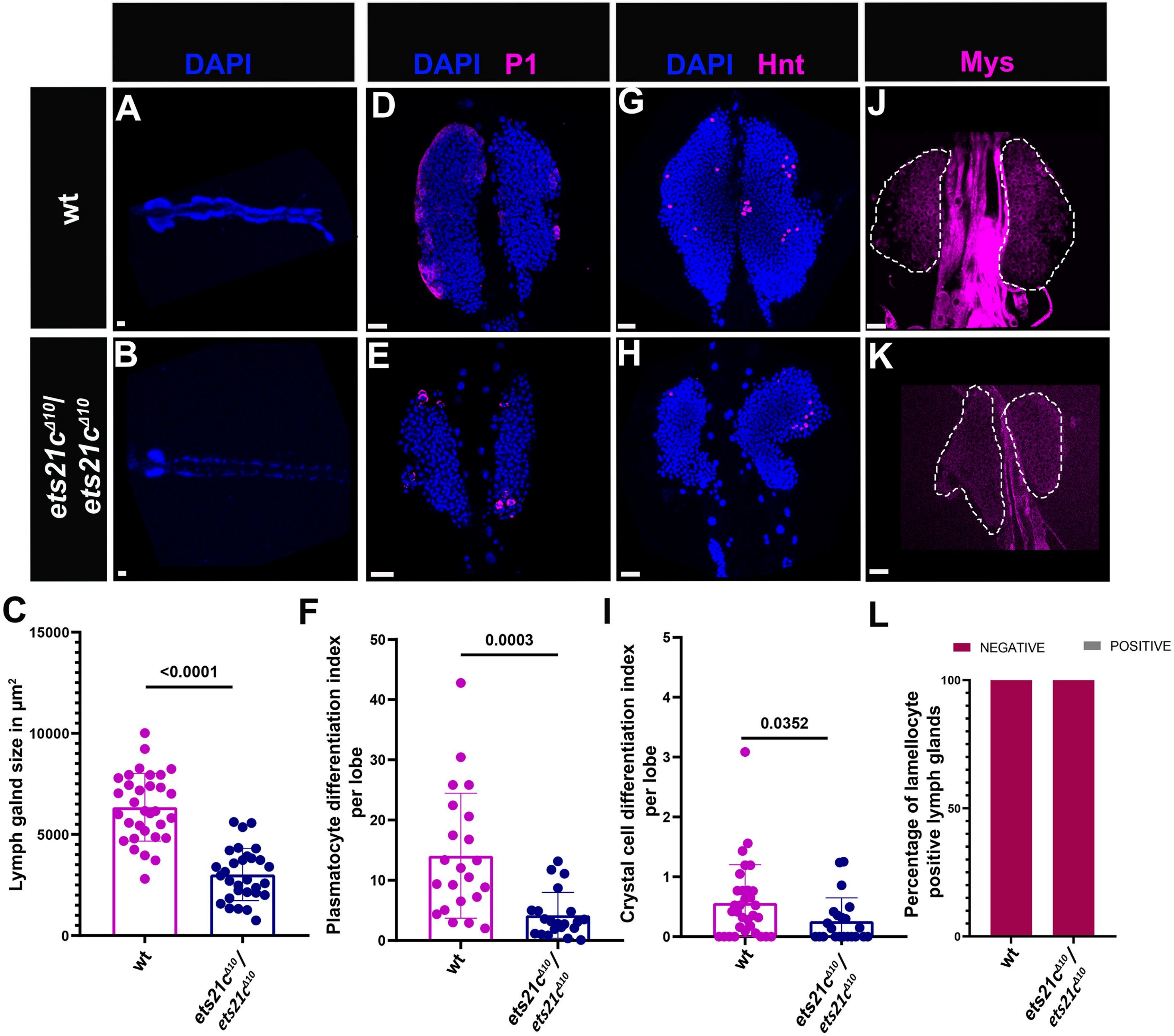

DAPI
DAPI P1
DAPI Hnt
Mys
wt
$ets21c^{Δ10}$/ $ets21c^{Δ10}$
A
B
D
E
G
H
J
K
C
Lymph galnd size in $μm^2$
15000
10000
5000
0
<0.0001
wt
$ets21c^{Δ10}$/ $ets21c^{Δ10}$
F
Plasmatocyte differentiation index per lobe
50
40
30
20
10
0
0.0003
wt
$ets21c^{Δ10}$/ $ets21c^{Δ10}$
I
Crystal cell differentiation index per lobe
5
4
3
2
1
0
0.0352
wt
$ets21c^{Δ10}$/ $ets21c^{Δ10}$
L
NEGATIVE
POSITIVE
Percentage of lamellocyte positive lymph glands
100
50
0
wt
$ets21c^{Δ10}$/ $ets21c^{Δ10}$

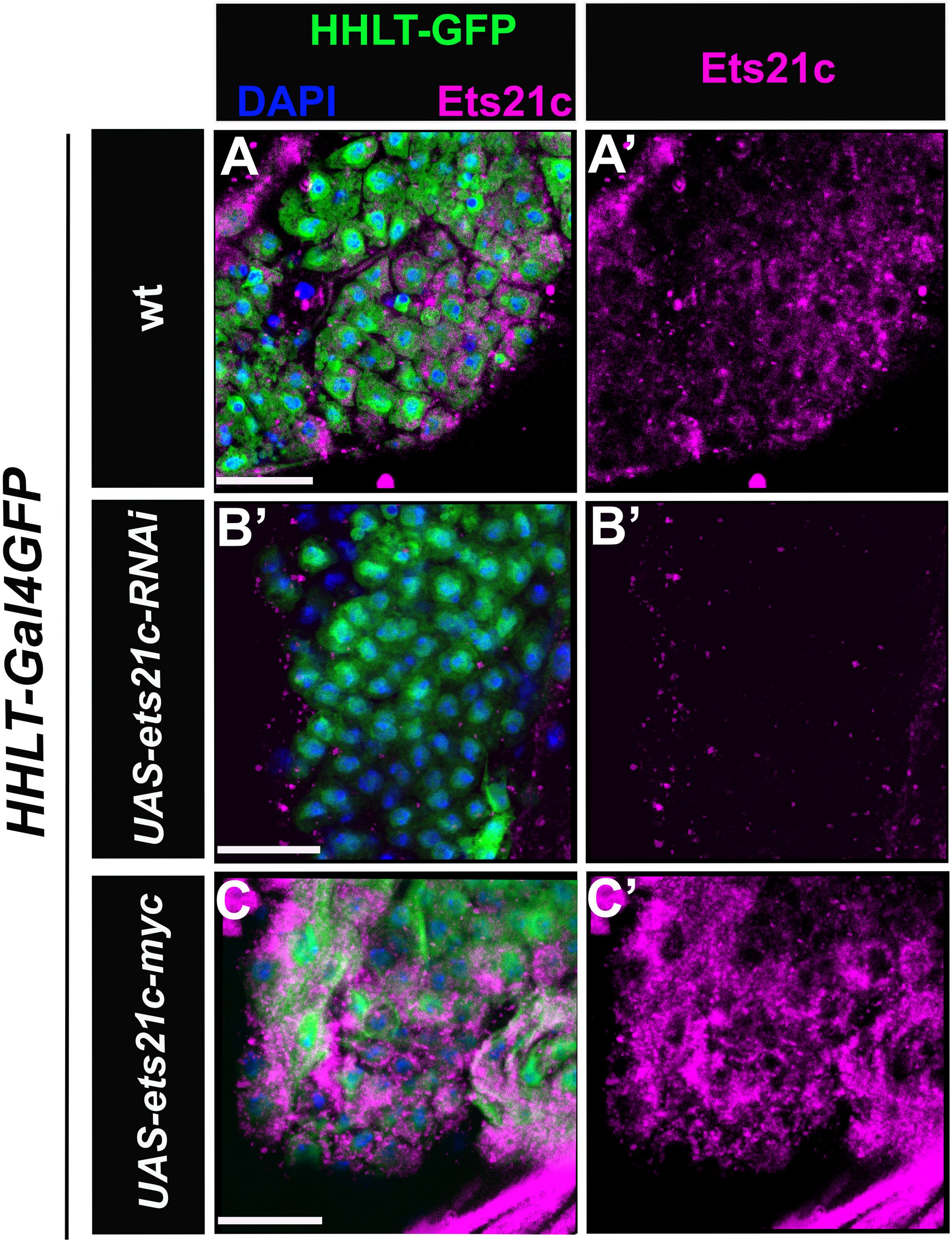

HHLT-GFP
DAPI
Ets21c
Ets21c
HHLT-Gal4GFP
wt
A
A’
UAS-ets21c-RNAi
B’
B’
UAS-ets21c-myc
C
C’

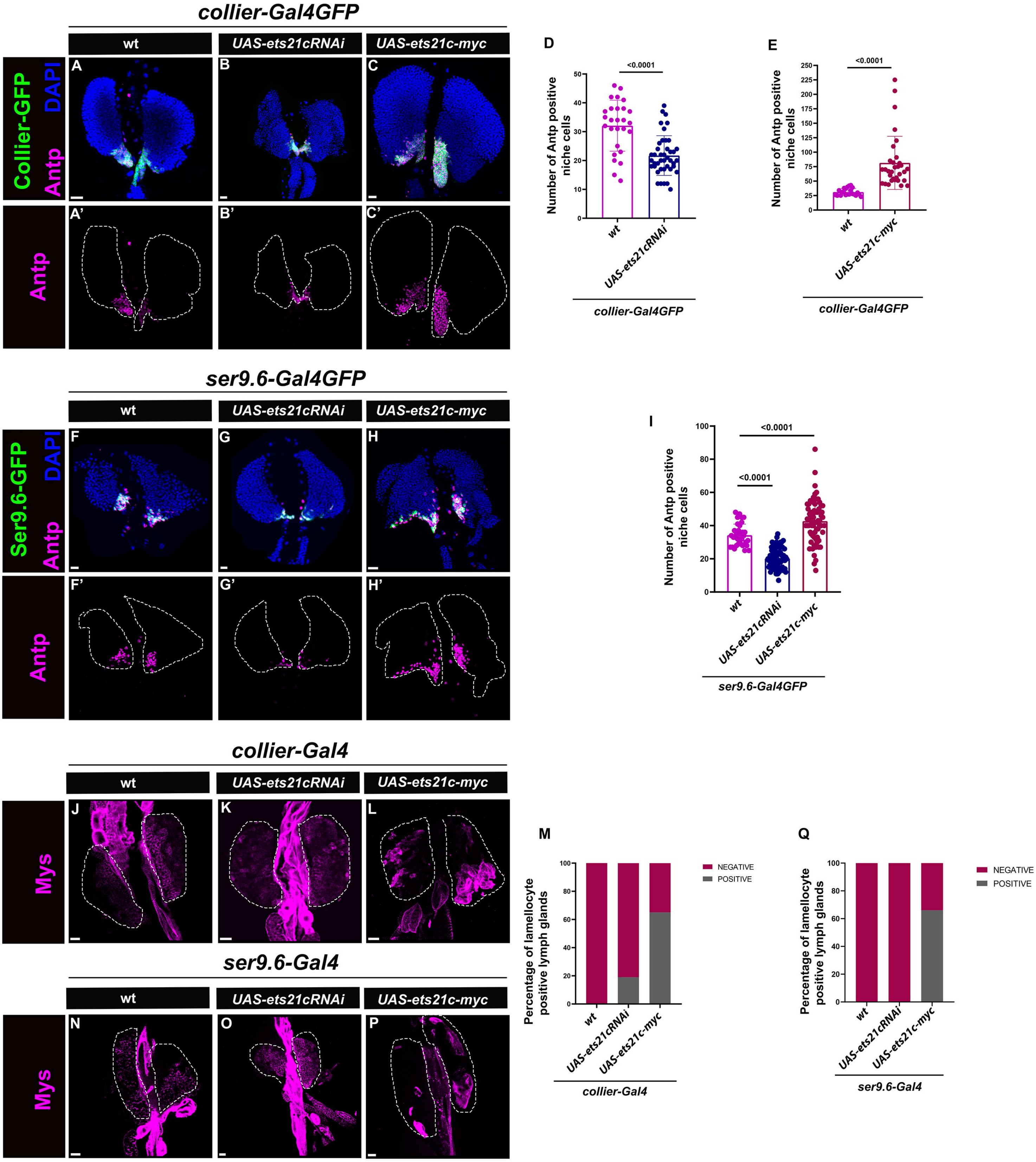

collier-Gal4GFP
wt
UAS-ets21cRNAi
UAS-ets21c-myc
Collier-GFP
Antp DAPI
A
B
C
Antp
A’
B’
C’
D
Number of Antp positive niche cells
0
10
20
30
40
50
<0.0001
wt
UAS-ets21cRNAi
collier-Gal4GFP
E
Number of Antp positive niche cells
0
25
50
75
100
125
150
175
200
225
250
<0.0001
wt
UAS-ets21c-myc
collier-Gal4GFP
ser9.6-Gal4GFP
wt
UAS-ets21cRNAi
UAS-ets21c-myc
Ser9.6-GFP
Antp DAPI
F
G
H
Antp
F’
G’
H’
I
Number of Antp positive niche cells
0
20
40
60
80
100
<0.0001
<0.0001
wt
UAS-ets21cRNAi
UAS-ets21c-myc
ser9.6-Gal4GFP
collier-Gal4
wt
UAS-ets21cRNAi
UAS-ets21c-myc
Mys
J
K
L
ser9.6-Gal4
wt
UAS-ets21cRNAi
UAS-ets21c-myc
Mys
N
O
P
M
Percentage of lamellocyte positive lymph glands
0
20
40
60
80
100
NEGATIVE
POSITIVE
wt
UAS-ets21cRNAi
UAS-ets21c-myc
collier-Gal4
Q
Percentage of lamellocyte positive lymph glands
0
20
40
60
80
100
NEGATIVE
POSITIVE
wt
UAS-ets21cRNAi
UAS-ets21c-myc
ser9.6-Gal4

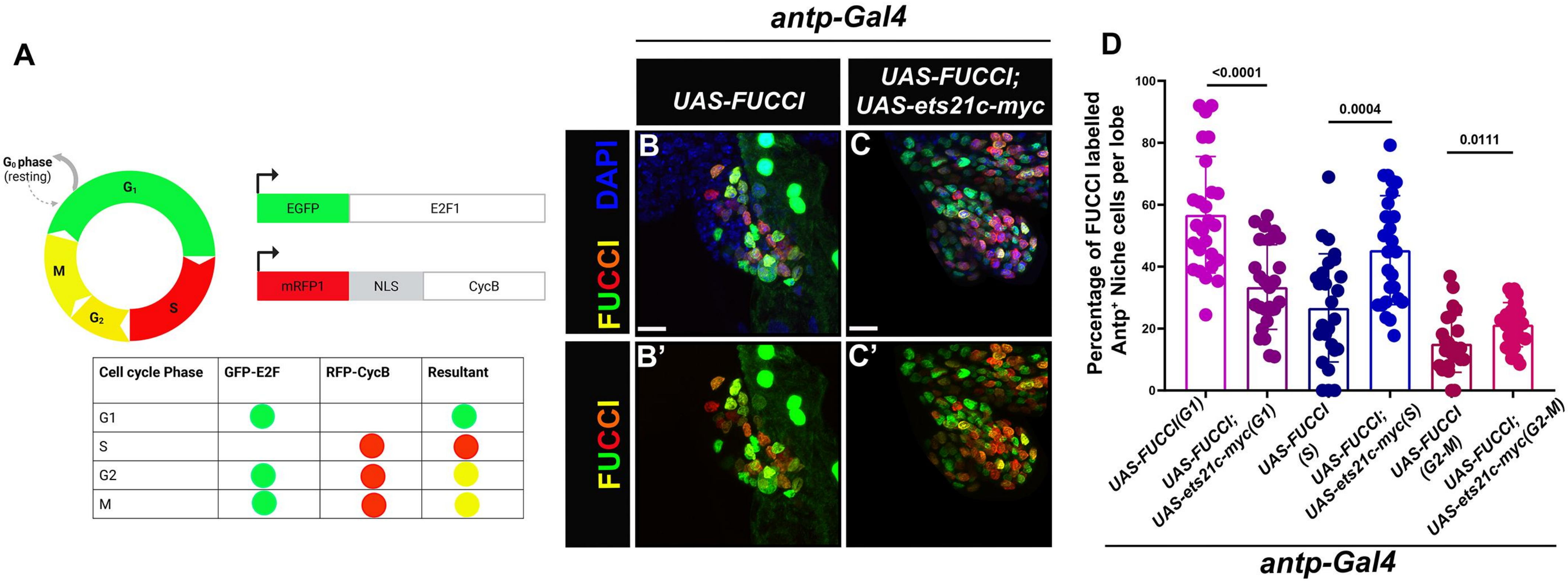


| Cell cycle Phase | GFP-E2F | RFP-CycB | Resultant |
| --- | --- | --- | --- |
| G1 | 🟢 | | 🟢 |
| S | | 🔴 | 🔴 |
| G2 | 🟢 | 🔴 | 🟡 |
| M | 🟢 | 🔴 | 🟡 |

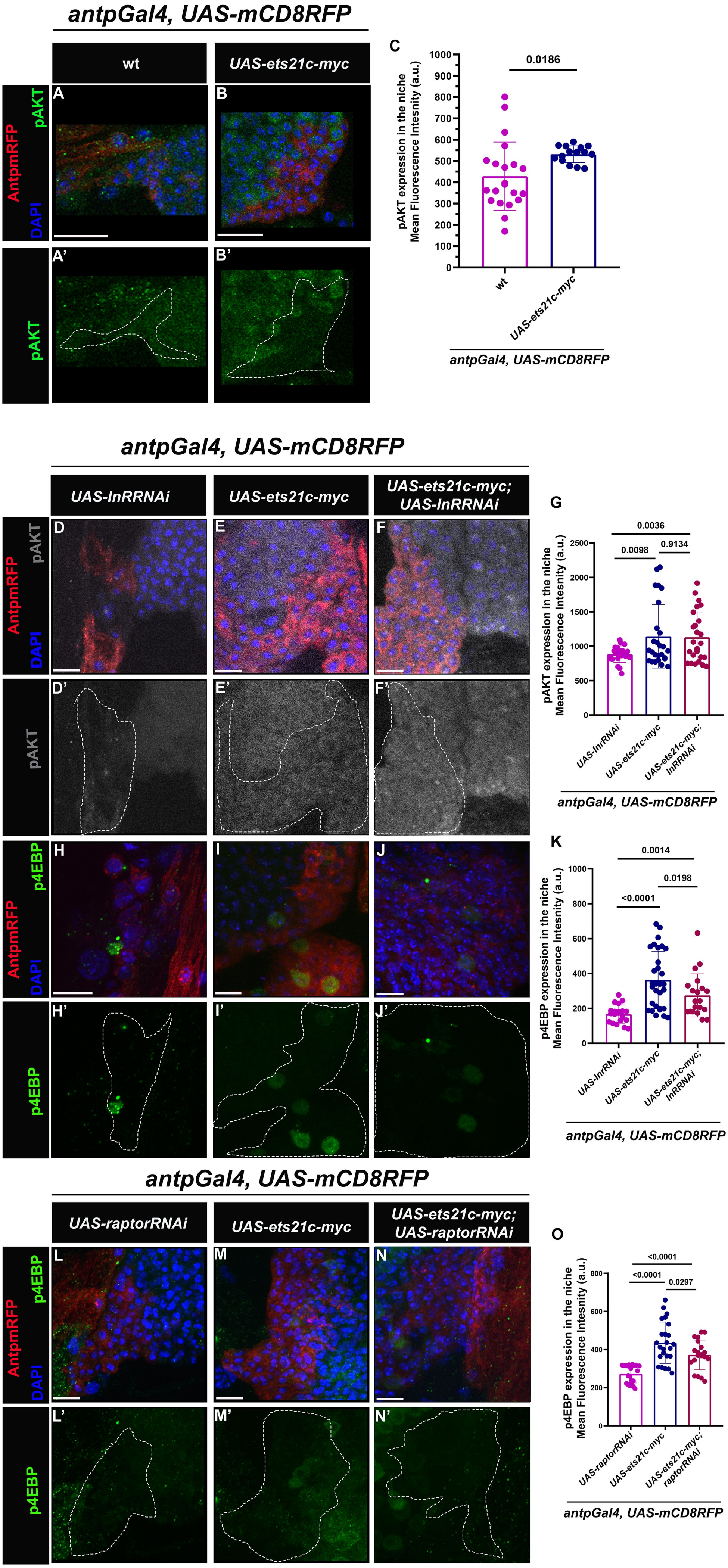

antpGal4, UAS-mCD8RFP
wt
UAS-ets21c-myc
AntpmRFP
DAPI
pAKT
pAKT
A
B
A’
B’
C
pAKT expression in the niche
Mean Fluorescence Intesnity (a.u.)
0
100
200
300
400
500
600
700
800
900
1000
0.0186
wt
UAS-ets21c-myc
antpGal4, UAS-mCD8RFP
antpGal4, UAS-mCD8RFP
UAS-InRRNAi
UAS-ets21c-myc
UAS-ets21c-myc; UAS-InRRNAi
AntpmRFP
DAPI
pAKT
pAKT
D
E
F
D’
E’
F’
G
pAKT expression in the niche
Mean Fluorescence Intesnity (a.u.)
0
500
1000
1500
2000
2500
0.0036
0.0098
0.9134
UAS-InrRNAi
UAS-ets21c-myc
UAS-ets21c-myc; InRRNAi
antpGal4, UAS-mCD8RFP
AntpmRFP
DAPI
p4EBP
p4EBP
H
I
J
H’
I’
J’
K
p4EBP expression in the niche
Mean Fluorescence Intesnity (a.u.)
0
200
400
600
800
1000
0.0014
<0.0001
0.0198
UAS-InrRNAi
UAS-ets21c-myc
UAS-ets21c-myc; InRRNAi
antpGal4, UAS-mCD8RFP
antpGal4, UAS-mCD8RFP
UAS-raptorRNAi
UAS-ets21c-myc
UAS-ets21c-myc; UAS-raptorRNAi
AntpmRFP
DAPI
p4EBP
p4EBP
L
M
N
L’
M’
N’
O
p4EBP expression in the niche
Mean Fluorescence Intesnity (a.u.)
0
200
400
600
800
<0.0001
<0.0001
0.0297
UAS-raptorRNAi
UAS-ets21c-myc
UAS-ets21c-myc; raptorRNAi
antpGal4, UAS-mCD8RFP

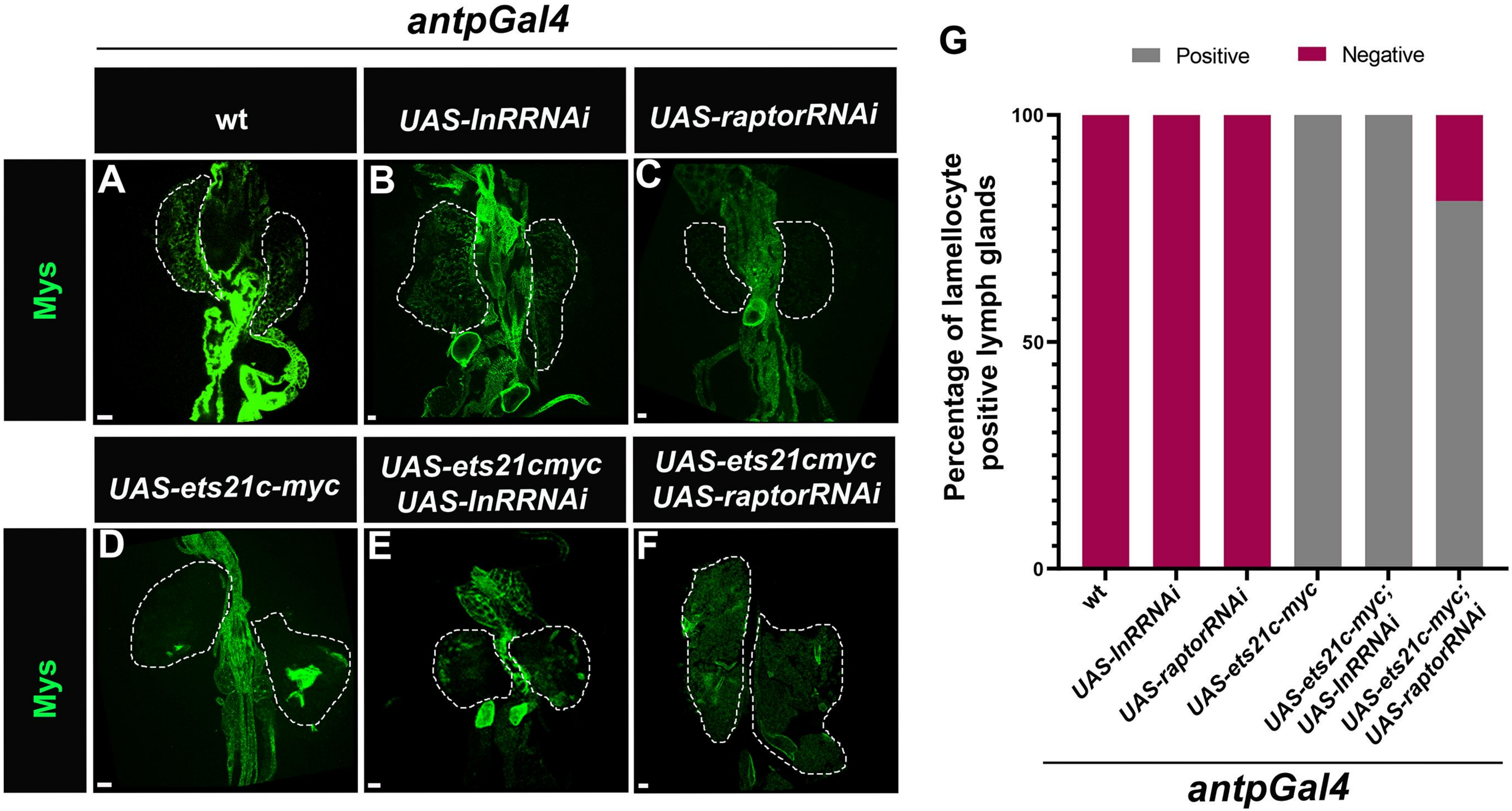

antpGal4
wt
UAS-InRRNAi
UAS-raptorRNAi
Mys
A
B
C
UAS-ets21c-myc
UAS-ets21cmyc UAS-InRRNAi
UAS-ets21cmyc UAS-raptorRNAi
Mys
D
E
F
G
Positive
Negative
Percentage of lamellocyte positive lymph glands
100
50
0
wt
UAS-InRRNAi
UAS-raptorRNAi
UAS-ets21c-myc
UAS-ets21c-myc; UAS-InRRNAi
UAS-ets21c-myc; UAS-raptorRNAi
antpGal4

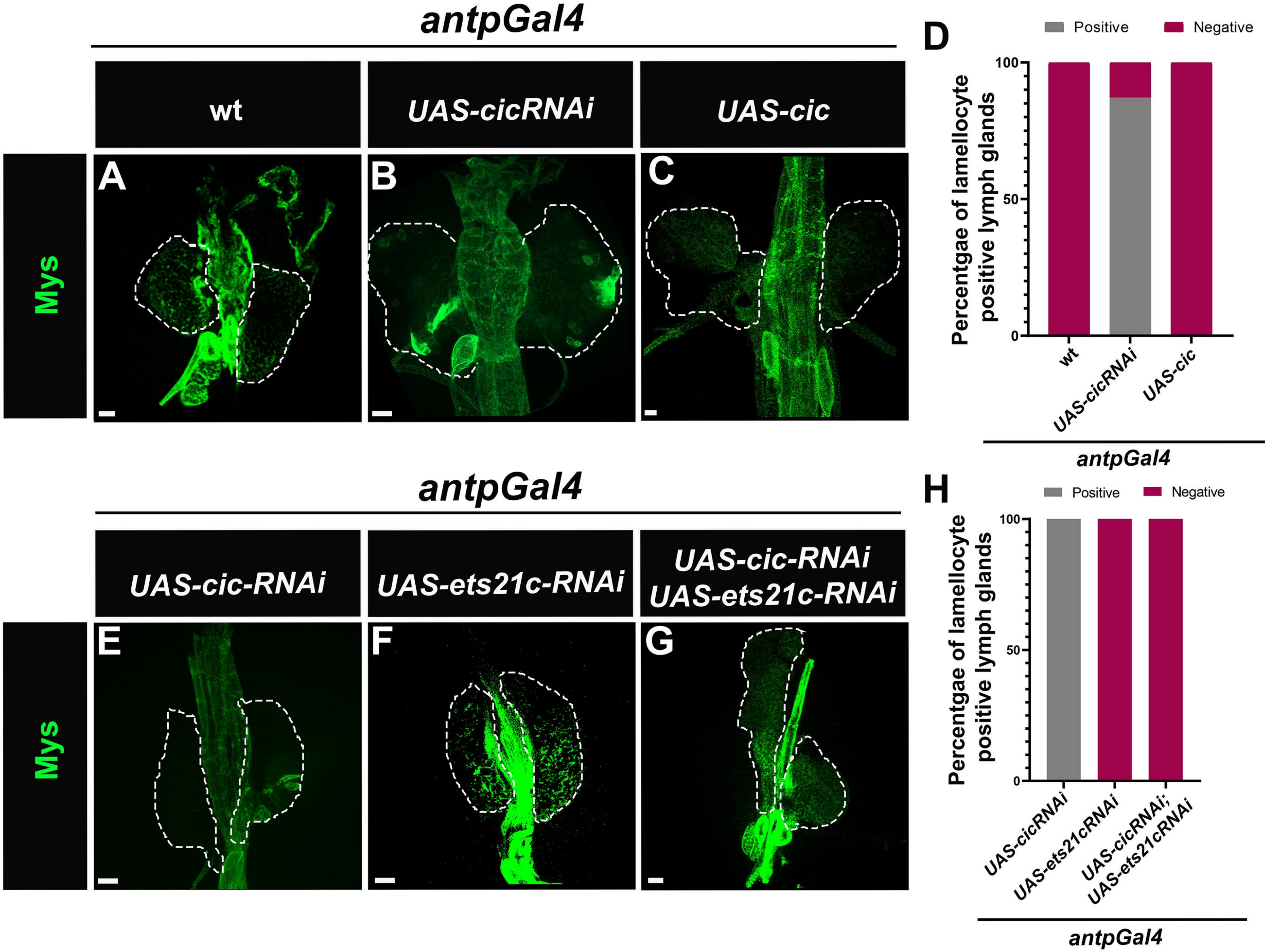

antpGal4
wt
UAS-cicRNAi
UAS-cic
Mys
A
B
C
D
Positive
Negative
Percentgae of lamellocyte positive lymph glands
100
50
0
wt
UAS-cicRNAi
UAS-cic
antpGal4
antpGal4
UAS-cic-RNAi
UAS-ets21c-RNAi
UAS-cic-RNAi UAS-ets21c-RNAi
Mys
E
F
G
H
Positive
Negative
Percentgae of lamellocyte positive lymph glands
100
50
0
UAS-cicRNAi
UAS-ets21cRNAi
UAS-cicRNAi; UAS-ets21cRNAi
antpGal4

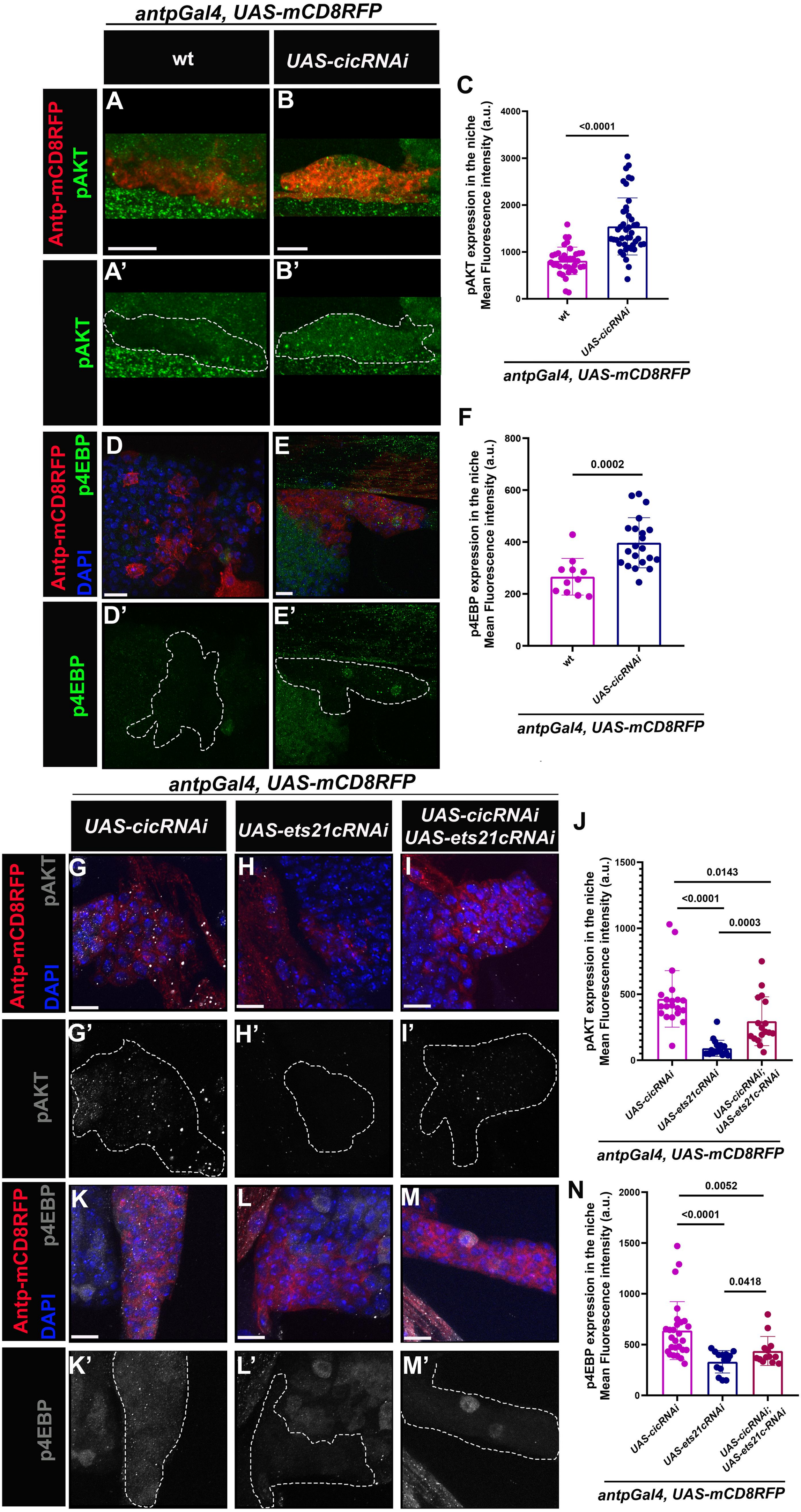

antpGal4, UAS-mCD8RFP
wt
UAS-cicRNAi
Antp-mCD8RFP
pAKT
A
B
pAKT
A’
B’
C
pAKT expression in the niche
Mean Fluorescence intensity (a.u.)
4000
3000
2000
1000
0
<0.0001
wt
UAS-cicRNAi
antpGal4, UAS-mCD8RFP
Antp-mCD8RFP
p4EBP
DAPI
D
E
p4EBP
D’
E’
F
p4EBP expression in the niche
Mean Fluorescence intensity (a.u.)
800
600
400
200
0
0.0002
wt
UAS-cicRNAi
antpGal4, UAS-mCD8RFP
antpGal4, UAS-mCD8RFP
UAS-cicRNAi
UAS-ets21cRNAi
UAS-cicRNAi
UAS-ets21cRNAi
Antp-mCD8RFP
pAKT
DAPI
G
H
I
pAKT
G’
H’
I’
J
pAKT expression in the niche
Mean Fluorescence intensity (a.u.)
1500
1000
500
0
0.0143
<0.0001
0.0003
UAS-cicRNAi
UAS-ets21cRNAi
UAS-cicRNAi;
UAS-ets21c-RNAi
antpGal4, UAS-mCD8RFP
Antp-mCD8RFP
p4EBP
DAPI
K
L
M
p4EBP
K’
L’
M’
N
p4EBP expression in the niche
Mean Fluorescence intensity (a.u.)
2000
1500
1000
500
0
0.0052
<0.0001
0.0418
UAS-cicRNAi
UAS-ets21cRNAi
UAS-cicRNAi;
UAS-ets21c-RNAi
antpGal4, UAS-mCD8RFP

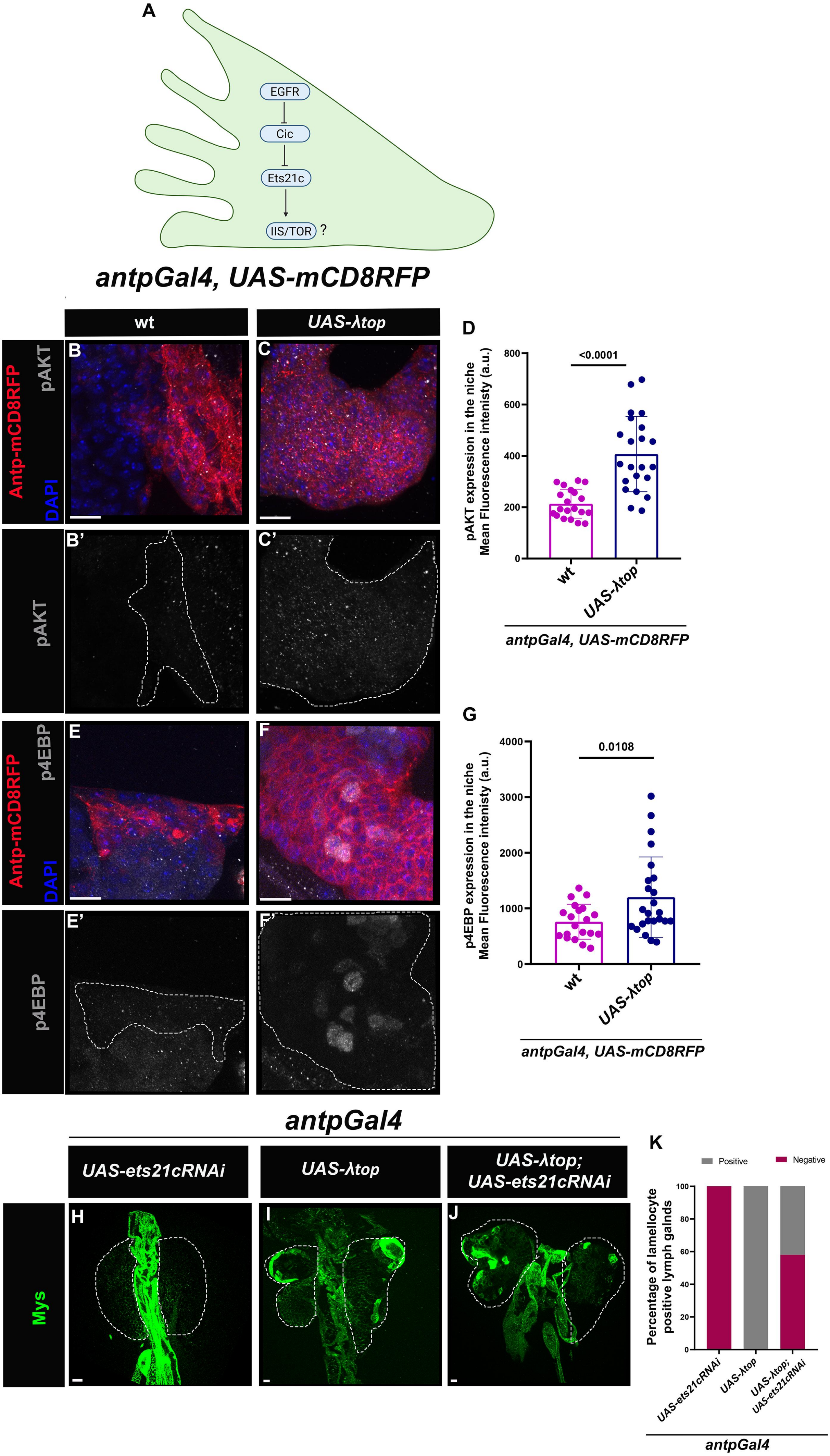

A
EGFR
Cic
Ets21c
IIS/TOR ?
antpGal4, UAS-mCD8RFP
wt
UAS-λtop
Antp-mCD8RFP
pAKT
DAPI
B
C
pAKT
B’
C’
D
pAKT expression in the niche
Mean Fluorescence intenisty (a.u.)
800
600
400
200
0
<0.0001
wt
UAS-λtop
antpGal4, UAS-mCD8RFP
Antp-mCD8RFP
p4EBP
DAPI
E
F
p4EBP
E’
F’
G
p4EBP expression in the niche
Mean Fluorescence intenisty (a.u.)
4000
3000
2000
1000
0
0.0108
wt
UAS-λtop
antpGal4, UAS-mCD8RFP
antpGal4
UAS-ets21cRNAi
UAS-λtop
UAS-λtop;
UAS-ets21cRNAi
Mys
H
I
J
K
Positive
Negative
Percentage of lamellocyte
positive lymph galnds
100
80
60
40
20
0
UAS-ets21cRNAi
UAS-λtop
UAS-λtop;
UAS-ets21cRNAi
antpGal4

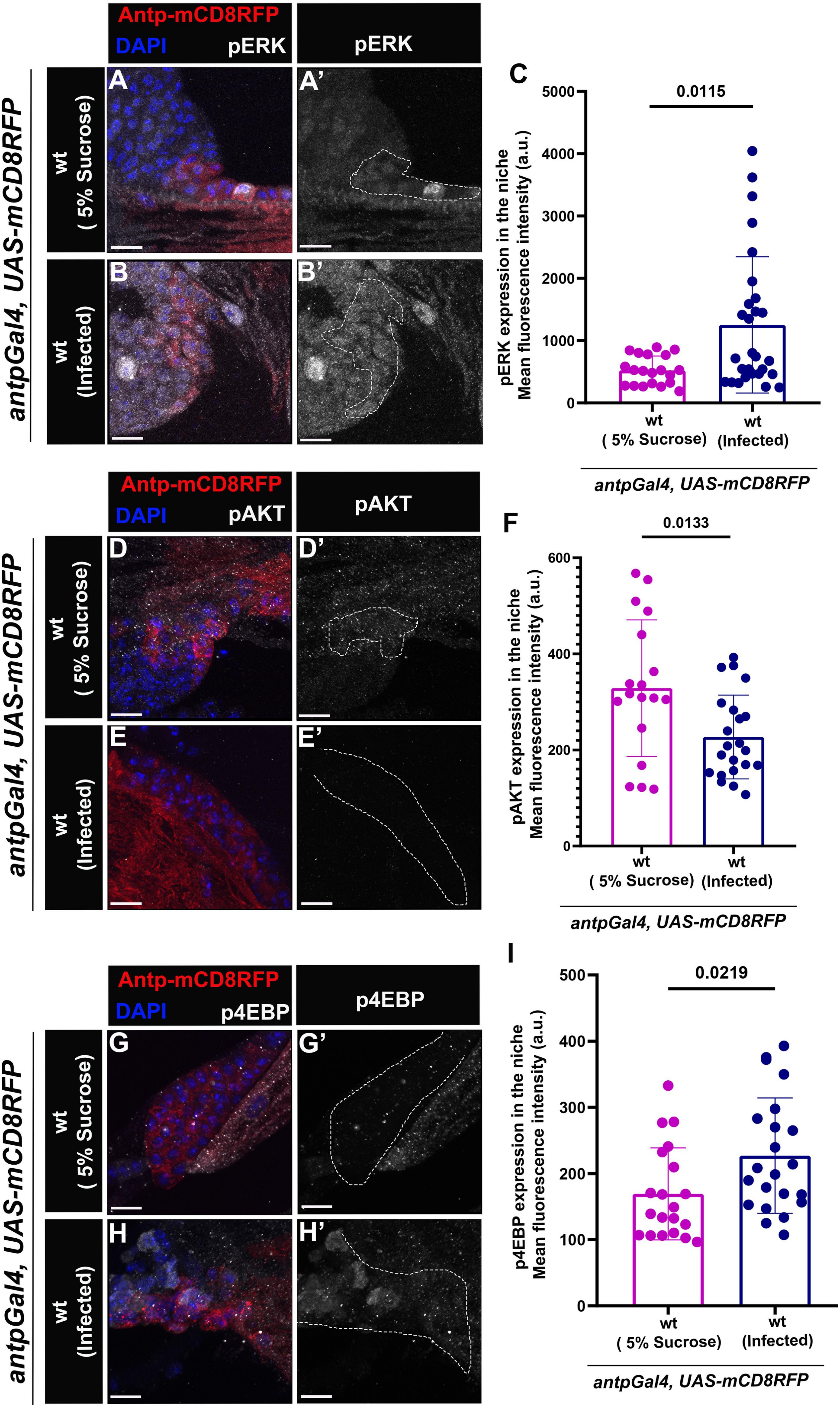

Antp-mCD8RFP
DAPI
pERK
pERK
antpGal4, UAS-mCD8RFP
wt
( 5% Sucrose)
A
A’
wt
(Infected)
B
B’
C
0.0115
pERK expression in the niche
Mean fluorescence intensity (a.u.)
5000
4000
3000
2000
1000
0
wt
( 5% Sucrose)
wt
(Infected)
antpGal4, UAS-mCD8RFP
Antp-mCD8RFP
DAPI
pAKT
pAKT
antpGal4, UAS-mCD8RFP
wt
( 5% Sucrose)
D
D’
wt
(Infected)
E
E’
F
0.0133
pAKT expression in the niche
Mean fluorescence intensity (a.u.)
600
400
200
0
wt
( 5% Sucrose)
wt
(Infected)
antpGal4, UAS-mCD8RFP
Antp-mCD8RFP
DAPI
p4EBP
p4EBP
antpGal4, UAS-mCD8RFP
wt
( 5% Sucrose)
G
G’
wt
(Infected)
H
H’
I
0.0219
p4EBP expression in the niche
Mean fluorescence intensity (a.u.)
500
400
300
200
100
0
wt
( 5% Sucrose)
wt
(Infected)
antpGal4, UAS-mCD8RFP

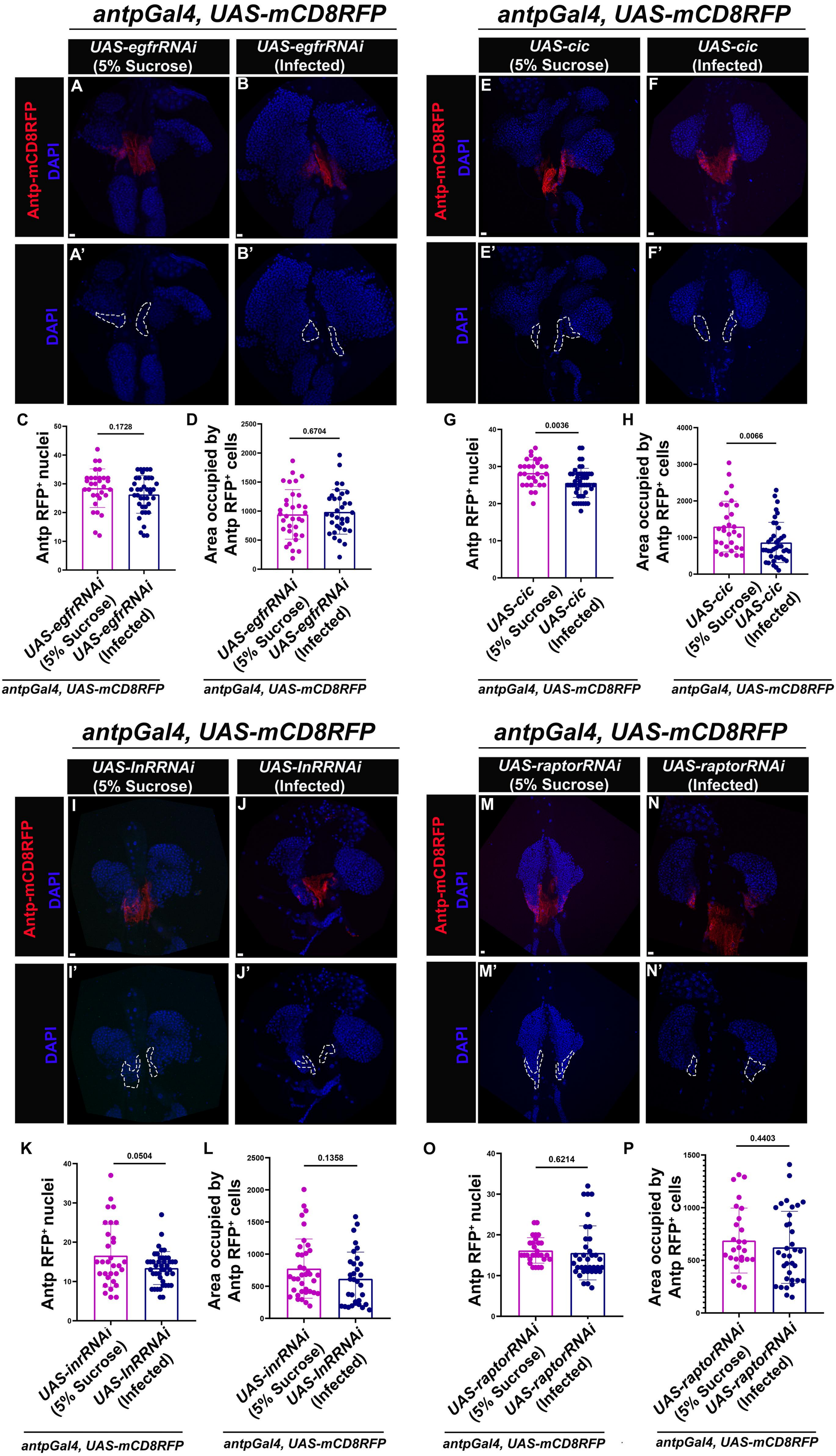

antpGal4, UAS-mCD8RFP
UAS-egfrRNAi (5% Sucrose)
UAS-egfrRNAi (Infected)
Antp-mCD8RFP DAPI
DAPI
A
B
A’
B’
C
Antp RFP$^+$ nuclei
0 10 20 30 40 50
0.1728
UAS-egfrRNAi (5% Sucrose)
UAS-egfrRNAi (Infected)
antpGal4, UAS-mCD8RFP
D
Area occupied by Antp RFP$^+$ cells
0 500 1000 1500 2000 2500
0.6704
UAS-egfrRNAi (5% Sucrose)
UAS-egfrRNAi (Infected)
antpGal4, UAS-mCD8RFP
antpGal4, UAS-mCD8RFP
UAS-cic (5% Sucrose)
UAS-cic (Infected)
Antp-mCD8RFP DAPI
DAPI
E
F
E’
F’
G
Antp RFP$^+$ nuclei
0 10 20 30 40
0.0036
UAS-cic (5% Sucrose)
UAS-cic (Infected)
antpGal4, UAS-mCD8RFP
H
Area occupied by Antp RFP$^+$ cells
0 1000 2000 3000 4000
0.0066
UAS-cic (5% Sucrose)
UAS-cic (Infected)
antpGal4, UAS-mCD8RFP
antpGal4, UAS-mCD8RFP
UAS-InRRNAi (5% Sucrose)
UAS-InRRNAi (Infected)
Antp-mCD8RFP DAPI
DAPI
I
J
I’
J’
K
Antp RFP$^+$ nuclei
0 10 20 30 40
0.0504
UAS-inrRNAi (5% Sucrose)
UAS-InRRNAi (Infected)
antpGal4, UAS-mCD8RFP
L
Area occupied by Antp RFP$^+$ cells
0 500 1000 1500 2000 2500
0.1358
UAS-inrRNAi (5% Sucrose)
UAS-InRRNAi (Infected)
antpGal4, UAS-mCD8RFP
antpGal4, UAS-mCD8RFP
UAS-raptorRNAi (5% Sucrose)
UAS-raptorRNAi (Infected)
Antp-mCD8RFP DAPI
DAPI
M
N
M’
N’
O
Antp RFP$^+$ nuclei
0 10 20 30 40
0.6214
UAS-raptorRNAi (5% Sucrose)
UAS-raptorRNAi (Infected)
antpGal4, UAS-mCD8RFP
P
Area occupied by Antp RFP$^+$ cells
0 500 1000 1500
0.4403
UAS-raptorRNAi (5% Sucrose)
UAS-raptorRNAi (Infected)
antpGal4, UAS-mCD8RFP

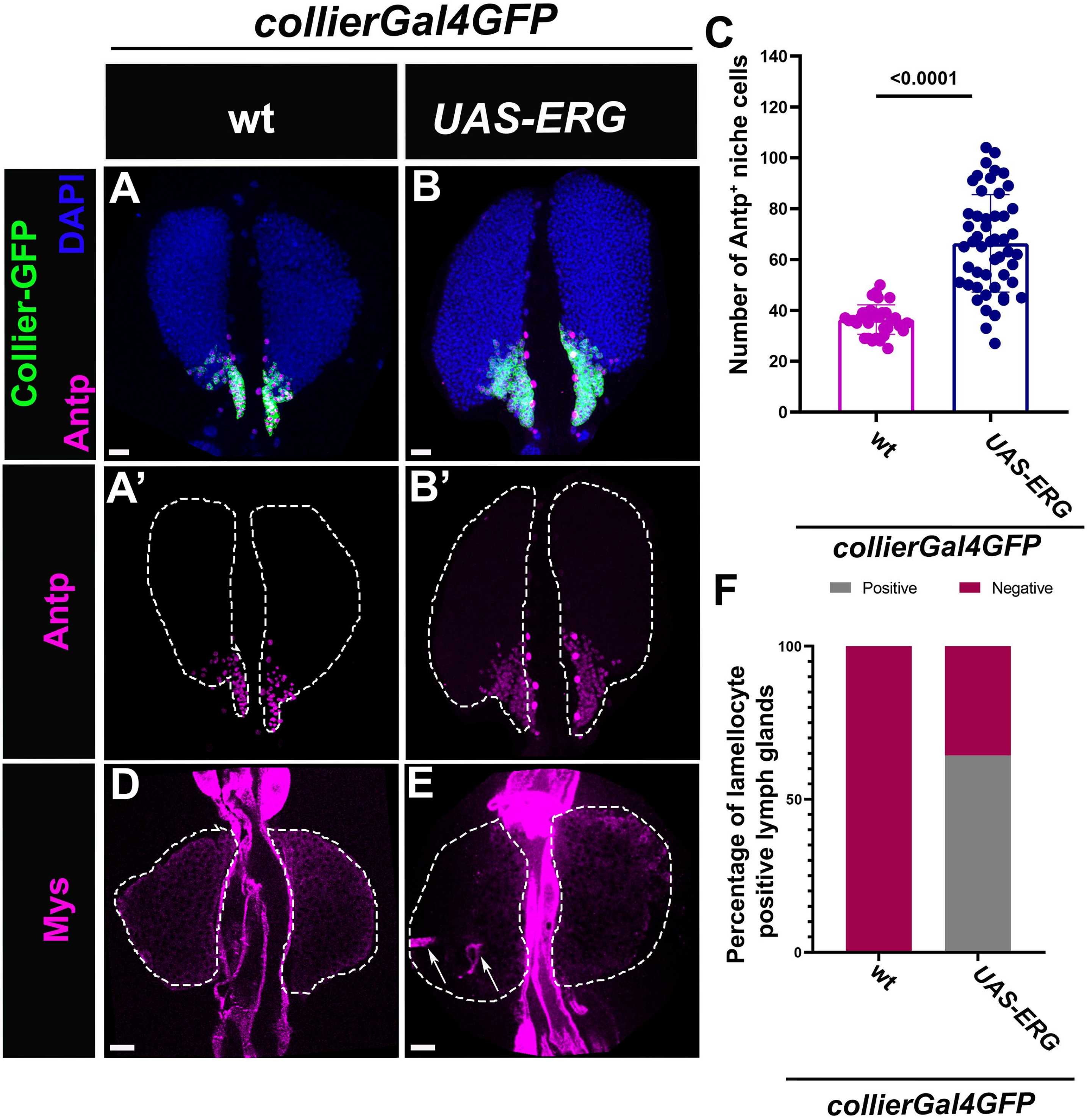

collierGal4GFP
wt
UAS-ERG
Collier-GFP
DAPI
Antp
A
B
Antp
A’
B’
Mys
D
E
C
Number of Antp$^+$ niche cells
140
120
100
80
60
40
20
0
<0.0001
wt
UAS-ERG
collierGal4GFP
F
Positive
Negative
Percentage of lamellocyte positive lymph glands
100
50
0
wt
UAS-ERG
collierGal4GFP
